# Normative Modeling of Neuroimaging Summary Scores in Individuals at Clinical High Risk for Psychosis

**DOI:** 10.64898/2026.12.22.774225

**Authors:** Rashmi Sahasrabudhe, Rebecca E Cooper, Amanda Rodrigue, Paul Allen, G. Paul Amminger, Peter Bachman, Inmaculada Baeza, Cali F Bartholomeusz, Stefan Borgwardt, Xiaogang Chen, Sunah Choi, Cheryl M Corcoran, Camilo de la Fuente-Sandoval, Elena de la Serna, Montserrat Dolz, Bjørn H Ebdrup, Adriana Fortea, Alessio Fracasso, Paolo Fusar-Poli, Birte Yding Glenthøj, Louise Birkedal Glenthøj, Shalaila S Haas, Holly K Hamilton, Daniel J Hauke, Ying He, Karsten Heekeren, Onur Icin, Michael Kaess, Kiyoto Kasai, Minah Kim, Jochen Kindler, Mallory J Klaunig, Shinsuke Koike, Alexandra Korda, Tina D Kristensen, Jun Soo Kwon, Jimmy Lee, Martin Lepage, Siwei Liu, Rachel L Loewy, Xiaoqian Ma, Daniel H Mathalon, Patrick McGorry, Philip McGuire, Chantal Michel, Romina Mizrahi, Masafumi Mizuno, Daniel Muñoz-Samons, Barnaby Nelson, Takahiro Nemoto, Merete Nordentoft, Jayachandra M Raghava, Paul E Rasser, Francisco Reyes-Madrigal, Wulf Rössler, Daiki Sasabayashi, Ulrich Schall, Jason Schiffman, André Schmidt, Jai L Shah, Lukasz Smigielski, Gisela Sugranyes, Tsutomu Takahashi, Jinsong Tang, Sophia I Thomopoulos, Jordina Tor, Peter J Uhlhaas, Therese AMJ van Amelsvoort, Esther Via, James A Waltz, Stephen J Wood, Hidenori Yamasue, Juan H Zhou, Paul M Thompson, Dennis Hernaus, Maria Jalbrzikowski, ENIGMA Clinical High Risk for Psychosis Working Group

**Affiliations:** Department of Psychiatry and Behavioral Sciences, Boston Children’s Hospital, Boston, Massachusetts, United States of America; Department of Psychiatry, Harvard Medical School, Cambridge, Massachusetts, United States of America; Dept of Neuroimaging, Institute of Psychiatry, Psychology and Neuroscience, King’s College London, London, United Kingdom; WILL chair PSY team, Centre LilNCog, INSERM U-1172, Lille, France; Centre for Youth Mental Health, University of Melbourne, Melbourne, Victoria, Australia; Orygen, The National Centre of Excellence in Youth Mental Health, Melbourne, Victoria, Australia; Centro de Investigación Biomédica en Red de Salud Mental (CIBERSAM), Instituto de Salud Carlos III, Barcelona, Spain; Department of Child and Adolescent Psychiatry and Psychology, 2021SGR01319, Institute of Neuroscience, Hospital Clínic Barcelona, Barcelona, Spain; Department of Medicine, Institute of Neuroscience, University of Barcelona, Barcelona, Spain; Fundació de Recerca Clínic Barcelona-Institut d’Investigacions Biomèdiques August Pi i Sunyer (IDIBAPS), Barcelona, Spain; Department of Psychiatry, University of Basel, Basel, Switzerland; Department of Psychiatry and Psychotherapy, University of Lübeck, Lübeck, Germany; National Clinical Research Center for Mental Disorders and Department of Psychiatry, the Second Xiangya Hospital of Central South University, Changsha, Hunan, China; National Clinical Research Center for Geriatric Disorders, Xiangya Hospital, Central South University, Changsha, China; Department of Brain and Cognitive Sciences, Seoul National University College of Natural Sciences, Seoul, Republic of Korea; Department of Psychiatry, Icahn School of Medicine at Mount Sinai, New York City, New York, United States of America; Mental Illness Research, Education, and Clinical Center, James J Peters VA Medical Center, New York City, New York, United States of America; Laboratory of Experimental Psychiatry, Instituto Nacional de Neurología y Neurocirugía, Mexico City, Mexico; Child and Adolescent Mental Health Research Group, Institut de Recerca Sant Joan de Déu, Barcelona, Spain; Department of Child and Adolescent Mental Health, Hospital Sant Joan de Déu, Barcelona, Spain; Center for Neuropsychiatric Schizophrenia Research, Mental Health Centre Glostrup, Copenhagen University Hospital, Amager and Hvidovre, Denmark; Department of Clinical Medicine, Faculty of Health and Medical Sciences, University of Copenhagen, Copenhagen, Denmark; Department of Psychiatry and Psychology, Institute of Neuroscience, Hospital Clinic Barcelona, Barcelona, Spain; School of Neuroscience and Psychology, University of Glasgow, Glasgow, United Kingdom; Department of General Psychology, University of Padua, Padua, Italy; EPIC Lab, Department of Psychosis Studies, King’s College London, London, United Kingdom; Department of Brain and Behavioral Sciences, University of Pavia, Pavia, Italy; Outreach and Support in South-London (OASIS) service, South London and Maudsley (SLaM) NHS Foundation Trust, London, United Kingdom; Center for Neuropsychiatric Schizophrenia Research and Center for Clinical Intervention and Neuropsychiatric Schizophrenia Research, Mental Health Centre Glostrup, Copenhagen University Hospital, Amager and Hvidovre, Denmark; VIRTU Research Group, Mental Health Center Copenhagen, Copenhagen University Hospital, Copenhagen, Denmark; Department of Psychiatry & Behavioral Sciences, University of Minnesota, Minneapolis, Minnesota, United States of America; Department of Psychiatry and Behavioral Sciences, University of California San Francisco, San Francisco, California, United States of America; Minneapolis Veterans Affairs Health Care System, Minneapolis, Minnesota, United States of America; Department of Psychosis Studies, Institute of Psychiatry, Psychology and Neuroscience, King’s College London, London, United Kingdom; Department of Biostatistics & Health Informatics, Institute of Psychiatry, Psychology and Neuroscience, King’s College London, London, United Kingdom; King’s Institute for Artificial Intelligence, King’s College London, London, United Kingdom; Hawkes Institute, Department of Computer Science, University College London, London, United Kingdom; Department of Psychiatry and Psychotherapy I, LVR-Hospital Cologne, Cologne, Germany; Department of Psychiatry, Psychotherapy and Psychosomatics, Psychiatric University Hospital Zurich, University of Zurich, Zurich, Switzerland; Department of Diagnostic and Interventional Neuroradiology, Klinikum rechts der Isar, Technical University of Munich, Munich, Germany; Graduate Center of Medicine and Health, TUM School of Medicine and Health, Technical University of Munich, Munich, Germany; Department of Child and Adolescent Psychiatry, Center of Psychosocial Medicine, University of Heidelberg, Heidelberg, Germany; University Hospital of Child and Adolescent Psychiatry and Psychotherapy, University of Bern, Bern, Switzerland; Department of Neuropsychiatry, Graduate School of Medicine, The University of Tokyo, Tokyo, Japan; The University of Tokyo Institute for Diversity and Adaptation of Human Mind, The University of Tokyo, Tokyo, Japan; The International Research Center for Neurointelligence at The University of Tokyo Institutes for Advanced Study, The University of Tokyo, Tokyo, Japan; Department of Neuropsychiatry, Seoul National University Hospital, Seoul, Republic of Korea; Department of Psychiatry, Seoul National University College of Medicine, Seoul, Republic of Korea; Department of Psychology, University of Maryland, Baltimore County, Maryland, United States of America; Department of Child Neuropsychiatry, Graduate School of Medicine, The University of Tokyo, Tokyo, Japan; Center for Evolutionary Cognitive Sciences, Graduate School of Art and Sciences, The University of Tokyo, Tokyo, Japan; Department of Psychosis, Institute of Mental Health, Singapore; Lee Kong Chian School of Medicine, Nanyang Technological University, Singapore; Prevention and Early Intervention for Psychosis, Douglas Mental Health University Institute, Montreal, Quebec, Canada; Department of Psychiatry, McGill University, Montreal, Quebec, Canada; Centre for Sleep and Cognition, Yong Loo Lin School of Medicine, National University of Singapore, Singapore; Centre for Translational Magnetic Resonance Research, Yong Loo Lin School of Medicine, National University of Singapore, Singapore; San Francisco Veterans Affairs Health Care System, San Francisco, California, United States of America; Department of Psychiatry, University of Oxford, Oxford, United Kingdom; Douglas Research Center, Montreal, Quebec, Canada; Asaka Hospital, Koriyama, Fukushima, Japan; Department of Neuropsychiatry, Toho University School of Medicine, Tokyo, Japan; Copenhagen Research Center for Mental Health, Mental Health Center Copenhagen, University of Copenhagen, Copenhagen, Denmark; Department of Clinical Physiology, Nuclear Medicine and PET, Functional Imaging Unit, University of Copenhagen, Glostrup, Denmark; Priority Centre for Brain and Mental Health Research, The University of Newcastle, Newcastle, New South Wales, Australia; Department of Psychiatry and Psychotherapy, Charité Universitätsmedizin Berlin, Berlin, Germany; Department of Neuropsychiatry, University of Toyama Graduate School of Medicine and Pharmaceutical Sciences, Toyama, Japan; Research Center for Idling Brain Science, University of Toyama, Toyama, Japan; Priority Research Centre Grow Up Well, The University of Newcastle, Newcastle, New South Wales, Australia; Department of Psychological Science, University of California Irvine, Irvine, California, United States of America; Department of Clinical Research, University of Basel, Basel, Switzerland; Department of Child and Adolescent Psychiatry, Psychiatric University Hospital Zurich, University of Zurich, Zurich, Switzerland; Department of Psychiatry, Sir Run Run Shaw Hospital, School of Medicine, Zhejiang University, Hangzhou, China; Key Laboratory of Medical Neurobiology of Zhejiang Province, School of Medicine, Zhejiang University, Hangzhou, China; Imaging Genetics Center, Mark and Mary Stevens Neuroimaging and Informatics Institute, Keck School of Medicine, University of Southern California, Los Angeles, California, United States of America; Department of Child and Adolescent Psychiatry, Charité Universitätsmedizin, Berlin, Germany; Institute of Neuroscience and Psychology, University of Glasgow, Glasgow, United Kingdom; Department of Psychiatry and Neuropsychology, Mental Health and Neuroscience Research Institute, Faculty of Health Medicine and Life Sciences, Maastricht University, Maastricht, the Netherlands; Maryland Psychiatric Research Center, Department of Psychiatry, University of Maryland School of Medicine, Baltimore, Maryland, United States of America; Centre for Mental Health and Brain Sciences, Swinburne University of Technology, Melbourne, Victoria, Australia; School of Psychology, University of Birmingham, Birmingham, United Kingdom; Melbourne School of Psychological Sciences, University of Melbourne, Melbourne, Victoria, Australia; Department of Psychiatry, Hamamatsu University School of Medicine, Hamamatsu City, Japan; Department of Electrical and Computer Engineering, Integrative Sciences and Engineering Programme (ISEP), NUS Graduate School, National University of Singapore, Singapore; Cerebral Imaging Centre, Douglas Mental Health University Institute, Montreal, Quebec, Canada; Department of Biological and Biomedical Engineering, McGill University, Montreal, Quebec, Canada; Department of Psychiatry, Psychiatry Neuroimaging Laboratory, Brigham and Women’s Hospital, Harvard Medical School, Boston, Massachusetts, United States of America; Department of Psychiatry, Columbia University, New York City, New York, United States of America; New York State Psychiatric Institute, New York City, New York, United States of America; Department of Psychiatry, Amsterdam University Medical Centre, Amsterdam, The Netherlands; Arkin, Amsterdam, The Netherlands; Faculty of Social Sciences, University of Stavanger, Stavanger, Norway; TIPS Centre for Clinical Research in Psychosis, Stavanger University Hospital, Stavanger, Norway; Department of Psychiatry, University of Pittsburgh, Pittsburgh, Pennsylvania, United States of America; Translational Research Center, University Hospital of Psychiatry and Psychotherapy, University of Bern, Bern, Switzerland; Faculty of Behavioural and Movement Sciences, Department of Clinical, Neuro and Developmental Psychology, Vrije Universiteit Amsterdam, Amsterdam, The Netherlands; Sakura Medical Center, Toho University, Tokyo, Japan; Department of Criminology, Vrije Universiteit, Amsterdam, The Netherlands; Department of Psychiatry, University Medical Centre Utrecht, Utrecht, The Netherlands; Division of Psychiatry, University of Edinburgh, Edinburgh, United Kingdom; Australian Research Centre for Sex, Health and Society, La Trobe University, Melbourne, Victoria, Australia; School of Population & Global Health, University of Western Australia, Perth, Western Australia, Australia; Hunan Key Laboratory of Psychiatry and Mental Health, the Second Xiangya Hospital, Central South University, Changsha, China; Melbourne Neuropsychiatry Centre, Department of Psychiatry, University of Melbourne & Melbourne Health, Carlton South, Victoria, Australia; Florey Institute of Neuroscience and Mental Health, The University of Melbourne, Parkville, Victoria, Australia; Monash Institute of Pharmaceutical Sciences (MIPS), Monash University Royal Parade, Parkville, Victoria, Australia; Neuropsychiatry, The Royal Melbourne Hospital, Melbourne, Victoria, Australia; University of Minnesota Medical School, Minneapolis, Minnesota, United States of America; Institute for Mental and Physical Health and Clinical Translation (IMPACT), Deakin University, Geelong, Victoria, Australia; School of Health Sciences, University of Manchester, Manchester, UK

**Keywords:** brain structure, structural magnetic resonance imaging, prodromal, schizophrenia, cortical thickness, normative modeling, ENIGMA

## Abstract

**Importance:** Psychosis neuroimaging summary scores may reflect neuroanatomic vulnerability for psychosis. The extent to which neuroimaging summary scores quantify group status in youth at Clinical High Risk for Psychosis (CHR) is unknown.

**Objective:** To compare psychosis-related neuroimaging summary scores between CHR and healthy controls, to compare scores in CHR participants with and without subsequent psychosis transition, and to examine whether group differences vary between original and normative-model-based scores.

**Design:** Cross-sectional neuroimaging and clinical assessment with longitudinal clinical follow-up. Using T1-weighted MRI data, we created Psychosis Neuroscores by weighting regional neuroimaging measures by ENIGMA schizophrenia effect sizes and summing across regions for each individual. We compared Psychosis Neuroscores in CHR vs. healthy controls (HC), and in CHR who developed psychosis (CHR-PS+) vs. CHR who did not (CHR-PS-) vs. HC. Next, we calculated developmentally informed scores (i.e., Dev-Neuroscores), using regional deviations from three normative modeling platforms. Steiger’s Z-tests compared effect sizes between Psychosis Neuroscore versions and between the Psychosis Neuroscore and Neuroscores for Major Depressive Disorder and Bipolar Disorder.

**Setting:** Multi-site study.

**Participants:** Twenty-nine international sites participated in the Enhancing Neuroimaging Genetics through Meta-Analysis (ENIGMA) CHR Working Group, comprising N=3,525 individuals (9.5-39.9 years): N=2,188 CHR and N=1,337 HC.

**Exposures:** T1-weighted brain MRI scans.

**Main Outcomes:** Group differences in Psychosis Neuroscores and Dev-Neuroscores.

**Results:** CHR (N=2,188) had significantly higher Psychosis Neuroscores compared to HC (N=1,337; *d*=0.16, *p_FDR_*=1.4e-05). Psychosis Dev-Neuroscore*_PCNtoolkit_*, which was calculated using the PCNtoolkit normative modeling platform, was also higher in CHR vs. HC (*d*=0.30, *p_FDR_*=9.2e-16). The developmentally-informed score distinguished CHR from HC better than the original Psychosis Neuroscore (*z*=2.74,*p_FDR_*=7.1e-03). A similar pattern was observed for HC vs. CHR-PS+ and HC vs. CHR-PS-. In comparison to CHR-PS-, CHR-PS+ had higher developmentally informed Major Depressive Disorder (*d*=0.15,*p_FDR_*=0.04) and Transdiagnostic Neuroscores (*d*=0.14,*p_FDR_*=0.05).

**Conclusions and Relevance:** Incorporating developmental heterogeneity into neuroimaging summary scores increases group difference effect sizes between CHR and HC. Furthermore, both shared and disorder-specific neuroanatomic alterations are relevant to psychosis transition.

**Key Points:** *Question:* To what extent do psychosis neuroimaging summary scores differentiate youth at clinical high risk from psychosis (CHR) from healthy controls and differentiate between CHR with and without later psychosis transition? Do group differences improve when normative modeling is incorporated into neuroimaging summary scores?

*Findings:* In this case-control study of 3,525 participants, higher psychosis neuroimaging summary scores significantly differentiated CHR from healthy controls. Incorporating normative modeling further improved case-control differentiation, largely driven by greater mean differences between groups. Within the CHR group, developmentally-informed depression and transdiagnostic scores differentiated those who later developed psychosis from those who did not.

*Meaning:* Neuroscores are a promising way to study psychosis risk that reflects both the complexity of the brain and the developmental stage of the young people at CHR, making progress towards identifying brain-based biomarkers of psychosis risk.

## Introduction

The Clinical High Risk for psychosis (CHR) approach facilitates early detection and intervention in young people at elevated risk for psychosis^1^. Help-seeking individuals meet CHR criteria if they experience attenuated or brief psychotic symptoms or have a family history of psychosis and recent functional decline but do not meet diagnostic criteria for psychosis. Approximately 19-25% of individuals at CHR develop a psychotic disorder within 2-3 years of identification^2^, although conversion rates vary, likely due to heterogeneous recruitment and sampling strategies^3^. Many who do not develop psychosis experience persistent subthreshold symptoms, other diagnoses, or functional impairment, with fewer than half fully remitting^4–7^.

MRI studies have identified widespread, subtle structural brain alterations in CHR, particularly in temporal and prefrontal regions^8–23^. These patterns in CHR resemble those of adults with schizophrenia and individuals with 22q11.2 deletion syndrome and psychosis^18,19,24,25^, suggesting common neuroanatomical abnormalities across the psychosis spectrum. These distributed alterations can be aggregated across brain regions, creating an index of psychosis liability. This is analogous to using polygenic risk scores, which combine weighted effects of genetic variants across the genome into a single measure of disease liability^26,27^. We applied this approach with ENIGMA Schizophrenia case-control effect sizes^28,29^, deriving a “Psychosis Neuroscore” for each individual, which putatively indexes psychosis neuroanatomical liability. Higher Psychosis Neuroscores consistently discriminated cases from controls, with moderate effect sizes exceeding those of individual brain regions^30^. Neuroimaging summary scores calculated by others find higher scores are associated with greater negative symptom severity^31,32^. Evaluating the ability of neuroimaging summary scores to differentiate between CHR who subsequently transition to psychosis and those who do not represent an important step toward earlier identification of psychosis risk.

Unlike genetic variation, which is largely stable across the lifespan, brain structure changes substantially across the first three decades of life^33–40^. These changes are relevant to psychosis onset^10,22,23,41,42^. Brain regions that typically undergo protracted development exhibit accelerated decline in individuals who develop psychosis^16,22,43,44^. Like pediatric growth charts used for early identification of atypical development in height or weight^33^, normative models of neuroimaging data provide reference distributions of MRI phenotypes that capture “age-typical” patterns^34,35,40,45–47^. Quantifying individual deviations from these distributions may improve Neuroscore performance in distinguishing CHR individuals.

In adults with psychosis, deviations in brain regions calculated from normative models significantly improved case-control classification^46^ compared to original brain measures. Furthermore, a normative modeling study showed a subset of CHR who later developed psychosis has a greater percentage of structural deviations in temporal regions than healthy controls and CHR who did not develop psychosis, suggesting that extreme neuroanatomical deviations are relevant to psychosis onset in some individuals^24^. Whether incorporating normative deviations improves score discrimination remains unknown.

Multiple normative modeling platforms for neuroimaging data have been created, including the Predictive Clinical Neuroscience Toolkit (PCNtoolkit)^35^, BrainChart^34^, and CentileBrain^45^. Despite sample overlaps, platforms differ in modeling, parameters, and site harmonization. Comparing platforms may lead to improvements in MRI-based psychiatric risk quantification, particularly in youth undergoing brain maturation.

Using T1-weighted MRI data from the multisite ENIGMA CHR dataset, we evaluated Psychosis Neuroscore discrimination between CHR and healthy controls (HC), and CHR who later develop psychosis (CHR-PS+) versus those who do not (CHR-PS-) and HC. We hypothesized that CHR and CHR-PS+ would have higher Psychosis Neuroscores than other groups. We also created developmentally sensitive Neuroscores, i.e., “Dev-Neuroscores”, using regional deviations from normative references rather than the original values. We also compared group differences using the developmentally-informed scores and then effect sizes from these scores with the original Neuroscore group differences. We hypothesized that the Dev-Neuroscore would yield larger group differences. We tested associations between Psychosis Neuroscores, Dev-Neuroscores and positive and negative symptoms in CHR, hypothesizing that higher scores would be associated with greater symptom severity. Finally, we assessed specificity by comparing Psychosis Neuroscores and Dev-Neuroscores with Neuroscores and Dev-Neuroscores for Major Depressive Disorder (MDD) and Bipolar Disorder.

## Methods

### Participants

The sample consisted of 3,525 individuals (N=2,188 CHR, N=1,337 HC, Table 1) from 29 sites in the ENIGMA Clinical High Risk for Psychosis Working Group^18^. CHR status was ascertained at each site using the Structured Interview for Psychosis Risk Syndromes (SIPS, N=1,298)^48^, Comprehensive Assessment of At-Risk Mental States (CAARMS, N=821)^49^ or Brief Psychiatric Rating Scale (N=69)^50^. Among 1,848 CHR with follow-up data, N=300 (16%) later developed psychosis (CHR-PS+). Psychosis transition was assessed at follow-up (mean=30.1 months). eTable 1 and Figure 1 detail site-specific eligibility criteria and study approach, respectively. All sites obtained IRB approval and written informed consent from participants or guardians if <18 years. De-identified data were shared in a Boston Children’s Hospital repository.

**Figure 1.**
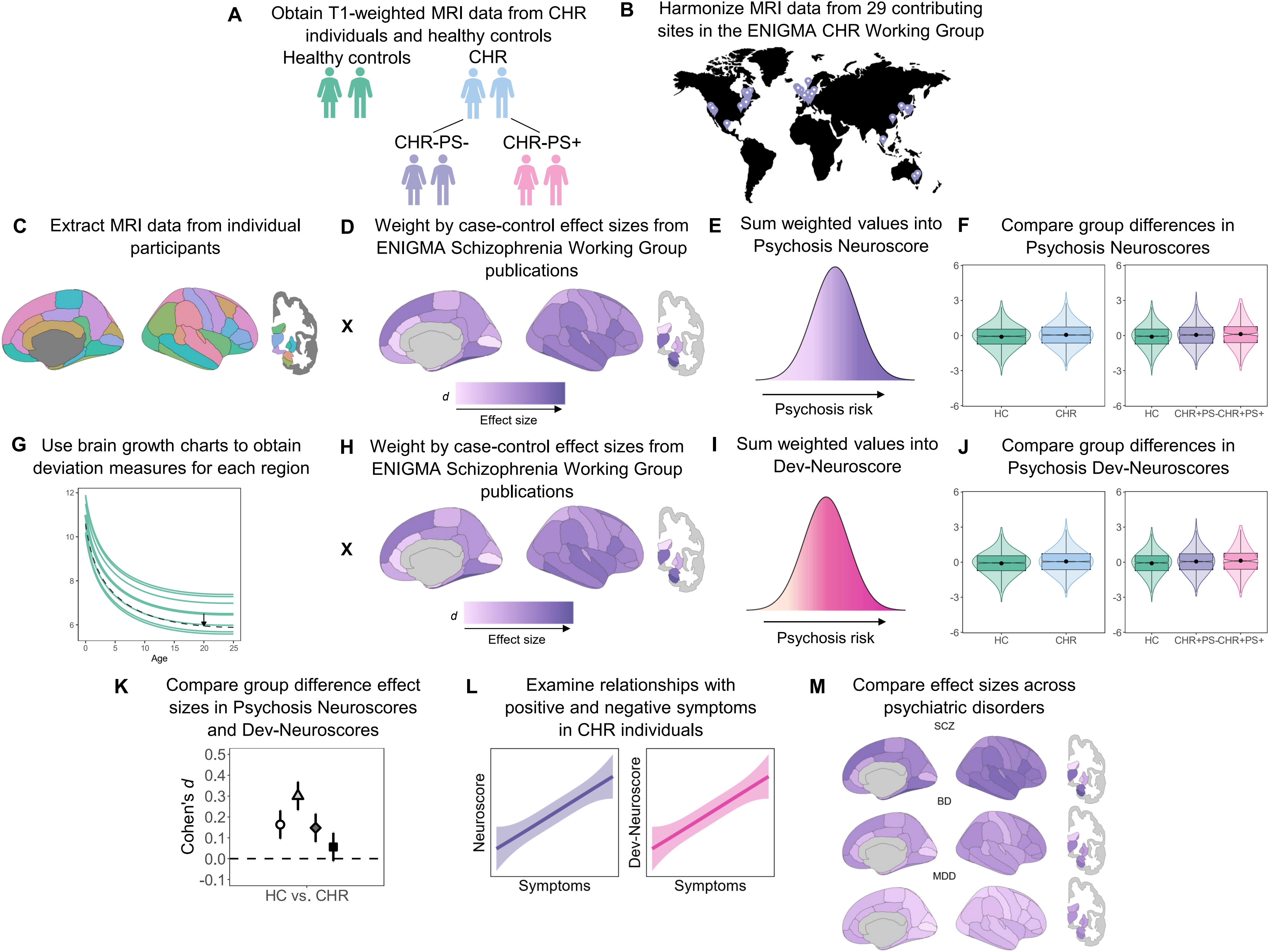
Overview of study procedures. A. We obtained T1-weighted MRI from CHR individuals and healthy controls from the ENIGMA CHR Working Group. B. We harmonized data from 29 contributing sites. C. We extracted regional MRI measures, including surface area, cortical thickness, and subcortical volume from all participants. D. We weighted individual MRI measures by Cohen’s *d* effect sizes for case-control differences in regional brain measures from the ENIGMA Schizophrenia Working Group. E. We summed the weighted values to create a single Psychosis Neuroscore for each participant. We also calculated separate Psychosis Neuroscores using individual brain measures for each participant (e.g., cortical thickness only). F. We examined group differences in Psychosis Neuroscores. G. We used brain growth charts, which provide normative reference curves of “typical” neurodevelopment, to obtain deviation measures for each region for each individual. H. We weighted individual deviation measures by case-control effect sizes in regional brain measures from the ENIGMA Schizophrenia Working Group. I. We summed the weighted values to create developmentally-informed Neuroscores, i.e. Dev-Neuroscores. We also calculated Dev-Neuroscores using individual brain measures (e.g., cortical thickness only). J. We compared group differences in Psychosis Dev-Neuroscores. K. We compared effect sizes for Psychosis Neuroscores vs. Dev-Neuroscores. L. We examined relationships between Neuroscores and Dev-Neuroscores and positive and negative psychosis symptoms (CHR participants only). M. We compared Psychosis Neuroscores and Dev-Neuroscores to Neuroscores and Dev-Neuroscores for Major Depressive Disorder and Bipolar Disorder. Abbreviations: BD, bipolar disorder; CHR, clinical high risk for psychosis; CHR-PS+, individuals at clinical high risk who transition to a psychotic disorder; CHR-PS-, clinical high risk individuals who do not transition to a psychotic disorder; HC, healthy controls; MDD, major depressive disorder; MRI, magnetic resonance imaging; SCZ, schizophrenia.

**Table 1.** Demographic information for healthy controls (HC) and individuals at clinical high risk for psychosis (CHR), CHR individuals who develop psychosis (CHR-PS+) and CHR individuals who do not develop psychosis (CHR-PS-) at each site.

| **Site<sup>a</sup>** | **HC** |  |  |  | **CHR** |  |  |  | **CHR-PS+<sup>b</sup>** |  |  |  | **CHR-PS-<sup>b</sup>** |  |  |  | **Transition rate, %** | **Follow-up length, mean (SD), in months** |
|  | **N** | **Female, N (%)** | **Mean (SD) age in years** | **Age range in years** | **N** | **Female, N (%)** | **Mean (SD) age in years** | **Age range in years** | **N** | **Female, N (%)** | **Mean (SD) age in years** | **Age range in years** | **N** | **Female, N (%)** | **Mean (SD) age in years** | **Age range in years** |  |  |
|---|---|---|---|---|---|---|---|---|---|---|---|---|---|---|---|---|---|---|
| Amsterdam | 23 | 13 (57) | 23.5 (2.8) | 19-32.2 | 16 | 10 (62) | 23.6 (2.5) | 20-30 | 0 | NA<sup>c</sup> | NA<sup>c</sup> | NA<sup>c</sup> | 16 | 10 (62) | 23.6 (2.5) | 19.6-30 | NA<sup>c</sup> | 24 (0) |
| Barcelona-HSJD | 44 | 18 (41) | 15.6 (1.6) | 13-18 | 55 | 32 (58) | 15.2 (1.6) | 11-17.9 | 7 | 3 (43) | 15.7 (2.4) | 11.6-17.9 | 35 | 23 (66) | 15.2 (1.5) | 11.4-17.8 | 16.7 | 17.4 (4.8) |
| Bern | 17 | 6 (35) | 20.2 (6.1) | 13-33.7 | 43 | 22 (51) | 18.5 (5.1) | 10-35.3 | 0 | NA<sup>c</sup> | NA<sup>c</sup> | NA<sup>c</sup> | 19 | 11 (58) | 16.8 (3.8) | 9.5-26.1 | NA<sup>c</sup> | 15.8 (5.7) |
| CSU | 59 | 25 (42) | 21.5 (3.1) | 15-30 | 52 | 24 (46) | 19.5 (5) | 13-35 | 21 | 12 (57) | 19.4 (5.1) | 13-35 | 31 | 12 (39) | 19.5 (5) | 13-30 | 40.4 | 14.7 (7.6) |
| Columbia1 | 9 | 2 (22) | 24.4 (4.1) | 20-33.1 | 17 | 9 (53) | 22.9 (5) | 15-30.7 | 3 | 2 (67) | 19.4 (7.3) | 14.9-27.8 | 14 | 7 (50) | 23.6 (4.3) | 15.9-30.7 | 17.6 | 20.6 (10.3) |
| Columbia2 | 15 | 9 (60) | 26.2 (2.2) | 22-30.1 | 19 | 7 (37) | 23.3 (3.6) | 18-30.8 | NA<sup>c</sup> | NA<sup>c</sup> | NA<sup>c</sup> | NA<sup>c</sup> | NA<sup>c</sup> | NA | NA<sup>c</sup> | NA<sup>c</sup> | NA<sup>c</sup> | NA<sup>c</sup> |
| Copenhagen | 59 | 29 (49) | 24.8 (3.3) | 20-35 | 163 | 86 (53) | 24.2 (4.2) | 18-38 | 13 | 5 (38) | 23.1 (3.4) | 18-29 | 95 | 54 (57) | 24.5 (4.6) | 18-38 | 12 | 11.8 (1.2) |
| Douglas_McGill | 36 | 11 (31) | 23.9 (4.5) | 18-35 | 39 | 21 (54) | 20.8 (5.1) | 14-34 | 1 | 1 (100) | 26 (0) | 26-26 | 34 | 19 (56) | 20.5 (5) | 14-34 | 2.9 | 6 (0) |
| Glasgow | 46 | 30 (65) | 22.8 (3.6) | 18-32 | 80 | 63 (79) | 22.2 (4.8) | 17-34 | 6 | 5 (83) | 18.5 (1.9) | 17-22 | 74 | 58 (78) | 22.5 (4.8) | 17-34 | 7.5 | 20.2 (9.9) |
| IDIBAPS | 54 | 35 (65) | 15.9 (1.6) | 11-18.3 | 74 | 49 (66) | 15.3 (1.7) | 10-18.1 | 17 | 11 (65) | 15.1 (1.4) | 12.6-17.2 | 42 | 28 (67) | 15.5 (1.9) | 10.3-18.1 | 28.8 | 14.3 (5.5) |
| ISMMS | 12 | 5 (42) | 27.9 (3.8) | 23-34.8 | 25 | 13 (52) | 23.4 (5.4) | 17-34.9 | 1 | 0 (0) | 26.3 (0) | 26.3-26.3 | 12 | 7 (58) | 23.6 (5.5) | 17.2-34.9 | 7.7 | 6 (0) |
| KCL01 | 29 | 10 (34) | 24.5 (4.7) | 20-36 | 81 | 25 (31) | 22.6 (4.4) | 18-38 | 6 | 0 (0) | 24 (4.4) | 18-28.9 | 62 | 20 (32) | 22.3 (4.6) | 18-38 | 8.8 | 18.8 (8.7) |
| MPRC | 20 | 8 (40) | 17.8 (4.3) | 12-24 | 31 | 16 (52) | 17 (3.2) | 12-22 | 3 | 1 (33) | 16 (4.4) | 13-21 | 10 | 5 (50) | 15.8 (2.7) | 12-20 | 23.1 | 7.1 (1.1) |
| Maastricht | 38 | 12 (32) | 25.6 (5.7) | 18-39.2 | 48 | 14 (29) | 20.2 (4.1) | 12-29 | 6 | 2 (33) | 20.5 (5.2) | 15-26 | 25 | 8 (32) | 18.6 (3.4) | 12-27 | 19.4 | NA<sup>c</sup> |
| Melbourne | 92 | 42 (46) | 21.9 (3.6) | 15-30.3 | 249 | 124 (50) | 19.7 (3.4) | 14-29 | 71 | 31 (44) | 19.5 (3.5) | 14-29 | 165 | 85 (52) | 19.8 (3.4) | 14-28 | 30.1 | 71.4 (53.7) |
| Mexico City | 38 | 10 (26) | 20.9 (3.4) | 15-28 | 33 | 7 (21) | 19.5 (4.1) | 13-31 | 7 | 2 (29) | 20.4 (6) | 15-31 | 26 | 5 (19) | 19.3 (3.6) | 13-27 | 21.2 | 24 (0) |
| NAPLS3 | 82 | 40 (49) | 19 (4.4) | 12-30.1 | 494 | 221 (45) | 18.8 (4) | 12-30.9 | 53 | 23 (43) | 19.5 (4.2) | 12.1-30.1 | 403 | 180 (45) | 18.9 (4.1) | 12-30.9 | 11.6 | NA<sup>c</sup> |
| Newcastle | 17 | 13 (76) | 20.3 (1.9) | 17-23.9 | 45 | 24 (53) | 19.6 (2.2) | 15-24.1 | 1 | 0 (0) | 17.4 (0) | 17.4-17.4 | 41 | 22 (54) | 19.6 (2.2) | 14.7-24.1 | 2.4 | 21.5 (12) |
| Pitt | 65 | 26 (40) | 23 (5.9) | 14-39.6 | 26 | 14 (54) | 20.8 (5.3) | 12-35.8 | 2 | 1 (50) | 17 (0.8) | 16.5-17.6 | 10 | 6 (60) | 20.1 (6.4) | 12.4-35.8 | 16.7 | 13.2 (3.8) |
| SCOREBasel | 55 | 29 (53) | 26 (3.9) | 19-39 | 69 | 22 (32) | 25.1 (5.1) | 18-39.8 | 16 | 8 (50) | 26.6 (7) | 19.5-38.8 | 53 | 14 (26) | 24.6 (4.3) | 18-39.8 | 23.2 | NA<sup>c</sup> |
| SNUH | 74 | 24 (32) | 21.2 (2.5) | 17-27 | 74 | 19 (26) | 20.7 (3.8) | 15-34 | 9 | 3 (33) | 22 (5) | 16-33 | 46 | 11 (24) | 20.4 (3.7) | 15-34 | 16.4 | 30.9 (17.2) |
| Singapore | 53 | 25 (47) | 22 (4.2) | 14-29.8 | 100 | 32 (32) | 21.9 (3.6) | 14-29.8 | 11 | 3 (27) | 20.1 (3.1) | 14.8-26.5 | 88 | 28 (32) | 22.1 (3.6) | 14.5-29.8 | 11.1 | 18.9 (5.9) |
| Stavanger | 33 | 16 (48) | 17 (3.1) | 13-27 | 37 | 22 (59) | 16.6 (2.4) | 13-25 | 5 | 4 (80) | 16.2 (2.7) | 13-19 | 31 | 18 (58) | 16.7 (2.3) | 14-25 | 13.9 | 24 (0) |
| Toho | 16 | 8 (50) | 23.2 (2.9) | 18-28 | 40 | 28 (70) | 23.7 (6.9) | 13-39 | 4 | 3 (75) | 19 (4.4) | 14-24 | 36 | 25 (69) | 24.2 (7) | 13-39 | 10 | 12 (0) |
| Tokyo | 25 | 12 (48) | 22.1 (2.8) | 16-25 | 39 | 18 (46) | 20.9 (3.5) | 14-29 | 3 | 0 (0) | 22.7 (4.7) | 19-28 | 25 | 15 (60) | 20.5 (3.1) | 14-27 | 10.7 | 26.5 (12.1) |
| Toronto | 39 | 16 (41) | 25.5 (5.2) | 18-38.2 | 27 | 12 (44) | 20.8 (1.8) | 18-26.6 | 0 | NA<sup>c</sup> | NA<sup>c</sup> | NA<sup>c</sup> | 4 | 2 (50) | 19.7 (1.1) | 18.1-20.6 | NA<sup>c</sup> | 24 (0) |
| Toyama | 141 | 67 (48) | 25.1 (4.2) | 18-38 | 79 | 35 (44) | 18.5 (4) | 13-31.4 | 10 | 3 (30) | 20.8 (5.7) | 14.9-31.4 | 69 | 32 (46) | 18.1 (3.7) | 12.6-29.8 | 12.7 | 37.4 (34.2) |
| UCSF | 103 | 43 (42) | 23.7 (7.5) | 13-39.9 | 71 | 34 (48) | 19.3 (4.4) | 12-32.4 | 13 | 5 (38) | 21.4 (4.4) | 15.8-29 | 47 | 23 (49) | 19 (4.1) | 12.4-28.8 | 21.7 | 21 (5.4) |
| Zurich01 | 43 | 22 (51) | 22.2 (5.6) | 13-36 | 62 | 25 (40) | 19.1 (4.9) | 13-35 | 11 | 2 (18) | 18.5 (3.4) | 14-24 | 35 | 14 (40) | 19.1 (5.3) | 13-35 | 23.9 | 20.3 (12.5) |
| All sites | 1337 | 606 (45) | 22.3 (5.2) | 11-39.9 | 2188 | 1028 (47) | 20.2 (4.7) | 10-39.8 | 300 | 130 (43) | 19.9 (4.7) | 11.6-38.8 | 1548 | 742 (48) | 20.1 (4.7) | 9.5-39.8 | 16.2 | 30.1 (34.1) |

<sup>a</sup> Site name abbreviations as follows: Amsterdam, Vrije Universiteit Amsterdam, The Netherlands; Barcelona-HSJD, Hospital Sant Joan de Déu Barcelona, Barcelona, Spain; Bern, University Hospital of Child and Adolescent Psychiatry and Psychotherapy, University of Bern, Switzerland; CSU, Central South University, China; Columbia1, New York State Psychiatric Institute, Columbia University, USA; Columbia2, New York State Psychiatric Institute, Columbia University, USA; Copenhagen, Mental Health Center Copenhagen and CINS, Mental Health Center Glostrup, University of Copenhagen, Denmark; Douglas\_McGill, Douglas Mental Health University Institute, McGill University, Montreal, Canada; Glasgow, Institute of Neuroscience and Psychology, University of Glasgow, Scotland; IDIBAPS, August Pi i Sunyer Biomedical Research Institute, Barcelona, Spain; ISMMS, Icahn School of Medicine at Mount Sinai, USA; KCL01, Institute of Psychiatry, Psychology & Neuroscience, King's College London, UK; Maastricht, Maastricht University, The Netherlands; Melbourne, University of Melbourne, Australia; Mexico City, Instituto Nacional de Neurología y Neurocirugía, Mexico City, Mexico; MPRC, Maryland Psychiatric Research Center, University of Maryland School of Medicine, USA; NAPLS3, The North American Prodrome Longitudinal Study; Newcastle, University of Newcastle, Australia; Pitt, University of Pittsburgh, USA; SCOREBasel, University of Basel, Switzerland; Singapore, Institute of Mental Health, Singapore and National University of Singapore, Singapore; SNUH, Seoul National University, South Korea; Stavanger, Stavanger University Hospital, Norway; Toho, Department of Neuropsychiatry, Toho University School of Medicine, Japan; Tokyo, Department of Neuropsychiatry, Graduate School of Medicine, The University of Tokyo; Toronto, Centre for Addiction and Mental Health, University of Toronto, Canada; Toyama, University of Toyama Graduate School of Medicine and Pharmaceutical Sciences, Japan; UCSF, University of California, San Francisco, USA; Zurich01, Psychiatric Hospital, University of Zurich, Switzerland. Additional site details can be found in eTable 1 in the Supplement.
<sup>b</sup> Values for the CHR-PS+ and CHR-PS− groups do not always sum to the number of individuals at CHR at each site because there were individuals at CHR without follow-up data (n = 340), data not shown in this table.
<sup>c</sup> Data were not available either because CHR individuals did not develop a psychotic disorder at a particular site or because follow-up data were not available.

### MRI Acquisition and Processing

T1-weighted MRI scans were obtained from 51 scanners (eTable 2, eFigure 1) and processed using FreeSurfer^51^. Using standardized ENIGMA protocols^52^, we extracted 68 cortical thickness, 68 surface area, and 16 subcortical volume measures and performed quality control procedures. We corrected for scanner protocol using ComBat-GAM^53^, which adjusts for scanner protocol using generalized additive models while preserving site-specific variance associated with sex, group, and non-linear age effects.

### Psychosis Neuroscore Calculation

To calculate Psychosis Neuroscores, we regressed out age and sex effects with generalized linear models. We z-scored brain regions across the entire sample and multiplied each z-score with the corresponding regional Cohen’s *d* case-control effect size from ENIGMA Schizophrenia studies^28,29^. We summed weighted values to create a score for each individual, with higher scores putatively indicating higher neuroanatomical psychosis liability. We calculated an overall Psychosis Neuroscore using all measures, and separate Psychosis Neuroscores for cortical thickness, surface area and subcortical volume.

### Dev-Neuroscore Calculation

To account for age-related brain structural effects, we calculated Psychosis Dev-Neuroscores using three normative modeling platforms: PCNtoolkit^35^; BrainChart^34^, and CentileBrain^45^. We tested several because each platform differed in modeling approaches, samples, and site harmonization methods, with no clear a priori advantage from one platform (Supplemental Text, eTable 3). We derived regional deviations from the PCNtoolkit and the CentileBrain platform for each participant. To calculate deviations from the Brainchart platform, we first derived regional centiles and then z-scored the centiles using the qnorm function in R. We then multiplied these deviations by the corresponding ENIGMA Schizophrenia effect sizes^28,29^ and summed the values, creating three separate Psychosis Dev-Neuroscores: 1) Dev-Neuroscore*_PCNtoolkit_*^35^, 2) Dev-Neuroscore*_BrainChart_*^34^, and 3) Dev-Neuroscore*_CentileBrain_*^45^.

### Neuroscores and Dev-Neuroscores for Other Psychiatric Disorders

To evaluate the specificity of Psychosis Neuroscores and Dev-Neuroscores, we calculated Neuroscores and Dev-Neuroscores for MDD and Bipolar Disorder using the respective ENIGMA results^54–57^. We selected these disorders because their onset overlaps the typical age of psychosis onset^58^.

### Positive and Negative Symptoms

We measured positive and negative symptoms using the SIPS^48^ (N=1,601) or CAARMS (N=996)^49^. As previously reported^24,59,60^, we z-scored CAARMS and SIPS symptom scores separately.

### Statistical Analysis

Generalized linear models tested group differences in Psychosis Neuroscores and Dev-Neuroscores. Scanner protocol, age, and sex were not included as covariates because we adjusted for these variables prior to score calculation. The dependent variable was the summary score and the independent variable was group status: 1) HC vs. CHR or 2) HC vs. CHR-PS+ vs. CHR-PS-. Steiger’s Z-tests tested whether Psychosis Dev-Neuroscore effect sizes were greater than Psychosis Neuroscores. Within CHR, we used generalized linear models to test associations between neuroimaging scores and positive or negative symptoms, including age and sex as covariates, given known associations with psychotic symptoms^61,62^.

Generalized linear models also tested group differences in neuroimaging summary scores for MDD and Bipolar Disorder. Z-tests compared group effects for these scores to group effects for Psychosis Neuroscores.

We assessed the robustness of our findings by 1) adding antipsychotic medication status (yes/no) to models; 2) conducting jackknife resampling analyses; 3) adjusting score calculations for covariation between brain regions (eMethods), 4) restricting the number of brain regions included in Neuroscore calculations, based on more stringent statistical thresholds; and 5) comparing Neuroscores using a common number of brain regions (N=82), given differences in regional availability across platforms. We also re-calculated CentileBrain and BrainChart Dev-Neuroscores without using ComBat-GAM and tested group differences using generalized linear mixed models, with scanner protocol as a random effect.

We used the False Discovery Rate (FDR) to correct for multiple comparisons across all models (*p*≤0.05)^63^.

## Results

### Developmentally-Informed Psychosis Neuroscores Improve CHR Group Differences

CHR had higher Psychosis Neuroscores compared to HC (*d*=0.16, *p_FDR_*=1.4e-05, Figure 2A, Table 2). Similarly, Psychosis Dev-Neuroscores built using PCNtoolkit were higher in CHR vs. HC (*d*=0.30, *p_FDR_*=9.2e-16, Figure 2B). This pattern was also observed for Psychosis Dev-Neuroscores built using the BrainChart platform (*d*=0.15, *p_FDR_*=4.9e-05, Figure 2C). Z-tests indicated that the effect size associated with CHR vs. HC was greater for the Psychosis Dev-Neuroscore*_PCNtoolkit_* vs. the original Psychosis Neuroscore (*z*=2.74, *p_FDR_*=7.1e-03, eTable 5, Figure 2L) but not for the Psychosis Dev-Neuroscore*_BrainChart_* vs. the original Psychosis Neuroscore (z=-0.22, *p_FDR_*=0.48, eTable 5, Figure 2L). Psychosis Dev-Neuroscore*_CentileBrain_* did not significantly differentiate groups (*d*=0.06, *p_FDR_*=0.17, Figure 2D). Results were similar in Psychosis Neuroscores and Dev-Neuroscores calculated using only cortical thickness, surface area, and/or subcortical volume measures (eTables 6-8). Post-hoc analyses revealed that greater effect sizes for Dev-Neuroscore*_PCNtoolkit_* were largely driven by larger group differences (eTable 9).

**Figure 2.**
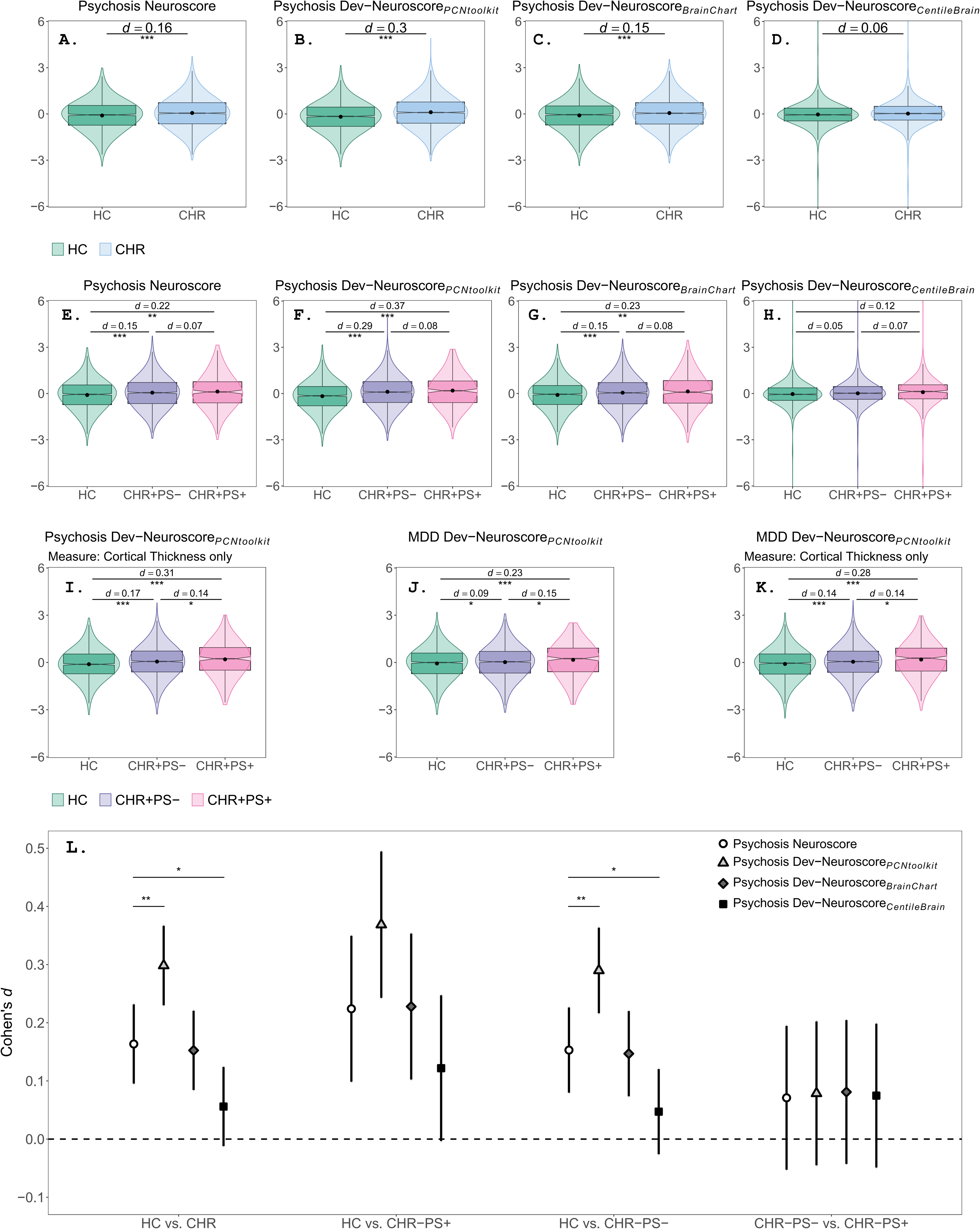
Group differences for Psychosis Neuroscores and Dev-Neuroscores between individuals at clinical high risk for developing psychosis (CHR) and healthy controls (HC). Group differences between individuals at clinical high risk (CHR) and healthy controls (HC) in A) Psychosis Neuroscores and developmentally-informed Neuroscores (Dev-Neuroscores) from the B) PCNtoolkit, C) BrainChart, and D) CentileBrain normative modeling platforms. Group differences between individuals at clinical high risk who transition to a psychotic disorder (CHR-PS+), clinical high risk individuals who do not transition to a psychotic disorder (CHR-PS-) and healthy controls (HC) for E) Psychosis Neuroscores and developmentally-informed Neuroscores (Dev-Neuroscores) from the F) PCNtoolkit, G) BrainChart, and H) CentileBrain normative modeling platforms. I) Group differences in cortical-thickness specific Psychosis Dev-Neuroscores derived from PCNtoolkit. Group differences in MDD Dev-Neuroscores derived from PCNtoolkit for J) all measures and K) cortical thickness only. For panels A-K, asterisks indicate significant differences between groups. L) Group difference effect size comparisons for Psychosis Neuroscores and Dev-Neuroscores. Asterisks indicate significant differences between effect sizes using Steiger’s Z-tests. *=*p_FDR_*≤0.05; **=*p_FDR_*<0.01, ***=*p_FDR_*<0.001.

**Table 2.** Case-control comparison for Psychosis Neuroscores and Psychosis Dev-Neuroscores for A) HC vs CHR and B) HC vs. CHR-PS- vs. CHR-PS+.

| **A. HC vs. CHR** |  |  |  |  |  |  |  |  |  |  |  |  |  |  |  |
| **Score** | **Overall F-statistics** |  |  | **HC vs. CHR** |  |  |  |  |  |  |  |  |  |  |  |
|  | **F** | ***p*** | ***p<sub>FDR</sub>*** | **Cohen's *d*** | **95% CI** | ***p*** | ***p<sub>FDR</sub>*** |  |  |  |  |  |  |  |  |
|---|---|---|---|---|---|---|---|---|---|---|---|---|---|---|---|
| Psychosis Neuroscore | **22.2** | **2.6e-06** | **1.4e-05** | **0.16** | **0.1, 0.23** | **2.6e-06** | **1.4e-05** |  |  |  |  |  |  |  |  |
| Psychosis Dev-Neuroscore<sub>*PCNtoolkit*</sub> | **73.8** | **1.2e-17** | **9.2e-16** | **0.30** | **0.23, 0.37** | **1.2e-17** | **9.2e-16** |  |  |  |  |  |  |  |  |
| Psychosis Dev-Neuroscore<sub>*BrainChart*</sub> | **19.3** | **1.2e-05** | **4.9e-05** | **0.15** | **0.08, 0.22** | **1.2e-05** | **4.9e-05** |  |  |  |  |  |  |  |  |
| Psychosis Dev-Neuroscore<sub>*CentileBrain*</sub> | 2.6 | 0.11 | 0.17 | 0.06 | -0.01, 0.12 | 0.11 | 0.17 |  |  |  |  |  |  |  |  |
| **B. HC vs. CHR-PS- vs. CHR-PS+** |  |  |  |  |  |  |  |  |  |  |  |  |  |  |  |
| **Score** | **Overall F-statistics** |  |  | **HC vs. CHR-PS+** |  |  |  | **HC vs. CHR-PS-** |  |  |  | **CHR-PS- vs. CHR-PS+** |  |  |  |
|  | **F** | ***p*** | ***p<sub>FDR</sub>*** | **Cohen's *d*** | **95% CI** | ***p*** | ***p<sub>FDR</sub>*** | **Cohen's *d*** | **95% CI** | ***p*** | ***p<sub>FDR</sub>*** | **Cohen's *d*** | **95% CI** | ***p*** | ***p<sub>FDR</sub>*** |
| Psychosis Neuroscore | **11.1** | **1.5e-05** | **6.3e-05** | **0.22** | **0.1, 0.35** | **4.6e-04** | **1.3e-03** | **0.15** | **0.08, 0.23** | **4.3e-05** | **1.6e-04** | 0.07 | -0.05, 0.19 | 0.26 | 0.33 |
| Psychosis Dev-Neuroscore<sub>*PCNtoolkit*</sub> | **36.3** | **2.7e-16** | **1.1e-14** | **0.37** | **0.24, 0.49** | **8.9e-09** | **7.9e-08** | **0.29** | **0.22, 0.36** | **1.1e-14** | **2.5e-13** | 0.08 | -0.05, 0.2 | 0.21 | 0.29 |
| Psychosis Dev-Neuroscore<sub>*BrainChart*</sub> | **10.7** | **2.3e-05** | **9.0e-05** | **0.23** | **0.1, 0.35** | **3.7e-04** | **1.1e-03** | **0.15** | **0.07, 0.22** | **8.6e-05** | **3.1e-04** | 0.08 | -0.04, 0.2 | 0.20 | 0.28 |
| Psychosis Dev-Neuroscore<sub>*CentileBrain*</sub> | 2.1 | 0.13 | 0.20 | 0.12 | 0, 0.25 | 0.06 | 0.10 | 0.05 | -0.03, 0.12 | 0.21 | 0.29 | 0.07 | -0.05, 0.2 | 0.24 | 0.31 |

Values in bold indicate statistical significance at *p<sub>FDR</sub>* ≤ 0.05. The corresponding test statistic, 95% confidence interval (CI), and *p* value are bolded.

### CHR-PS+ and CHR-PS- have Higher Psychosis Neuroscores

In comparison to HC, both CHR-PS+ (*d*=0.22, *p_FDR_*=1.3e-03) and CHR-PS- (*d*=0.15, *p_FDR_*=1.6e-04) showed higher Psychosis Neuroscores (Table 2, Figure 2E). Psychosis Neuroscores did not differentiate CHR-PS+ from CHR-PS- (*d*=0.07, *p_FDR_*=0.33). Neuroscores based on only cortical thickness, surface area, and/or subcortical volume performed similarly (eTable 10).

### Dev-Neuroscores for Cortical Thickness Differentiate CHR-PS+ from HC and CHR-PS-

When we used developmental deviations to calculate Psychosis Neuroscores, Dev-Neuroscore*_PCNtoolkit_* and Dev-Neuroscore*_BrainChart_* were higher in CHR-PS+ and CHR-PS- vs. HC (*d*=0.15-0.37, *p_FDR_*≤1.1e-03) but did not differentiate CHR-PS+ from CHR-PS- (*d=*0.08, *p_FDR_*≥0.28, Figure 2F-G). Dev-Neuroscore*_CentileBrain_* did not differentiate groups (Table 2, Figure 2H). When we explored Dev-Neuroscores calculated using only cortical thickness, the Psychosis Dev-Neuroscore*_PCNtoolkit_* for cortical thickness was higher in CHR-PS+ vs. CHR-PS- (*d*=0.14, *p_FDR_*=0.05, Figure 2I, eTable 11), and in CHR-PS+ vs. HC (*d*=0.31, *p_FDR_*=7.0e-06). Supplemental Text and eTables 11–12 detail surface area and subcortical volume only Dev-Neuroscores.

Psychosis Dev-Neuroscore*_PCNtoolkit_* significantly outperformed Psychosis Neuroscores for CHR-PS- vs. HC (*z*=2.58, *p*_FDR_=0.01, Figure 2L); there was a trend-level finding for CHR-PS+ vs. HC (*z*=1.59, *p*_FDR_=0.10, eTable 13, Figure 2L).

Within CHR, neuroimaging scores were not significantly associated with positive or negative symptoms (eFigure 2, eTable 14).

### Psychosis Dev-Neuroscores Outperform MDD but Not Bipolar Dev-Neuroscores

Bipolar Disorder Neuroscores were significantly higher in CHR vs. HC (*d*=0.12, *p_FDR_*=1.7e-03), with a trend for higher MDD Neuroscores (*d*=0.07, *p_FDR_*=0.06, Figure 3A). Effect sizes for Psychosis Neuroscores were significantly higher than MDD Neuroscores at trend level (eTable 15). Bipolar Disorder Dev-Neuroscores from the PCNtoolkit (*d*=0.23, *p_FDR_*=1.1e-09) and BrainChart (*d*=0.11, *p_FDR_*=2.7e-03) platforms were significantly higher in CHR vs. HC (Figure 3B, eTable 16). Similarly, MDD Dev-Neuroscores from the PCNtoolkit (*d*=0.10, *p_FDR_*=9.9e-03) and BrainChart (*d*=0.08, *p_FDR_*=0.04) platforms were significantly higher in CHR vs. HC. For CHR vs. HC, the Psychosis Dev-Neuroscore*_PCNtoolkit_* outperformed MDD Dev-Neuroscore*_PCNtoolkit_* (*z*=4.05, *p*_FDR_=1.0e-04, eTable 15), but not the Bipolar Disorder Dev-Neuroscore*_PCNtoolkit_* (*z*=1.47, *p*_FDR_=0.12).

**Figure 3.**
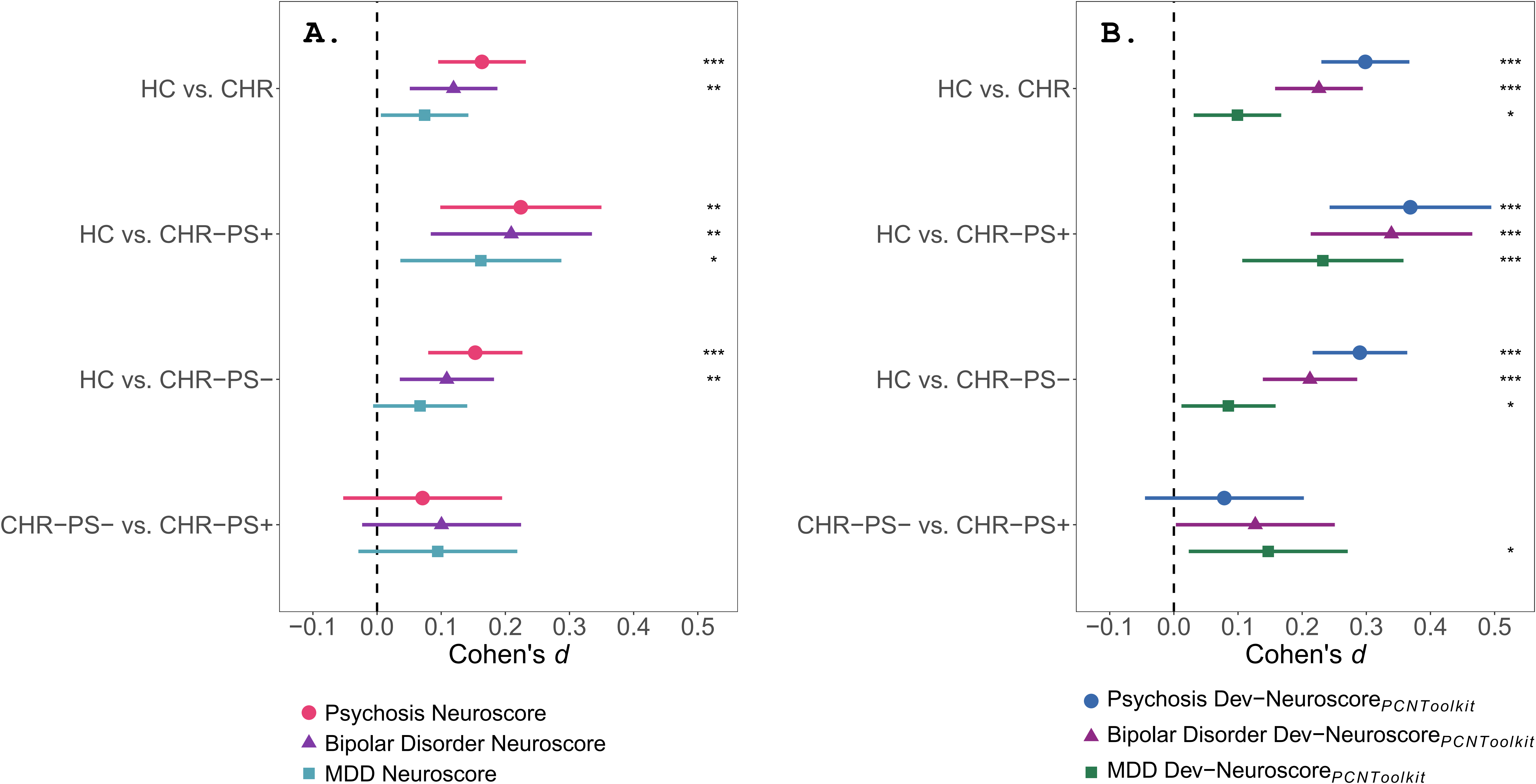
Group differences in Psychosis Neuroscores, Psychosis Dev-Neuroscores, and Neuroscores and Dev-Neuroscores for Major Depressive Disorder (MDD) and Bipolar Disorder. A. Group differences in Psychosis Neuroscores, MDD Neuroscores, and Bipolar Disorder Neuroscores. Asterisks indicate significant differences between groups. B. Group differences in Psychosis Dev-Neuroscores, MDD Dev-Neuroscores, and Bipolar Disorder Dev-Neuroscores from the PCNtoolkit normative modeling platform. Asterisks indicate significant differences between groups. Abbreviations: CHR, clinical high risk for psychosis; CHR-PS+, individuals at clinical high risk who transition to a psychotic disorder; CHR-PS-, clinical high risk individuals who do not transition to a psychotic disorder; HC, healthy controls. *=*p_FDR_*≤0.05; **=*p_FDR_*<0.01, ***=*p_FDR_*<0.001.

### Bipolar and MDD Neuroscores Do Not Differentiate CHR-PS+ From CHR-PS-

Compared to HC, Bipolar Disorder Neuroscores were higher in CHR-PS+ (*d*=0.21, *p_FDR_*=2.8e-03) and CHR-PS- (*d*=0.11, *p_FDR_*=8.3e-03, Figure 3A, eTables 17-18). Bipolar Disorder Neuroscores did not differentiate CHR-PS+ from CHR-PS- (*d*=0.10, *p_FDR_*=0.18). MDD Neuroscores were higher in CHR-PS+ vs. HC (*d*=0.16, *p_FDR_*=0.02), but did not significantly differentiate CHR-PS- from HC (*d*=0.07, *p_FDR_*=0.12) or CHR-PS+ from CHR-PS- (*d*=0.09, *p_FDR_*=0.20, Figure 3A).

### MDD Dev-Neuroscore Differences in CHR-PS+ vs. CHR-PS-

Incorporating developmental heterogeneity and calculating Dev-Neuroscores from PCNtoolkit and BrainChart platforms showed similar results for Bipolar Disorder Dev-Neuroscores (Figure 3B). Intriguingly, the MDD Dev-Neuroscore*_PCNtoolkit_* was higher in CHR-PS+ vs. HC (*d*=0.23, *p_FDR_*=8.8e-04), CHR-PS+ vs. CHR-PS- (*d*=0.15, *p_FDR_*=0.04), and CHR-PS- vs HC (*d*=0.09, *p_FDR_=*0.04). MDD Dev-Neuroscore*_PCNtoolkit_* calculated using only cortical thickness was higher in CHR-PS+ vs. CHR-PS- (*d*=0.14, *p_FDR_*=0.05; Figure 2J-K, eTable 19).

### Post-hoc Analyses Show That Transdiagnostic Dev-Neuroscores Also Discriminate CHR-PS+ from CHR-PS-

Given the unexpected finding that MDD Dev-Neuroscore*_PCNtoolkit_* differentiated CHR-PS+ and CHR-PS-, we conducted post-hoc explorations using a Transdiagnostic Dev-Neuroscore (details in Supplemental Text). Transdiagnostic Dev-Neuroscores*_PCNtoolkit_* were higher in CHR-PS+ vs. HC (*d*=0.31, *p_FDR_*=8.9e-06), CHR-PS+ vs. CHR-PS- (*d*=0.14, *p_FDR_*=0.05), and CHR-PS- vs HC (*d*=0.17, *p_FDR_*=3.0e-05, eFigure 3, eTable 20).

### Findings are Largely Robust to Possible Confounds

Antipsychotic-adjusted models yielded consistent findings (eTable 21). Jack-knife resampling confirmed significant group differences with iterative site removal (*p*_FDR_≤0.05, eTable 22). Findings remained consistent when covariation between regions was accounted for in score calculations (eTable 23), p-value thresholding was used to calculate scores (eTable 24) and when we used brain regions common to all three normative modeling platforms. Omitting ComBat-GAM adjustment prior to BrainChart and CentileBrain Dev-Neuroscore calculations yielded similar results (eTables 25-26).

## Discussion

In the largest multi-site investigation of neuroimaging summary scores in CHR to date (>3,500 participants), we found that the Psychosis Neuroscore, which aggregates brain-wide neuroanatomical vulnerability for psychosis, was significantly higher in CHR vs. HC, indicating CHR exhibit greater cumulative neuroanatomical alterations in psychosis-relevant regions. Incorporating developmental variation with the PCNtoolkit normative modeling platform nearly doubled the group difference effect size, with PCNtoolkit-derived MDD and Transdiagnostic Dev-Neuroscores further differentiating CHR-PS+ from CHR-PS-. These findings demonstrate that neuroimaging summary scores capture subtle, distributed brain alterations in CHR and that incorporating developmental variation further magnifies group differences. Furthermore, these findings suggest that, within CHR, psychosis liability may be best reflected by both transdiagnostic neurodevelopmental variation and psychosis-specific alterations, findings consistent with transdiagnostic models of clinical staging of neurodevelopmental psychiatric disorders^64^.

Elevated Psychosis Neuroscores in CHR extend findings in adults with psychosis^30^, suggesting that the distributed neuroanatomical profile captured by this score is detectable before psychosis onset. Previous work likewise finds that neuroimaging summary scores differentiate adolescents with elevated polygenic risk scores^32^, those with a family history of psychosis^65^, and predict psychotic-like experience trajectories in adolescents^66^. Together, these findings provide evidence that Psychosis Neuroscores capture neuroanatomical patterns across multiple stages of psychosis liability.

Incorporating normative modeling to estimate individual deviations in brain structure and integrating those deviations into Neuroscore calculations (i.e., Dev-Neuroscores) significantly increased case-control differences, with significantly larger effects for PCNtoolkit Dev-Neuroscores. This improvement aligns with evidence that CHR show greater age-associated brain structural alterations^18,67^ and are more likely to exhibit infranormal regional brain measures^24^ compared to typically developing counterparts. Findings are also consistent with evidence linking developmental deviations to psychopathology in youth. In the Philadelphia Neurodevelopmental Cohort, greater negative deviations from normative cognitive trajectories were associated with higher positive psychosis symptoms^68,69^ and cortical volume deviations predicted overall psychopathology and psychosis symptoms better than original measures^70^. Likewise, incorporating developmental deviations into resting state fMRI strengthened links between aberrant connectivity and clinical symptomatology^71,72^. Thus, accounting for age-related deviations from typical development captures clinically relevant heterogeneity and may yield more sensitive markers of psychopathology risk than original measures.

Group discrimination performance varied across Dev-Neuroscores calculated from normative modeling platforms. The Dev-Neuroscore*_PCNtoolkit_* consistently outperformed the original Psychosis Neuroscore. The Dev-Neuroscore*_BrainChart_* generally yielded similar group difference effect sizes to the original Psychosis Neuroscore, while Dev-Neuroscore*_CentileBrain_* often failed to differentiate groups. Improvements primarily reflected larger mean differences between groups (eTable 4). Regional scores correlated strongly across platforms (*r*=0.61-0.99), but Neuroscore correlations were weaker (*r*=0.25-0.89), suggesting that small regional differences may compound in whole-brain summary scores. Despite some sample overlap (eFigure 4), reference sizes differed, as did modeling methods. Platforms further differed in covariates included in models (global measures in CentileBrain). Model types and parameterization likely influence performance^45^; thus, specific algorithms may be better suited to particular samples, brain measures, and research questions.

Scanner protocol effects may also explain performance variability. PCNtoolkit’s intermediate calibration approach for applying pre-trained models to new sites^35^ could have contributed to its superior performance, as our study included 50+ scanner protocols. Like prior work^34,45^, we conducted site harmonization using ComBat-GAM^53^ prior to estimating deviations for CentileBrain and BrainChart platforms. Although ComBat may remove meaningful scanner-correlated variation^73,74^, results were largely unchanged when ComBat harmonization was omitted (eTables 25-26), indicating performance differences were not driven solely by harmonization.

We also examined how the neuroanatomical pattern captured by the Psychosis Neuroscore was shared with other psychiatric disorders with a similar age of onset. As in adult psychosis^30^, CHR individuals exhibited higher Bipolar Disorder Neuroscores and a trend for higher MDD Neuroscores, highlighting the overlap between neuroanatomical profiles associated with these disorders. Unlike our findings in adults, CHR vs. HC group discrimination was significantly better with the Psychosis Neuroscore and Dev-Neuroscore than corresponding MDD scores. Thus, Psychosis Neuroscores may have some specificity at younger ages, consistent with our recent ABCD findings^66^.

Developmentally-informed MDD scores differentiated CHR-PS+ from CHR-PS-, with Transdiagnostic Dev-Neuroscores performed similarly. Thus, both psychosis-specific and broader transdiagnostic neurobiological alterations may predict psychosis transition. A recent study found that CHR individuals with a MDD diagnosis were more likely to transition to a psychosis^75^. Others have reported increased depressive symptoms in CHR who develop psychosis^76^. Anxiety and/or depression also frequently precedes psychosis onset^77,78^. Alternatively, weaker performance of psychosis-specific scores could be due to measurement error, sample variation, or limited statistical power. Like prior work^19,24^, Psychosis Neuroscores and Dev-Neuroscores were not associated with positive or negative symptom severity within CHR. Thus, in CHR, summary scores appear to index trait-like liability rather than current symptom state.

Limitations should be considered. CHR status is associated with multiple outcomes^79,80^ and we focused only on a subsequent diagnosis of psychosis. Other outcomes - long-term functioning and symptom persistence - are important, and our working group is actively harmonizing these data. Neuroscore calculation could be further improved by using voxel-wise approaches, multimodal neuroimaging^81,82^ or alternative effect size aggregation approaches (e.g., Bayesian methods or regularized regression^83–85^). Normative modeling is an active research area, and non-Gaussian distribution models^86,87^ may further improve Neuroscore performance. Consistent with previous work^85^, accounting for regional covariation did not substantially change Neuroscore performance. However, future work could further leverage interregional covariation to optimize score performance. Individual-level risk prediction using Neuroscores will require prospective analyses and integration with other established risk factors^88–90^. For example, we found that Psychosis Neuroscores had comparable and unique associations with established risk factors in predicting psychotic-like experiences^66^. These steps will clarify the utility of Neuroscores for individual prediction.

In summary, we found that Psychosis Neuroscores were significantly higher in CHR vs. controls. Incorporating neurodevelopmental heterogeneity into the Psychosis Neuroscore further enhanced this differentiation. Findings demonstrate the importance of incorporating developmental variability in estimating psychosis risk, incrementally improving our ability to identify brain-based risk markers for psychosis.

## Online-Only Supplement

## eMethods

### Dev-Neuroscore Calculation

PCNtoolkit normative models were created using Bayesian Linear Regression (with a non-linear b-spline basis function) on samples of 46,000-57,000 participants^1^. BrainChart references were trained on >123,000 participants and used the Generalized Additive Models for Location, Space, and Scale, which flexibly models the full conditional probability distribution and accommodates a wide range of distributions^2^. CentileBrain models used a reference sample of 37,000 participants and applied Multivariate Fractional Polynomial Regressions, which tests a range of possible shapes to estimate optimal model fit parameters, to create normative curves^3^.

### Transdiagnostic Neuroscore and Dev-Neuroscore Calculation

To calculate a transdiagnostic Neuroscore, we leveraged existing work from an ENIGMA Consortium study reporting transdiagnostic brain structural effects^4^. Here, the authors first identified a first principal component (PC1) associated with normative development and linked to lower cortical thickness in multiple psychiatric disorders^4^. We chose this study to create the Transdiagnostic Neuroscore because of the combined emphasis on development and multiple psychiatric disorders. We weighted each regional z-score value by the respective PC1 loading and then summed the values, analogous to the disorder-specific approach. With the Transdiagnostic Dev-Neuroscore Calculation, we followed a similar approach to what was used with the disorder-specific calculations (e.g., extracting individual deviations from the PCNtoolkit for each individual for each regional value) but using loadings from PC1 instead of the group-difference effect sizes as weights.

### Adjustment for Covariation Between Brain Regions

Because brain region measurements covary, there is a possibility that Neuroscore and Dev-Neuroscore calculation could be influenced by this regional covariation. To account for this covariation, we estimated a shrinkage correlation matrix across brain regions in healthy controls with the cor.shrink() function in the R package *corpcor*. We then multiplied the shrinkage-adjusted correlation matrix by the regional effect sizes from the ENIGMA Schizophrenia studies. For each region, the resulting value was the weighted sum of its correlations with all regions. We then used the adjusted effect sizes to weight brain regions in subsequent Neuroscore and Dev-Neuroscore calculations.

---

**eTable 1.** Inclusion and exclusion participant criteria per site.

| **Full Site Name** | **Abbreviated Site/ Study Name** | **All Subjects Major Inclusion Criteria** | **CHR Inclusion Criteria** | **HC Inclusion Criteria** |
|---|---|---|---|---|
| Vrije Universiteit Amsterdam, The Netherlands | Amsterdam | • 16-31 years old<br>• No spasticity<br>• Sufficient command of the Dutch language<br>• IQ ≥80<br>• No diagnosis of autism spectrum disorder | • Met CHR inclusion criteria via CAARMS<br>• Within 1 year of CHR assessment<br>• No primary diagnosis of mood disorder<br>• SOFAS score <55 | • No family history of psychiatric disorders |
| Hospital Sant Joan de Déu Barcelona, Barcelona, Spain | Barcelona-HSJD | • 10-17 years old<br>• No lifetime neurological disorder or traumatic brain injury diagnosis<br>• Fluent in Spanish or Catalan<br>• IQ >70 | • Met CHR inclusion criteria via SIPS<br>• Some participants were also considered "Genetic Risk and Deterioration Syndrome" if they had an affected second-degree relative<sup>5</sup><br>• Some participants also met criteria for Attenuated Negative Symptom Psychosis-Risk Syndrome<sup>6</sup><br>• No autism spectrum disorder | • No current psychiatric disorder diagnosis<br>• No current psychotropic medication use<br>• No lifetime psychotic disorder diagnosis<br>• No first- or second-degree relative with psychotic disorder diagnosis |
| University Hospital of Child and Adolescent Psychiatry and Psychotherapy, University of Bern, Switzerland | Bern | • 8-40 years old<br>• No current neurological disorder diagnosis<br>• Fluent in German, French or English<br>• IQ >70 (via clinical impression) | • Met CHR inclusion criteria via SIPS<br>• Some participants also met criteria for basic symptom CHR via the SPI-A<sup>7</sup> | • No lifetime psychotic disorder diagnosis |
| New York State Psychiatric Institute, Columbia University, USA | Columbia1 | • 15-35 years old<br>• No major medical or neurological disorder diagnosis<br>• IQ >70<br>• No lifetime substance use disorder<br>• No lifetime history of traumatic head injury<br>• No imminent risk of harm to self or others | • Met CHR inclusion criteria via SIPS | • No SCID Axis I and/or Axis II Cluster C disorder diagnosis<br>• Not adopted |
| New York State Psychiatric Institute, Columbia University, USA | Columbia2 | • 18-30 years old<br>• No lifetime major medical or neurological disorders<br>• IQ >70 | • Met CHR inclusion criteria via SIPS | • No lifetime DSM-IV psychiatric disorder diagnosis |
| Mental Health Center Copenhagen and CINS, Mental Health Center Glostrup, University of Copenhagen, Denmark | Copenhagen_1 | • 18-40 years old<br>• No organic brain disorder diagnosis (e.g., epilepsy, inflammatory brain disease)<br>• Fluent in Danish<br>• IQ >70<br>• Not currently pregnant | • Met CHR inclusion criteria via CAARMS<br>• No psychiatric symptoms that could be explained by a physical illness with psychotropic effect (e.g. delirium) or acute intoxication (e.g. cannabis use)<br>• No diagnosis of a serious developmental disorder (e.g. Asperger's syndrome)<br>• Lifetime neuroleptic exposure equivalent is less than total lifetime haloperidol dose of >50 mg<br>• No current mood stabilizer use or recreational use of ketamine | • No lifetime DSM-IV psychiatric disorder diagnosis |
| Mental Health Center Copenhagen and CINS, Mental Health Center Glostrup, University of Copenhagen, Denmark | Copenhagen_2 | • 18-40 years old<br>• No organic brain disorder diagnosis (e.g., epilepsy, inflammatory brain disease)<br>• Fluent in Danish<br>• IQ >70<br>• Not currently pregnant | • Met CHR inclusion criteria via CAARMS<br>• No psychiatric symptoms that could be explained by a physical illness with psychotropic effect (e.g. delirium) or acute intoxication (e.g. cannabis use)<br>• No diagnosis of a serious developmental disorder (e.g. Asperger's syndrome)<br>• Not currently receiving methylphenidate | • No lifetime DSM-IV psychiatric disorder diagnosis |
| Central South University, China | CSU | • 13-30 years old<br>• No lifetime neurological disease or organic brain abnormalities (examined by neuroradiologist blinded to group allocation)<br>• Fluent in Chinese<br>• IQ >70<br>• Not currently pregnant<br>• No lifetime drug or alcohol dependence | • Met CHR inclusion criteria via SIPS<br>• No lifetime psychotropic medication use |  |
| Douglas Mental Health University Institute, McGill University, Montreal, Canada | Douglas_McGill | • Aged 14-35<br>• IQ > 70<br>• No history of brain trauma<br>• No active substance dependence<br>• No MRI contraindications (claustrophobia, pregnancy, metal, movement disorders) | • Met CHR inclusion criteria via SIPS | • No history of cognitive/learning deficits<br>• No history of brain damage or concussion<br>• No lifetime DSM diagnosis<br>• No history of substance abuse or drug addiction<br>• No recent drug use<br>• No family history of psychosis |
| Institute of Neuroscience and Psychology, University of Glasgow, Scotland | Glasgow | • 16-35 years old<br>• No organic cause for presentation<br>• Fluent in English<br>• IQ >70 | • Met CHR inclusion criteria via CAARMS<br>• Some participants also met criteria for basic symptom CHR via the SPI-A<sup>7</sup> | • No current psychiatric disorder diagnosis<br>• No current substance abuse<br>• No first-degree relative with a psychotic disorder diagnosis |
| August Pi i Sunyer Biomedical Research Institute, Barcelona, Spain | IDIBAPS | • 10-17 years old<br>• No lifetime neurological disorder or traumatic brain injury diagnosis<br>• Fluent in Spanish or Catalan<br>• IQ >70 | • Met CHR inclusion criteria via SIPS<br>• Some participants were also considered "Genetic Risk and Deterioration Syndrome" if they had an affected second-degree relative<sup>5</sup><br>• Some participants also met criteria for Attenuated Negative Symptom Psychosis-Risk Syndrome<sup>6</sup><br>• No autism spectrum disorder | • No current psychiatric disorder diagnosis<br>• No current psychotropic medication use<br>• No lifetime psychotic disorder diagnosis<br>• No first- or second-degree relative with psychotic disorder diagnosis |
| Icahn School of Medicine at Mount Sinai, USA | ISMMS | • 15-35 years old<br>• No major medical or neurological disorder diagnosis<br>• No lifetime traumatic head injury<br>• Fluent in English<br>• IQ >70<br>• No MRI contraindications<br>• No lifetime substance use disorder<br>• No imminent risk of harm to self or others | • Met CHR inclusion criteria via SIPS | • No SCID Axis I diagnosis, Axis II Cluster C disorder<br>• Not adopted |
| Institute of Psychiatry, Psychology & Neuroscience, King's College London, UK | KCL01_1 | • 18-35 years old<br>• Male<br>• No lifetime neurological disorder diagnosis<br>• IQ >70<br>• No contraindications to intranasal oxytocin or placebo<br>• No acute intoxication on day of scanning<br>• No exposure to antipsychotics | • Met CHR inclusion criteria via CAARMS<br>• No current substance use disorder |  |
| Institute of Psychiatry, Psychology & Neuroscience, King's College London, UK | KCL01_2 | • 18-35 years old<br>• No lifetime neurological disorder diagnosis<br>• Fluent in English<br>• IQ within normal range<br>• No drug or alcohol dependence, as specified in DSM-IV<br>• No recreational drug use in past two weeks | • Met CHR inclusion criteria via CAARMS | • No lifetime psychiatric disorder diagnosis<br>• No current psychotropic medication use |
| Maastricht University, The Netherlands | Maastricht | • 12-55 years old<br>• No lifetime neurological disorder diagnosis<br>• Fluent in Dutch<br>• IQ >70 | • Met CHR inclusion criteria via SIPS<br>• No lifetime psychotic disorder for more than one week, based on DSM-IV criteria<br>• Clear evidence that the psychosis-risk syndrome is NOT due to a (non-schizophrenia-spectrum) psychiatric disorder | • No DSM-IV psychiatric disorder diagnosis (lifetime)<br>• No psychotropic medication prescription (lifetime)<br>• No first- or second-degree relative with a psychotic disorder diagnosis |
| University of Melbourne, Australia | Melbourne | • 14-30 years old<br>• No history of substantial head injury, seizures, neurologic diseases, impaired thyroid function, corticosteroid use<br>• Fluent in English<br>• No alcohol or substance abuse or dependence | • Met CHR inclusion criteria via CAARMS<br>• Absence of known organic cause for presentation<br>• Lifetime neuroleptic exposure is less than total lifetime haloperidol use of >15mg | • No lifetime psychiatric disorder diagnosis<br>• No family history of psychotic illness |
| Instituto Nacional de Neurología y Neurocirugía, Mexico City, Mexico | Mexico City | • 13-34 years old<br>• No lifetime neurological disorder or traumatic brain injury diagnosis | • Met CHR inclusion criteria via SIPS<br>• No other major psychiatric disorder diagnosis | • No lifetime psychotic disorder diagnosis<br>• No lifetime psychiatric disorder diagnosis<br>• No first- or second-degree relative with psychotic disorder diagnosis |
| Maryland Psychiatric Research Center, University of Maryland School of Medicine, USA | MPRC | • 15-35 years old<br>• No major medical or neurological disorder diagnosis<br>• No lifetime traumatic head injury<br>• Fluent in English<br>• IQ >70<br>• No MRI contraindications<br>• No lifetime substance use disorder<br>• No imminent risk of harm to self or others | • Met CHR inclusion criteria via SIPS | • No lifetime psychiatric disorder diagnosis |
| North American Prodrome Longitudinal Study (NAPLS 3) | NAPLS3 | • 12-30 years old<br>• No lifetime Axis I psychotic disorder diagnosis<br>• IQ ≥70<br>• No history of a central nervous system disorder | • Met CHR inclusion criteria via the Criteria of Psychosis-Risk Syndromes (COPS), which is based on the SIPS<br>• Psychosis-risk symptoms are not caused by an Axis I disorder | • No lifetime psychosis-risk syndrome, psychotic disorder, or Cluster A personality disorder diagnosis<br>• No first-degree relative with a psychotic disorder diagnosis or a psychiatric disorder with psychotic symptoms<br>• No current psychotropic medication use |
| University of Newcastle, Australia | Newcastle | • 13-25 years old<br>• No antipsychotic pharmacotherapy<br>• IQ ≥70<br>• No lifetime drug abuse or dependence diagnosis<br>• No head injury with loss of consciousness (>15 mins)<br>• No organic brain impairment<br>• No hearing impairment (>20dB SPL)<br>• No history of nasal trauma | • Met CHR inclusion criteria via CAARMS<br>• Drop of 30% in Global Assessment of Functioning (GAF; past 12 months) | • No DSM-IV psychiatric disorder diagnosis<br>• No lifetime treatment for depression or anxiety<br>• Does not meet criteria for the CAARMS psychosis risk syndrome<br>• No first-degree family member with schizophrenia |
| University of Pittsburgh, USA | Pitt | • 12-40 years old<br>• No lifetime neurological disorder diagnosis<br>• Fluent in English<br>• IQ >80 | • Met CHR inclusion criteria via SIPS<br>• Clear evidence that the psychosis-risk syndrome is NOT due to a (non-schizophrenia-spectrum) psychiatric disorder | • No lifetime DSM-IV disorder diagnosis<br>• No lifetime psychotropic medication exposure<br>• No lifetime psychosis risk syndrome (SIPS criteria)<br>• No first-degree relative with a psychotic disorder diagnosis |
| University Hospital of Lübeck, Germany | SCOREBasel | • >18 years old<br>• Fluent in German<br>• IQ ≥70<br>• No prior psychotic episodes treated with antipsychotics for longer than 3 weeks<br>• No clear diagnosis of brain disorder or substance dependency (other than cannabis dependence), or secondary psychotic symptoms within a depressive episode, bipolar disorder or borderline personality disorder | • Presence of attenuated psychotic symptoms, brief limited intermittent psychotic symptoms, or having a first- or second-degree relative with a psychotic disorder and at least 2 additional risk factors for psychosis | • No current psychiatric disorder<br>• No history of psychiatric illness, head trauma, neurological illness, serious medical or surgical illness, or substance dependency (except for cannabis and nicotine)<br>• No family history of any psychiatric disorder as assessed by an experienced psychiatrist in a detailed clinical interview |
| Institute of Mental Health, Singapore and National University of Singapore, Singapore | Singapore | • 14-29 years old<br>• No lifetime neurological disorder diagnosis<br>• Fluent in English<br>• No history of intellectual disability<br>• No lifetime history of illicit substance use | • Met CHR inclusion Criteria via CAARMS<br>• No current antipsychotic or mood stabilizer use<br>• No medical cause associated with psychotic symptoms | • No lifetime psychiatric disorder diagnosis<br>• No first-degree relative with a psychotic disorder diagnosis |
| Seoul National University, South Korea | SNUH | • 15-34 years old<br>• Female or male<br>• No lifetime neurological disorder diagnosis or traumatic brain injury<br>• Fluent in Korean<br>• IQ >70<br>• No MRI contraindications | • Met CHR inclusion criteria via SIPS | • No lifetime psychiatric disorder diagnosis, including psychotic disorder diagnosis<br>• No current psychotropic medication prescription<br>• No first- or second-degree relative with a psychotic disorder diagnosis<br>• No lifetime neurological disorder diagnosis |
| Stavanger University Hospital, Norway | Stavanger | • 13-65 years old<br>• Female or male<br>• No known neurological or endocrine disorders related to CHR symptoms<br>• Able to speak Scandinavian language<br>• IQ >70<br>• No MRI contraindications | • Met CHR inclusion criteria via CAARMS<br>• Symptoms not better accounted for by major Axis I, Axis II, or substance use disorder<br>• No current antipsychotic medication use<br>• Not more than 4 weeks lifetime antipsychotic medication use | • No lifetime psychiatric disorder diagnosis<br>• No lifetime psychotropic medication exposure<br>• No lifetime psychosis risk syndrome (CAARMS criteria)<br>• No first-degree relatives with a psychotic disorder diagnosis<br>• No current substance use disorder |
| Department of Neuropsychiatry, Toho University School of Medicine, Japan | Toho | • 16-35 years old<br>• No lifetime neurological disorder diagnosis<br>• Fluent in Japanese<br>• IQ >70<br>• No MRI contraindications | • Met CHR inclusion criteria via SIPS | • No lifetime psychiatric disorder diagnosis<br>• No psychotropic medication exposure |
| Department of Neuropsychiatry, Graduate School of Medicine, The University of Tokyo | Tokyo | • 15-30 years old<br>• No neurological disorder diagnosis or traumatic brain injury with known cognitive consequences and/or loss of consciousness >5 mins<br>• Fluent in Japanese<br>• IQ ≥70<br>• No substance use disorder or substance abuse<br>• No history of electroconvulsive therapy | • Met CHR inclusion criteria via SIPS | • No psychiatric condition (SCID-NP criteria)<br>• No psychotropic medication use<br>• No first-degree relatives with a psychotic disorder diagnosis |
| Centre for Addiction and Mental Health, University of Toronto, Canada | Toronto | • 18-40 years old<br>• No current neurological disorder diagnosis<br>• Fluent in English or French<br>• IQ >70 (via clinical impression)<br>• Not currently pregnant<br>• No current drug or alcohol abuse<br>• No lifetime history of severe head trauma | • Met CHR inclusion criteria via SIPS | • No lifetime psychiatric disorder diagnosis<br>• No psychotropic medication prescription<br>• No relatives with a psychiatric disorder diagnosis |
| University of Toyama Graduate School of Medicine and Pharmaceutical Sciences, Japan | Toyama | • 12-42 years old<br>• No lifetime neurological disorder diagnosis<br>• Fluent in Japanese<br>• No MRI contraindications | • Met CHR inclusion criteria via CAARMS | • No lifetime psychiatric disorder diagnosis<br>• No lifetime psychotropic medication exposure<br>• No first-degree relative with a psychiatric disorder diagnosis<br>• Physically healthy at time of MRI scanning<br>• No history of severe obstetric complications, serious head trauma, serious medical disease (e.g. neurological illness, thyroid dysfunction, diabetes, and hypertension), steroid use, or substance abuse |
| University of California, San Francisco, USA | UCSF | • 11-30 years old<br>• No lifetime neurological disorder diagnosis<br>• Fluent in English<br>• No MRI contraindications<br>• No substance dependence (past 12 months, excluding nicotine)<br>• No head injury<br>• Good physical health | • Met CHR inclusion criteria via SIPS | • No lifetime DSM-IV Axis I disorder diagnosis<br>• No first-degree relatives with a psychotic disorder diagnosis |
| Psychiatric Hospital, University of Zurich, Switzerland | Zurich01 | • 13-36 years old<br>• No neurological disorder diagnosis<br>• No organic brain abnormalities (confirmed by neuroradiologist blinded to group allocation)<br>• Fluent in German<br>• IQ ≥80<br>• No pregnancy<br>• No drug or alcohol dependence | • Met CHR inclusion criteria via SIPS<br>• No other psychiatric disorder diagnosis | • No lifetime psychiatric diagnosis via DSM-IV<br>• No psychotropic medication use<br>• No first-degree relatives with a psychotic disorder diagnosis |

Unavailable information left blank. CHR, Clinical High Risk for psychosis; SIPS, Structured Interview for Prodromal Syndromes/Structured Interview for Psychosis-Risk Syndromes; CAARMS, Comprehensive Assessment of At-Risk Mental States; SOFAS, Social and Occupational Functioning Assessment Scale; DSM, Diagnostic and Statistical Manual of Mental Disorders; SCID, Structured Clinical Interview for DSM disorders; SCID-NP, Structured Clinical Interview for DSM disorders (Non-Patient edition); SPI-A, Schizophrenia Proneness Instrument, Adult version.

**eTable 2.** Scanner and acquisition parameters by site.

| **Site** | **Scanner Manufacturer** | **Scanner Model** | **Tesla Strength** | **Repetition Time (ms)** | **Echo Time (ms)** | **Flip Angle** | **Voxel Size (mm)** | **Freesurfer version** | **N HC** | **N CHR** |
|---|---|---|---|---|---|---|---|---|---|---|
| Amsterdam | Phillips | Image MR Series | 3.0 | 8280.0 | 3.8 | • | • | 6.0.0 | 23 | 16 |
| Barcelona-HSJD | GE | Signa HD | 1.5 | 9.5 | 3.9 | 8.0° | 0.94x0.94x1.20 | 6.0.0 | 6 | 22 |
|  | GE | Signa HDxt Optima Edition | 1.5 | 9.5 | 3.9 | 8.0° | 0.94x0.94x1.20 | 6.0.0 | 38 | 33 |
| Bern | Siemens | Magnetom Verio | 3.0 | 7920.0 | 2.48 | 16.0° | 1.00x1.00x1.00 | 6.0.0 | 17 | 43 |
| Columbia1 | GE | Discovery MR750 | 3.0 | 7840.0 | 3.1 | 12.0° | 0.80x0.80x0.80 | 6.0.0 | 9 | 17 |
| Columbia2 | GE | Discovery MR750 | 3.0 | 7900.0 | 3.1 | 12.0° | 0.80x0.80x0.80 | 6.0.0 | 15 | 19 |
| Copenhagen | Philips | Achieva | 3.0 | 10.028 | 4.6 | 8.0° | 0.75x0.75x0.80 | 6.0.0 | 0 | 52 |
|  | Philips | Achieva | 3.0 | 10.01 | 4.6 | 8.0° | 0.75x0.75x0.80 | 6.0.0 | 59 | 111 |
| CSU | Siemens | Skyra | 3.0 | 2530.0 | 2.33 | 7.0° | 1.00x1.00x1.00 | 6.0.0 | 59 | 52 |
| Douglas_McGill | Siemens | Prisma Fit | 3.0 | 2300.0 | 2.01 | 9.0° | 1.00x1.00x1.00 | 7.1.0 | 36 | 39 |
| Glasgow | Siemens | Tim Trio | 3.0 | 2250.0 | 2.6 | 9.0° | 1.00x1.00x1.00 | 6.0.0 | 46 | 80 |
| IDIBAPS | Siemens | Tim Trio | 3.0 | 2300.0 | 3.01 | 9.0° | 0.94x0.94x1.00 | 6.0.0 | 39 | 51 |
|  | Siemens | Prisma Fit | 3.0 | 2300.0 | 3.01 | 9.0° | 0.94x0.94x1.00 | 6.0.0 | 15 | 15 |
|  | Siemens | Prisma Fit | 3.0 | 2300.0 | 2.98 | 9.0° | 1.00x1.00x1.20 | 6.0.0 | 0 | 8 |
| ISMMS | Siemens | Skyra | 3.0 | 2400.0 | 2.07 | 8.0° | 0.80x0.80x0.80 | 6.0.0 | 12 | 25 |
| KCL01 | GE | Electric Discovery MR750 | 3.0 | 7.31 | 3.02 | 11.0° | 1.10x1.10x1.20 | 6.0.0 | 29 | 81 |
| Maastricht | Philips | Intera | 3.0 | 2250.0 | 4.6 | 8.0° | 1.17×1.17×1.20 | 6.0.0 | 33 | 48 |
|  | Philips | Achieva | 3.0 | 2250.0 | 4.6 | 8.0° | 1.20x0.80x0.80 | 6.0.0 | 5 | 0 |
| Melbourne | Siemens | Tim Trio | 3.0 | 1900.0 | 2.15 | 90.0° | 0.50x0.50x1.00 | 6.0.0 | 11 | 18 |
|  | Siemens | Tim Trio | 3.0 | 2300.0 | 2.98 | 9.0° | 1.00x1.00x1.20 | 6.0.0 | 20 | 0 |
|  | GE | Signa | 1.5 | 14.3 | 3.3 | 30.0° | 0.94x0.94x1.50 | 6.0.0 | 61 | 54 |
|  | GE | LX Horizon | 3.0 | 36.0 | 9.0 | 30.0° | 0.49x0.49x2.00 | 6.0.0 | 0 | 90 |
|  | GE | LX Horizon | 3.0 | 36.0 | 9.0 | 30.0° | 0.49x0.49x2.00 | 6.0.0 | 0 | 83 |
|  | GE | LX Horizon | 3.0 | 36.0 | 9.0 | 30.0° | 0.49x0.49x2.00 | 6.0.0 | 0 | 4 |
| Mexico City | GE | Signa HDx | 3.0 | 1340.0 | 5.7 | 20.0° | 1.20x1.20x1.20 | 6.0.0 | 38 | 33 |
| MPRC | Siemens | Tim Trio | 3.0 | 2400.0 | 2.2 | 8.0° | 0.80x0.80x0.80 | 6.0.0 | 19 | 11 |
|  | Siemens | Prisma Fit | 3.0 | 2400.0 | 2.2 | 8.0° | 0.80x0.80x0.80 | 6.0.0 | 1 | 20 |
| NAPLS3 | Siemens | Prisma Fit | 3.0 | 2400.0 | 1.96 | 8.0° | 1.00x1.00x1.00 | 6.0.1 | 9 | 59 |
|  | Siemens | Tim Trio | 3.0 | 2400.0 | 1.9 | 8.0° | 1.00x1.00x1.00 | 6.0.1 | 11 | 63 |
|  | Siemens | Tim Trio | 3.0 | 2400.0 | 1.9 | 8.0° | 1.00x1.00x1.00 | 6.0.1 | 7 | 32 |
|  | Siemens | Prisma Fit | 3.0 | 2400.0 | 1.96 | 8.0° | 1.00x1.00x1.00 | 6.0.1 | 7 | 39 |
|  | Siemens | Prisma Fit | 3.0 | 2400.0 | 1.96 | 8.0° | 1.00x1.00x1.00 | 6.0.1 | 8 | 46 |
|  | GE | Discovery MR750 | 3.0 | 4.004 | 1.332 | 11.0° | 1.00x1.00x1.00 | 6.0.1 | 11 | 48 |
|  | GE | Discovery MR750 | 3.0 | 4.644 | 2.004 | 11.0° | 1.00x1.00x1.00 | 6.0.1 | 10 | 66 |
|  | Siemens | Tim Trio | 3.0 | 2400.0 | 1.9 | 8.0° | 1.00x1.00x1.00 | 6.0.1 | 8 | 68 |
| Newcastle | Siemens | Avanto | 1.5 | 1980.0 | 4.3 | 15.0° | 0.98x0.98x1.00 | 6.0.0 | 13 | 45 |
|  | Siemens | Avanto | 1.5 | 1980.0 | 4.3 | 15.0° | 0.98x0.98x1.00 | 6.0.0 | 4 | 0 |
| Pitt | Siemens | Prisma Fit | 3.0 | 2400.0 | 2.2 | 8.0° | 0.80x0.80x0.80 | 6.0.0 | 65 | 26 |
| SCOREBasel | Philips | Achieva | 3.0 | 1900.0 | 2.98 | 8.0° | 1.00x1.00x1.00 | 6.0.0 | 55 | 69 |
| Singapore | Siemens | Tim Trio | 3.0 | 2300.0 | 3.0 | 9.0° | 1.00x1.00x1.00 | 6.0.0 | 53 | 100 |
| SNUH | Siemens | Tim Trio | 3.0 | 1670.0 | 1.89 | 9.0° | 1.00x0.98x0.98 | 6.0.0 | 74 | 74 |
| Stavanger | GE | 450 Discovery | 1.5 | 7.9 | 3.1 | 12.0° | • | 5.3 | 33 | 37 |
| Toho | Toshiba | EXCELART Vantage | 1.5 | 24.4 | 5.5 | 35.0° | 0.98×0.98×1.00 | 5.2 | 16 | 40 |
| Tokyo | GE | Signa HDx | 3.0 | 6.8 | 1.94 | 20.0° | 1.00x1.00x1.00 | 6.0.0 | 21 | 29 |
|  | GE | Discovery MR750W | 3.0 | 8.46 | 3.25 | 20.0° | 1.00x1.00x1.00 | 6.0.0 | 4 | 10 |
| Toronto | GE | Discovery MR750 | 3.0 | 6736.0 | 2.99 | 8.0° | 0.90x0.90x0.90 | 6.0.0 | 39 | 27 |
| Toyama | Siemens | Magnetom Vision | 1.5 | 2400.0 | 5.0 | 40.0° | 1.00x1.00x1.00 | 6.0.0 | 52 | 22 |
|  | Siemens | Magnetom Verio | 3.0 | 2300.0 | 2.9 | 9.0° | 1.00x1.00x1.20 | 6.0.0 | 89 | 57 |
| UCSF | Siemens | Tim Trio | 3.0 | 2300.0 | 2.95 | 9.0° | 1.00x1.00x1.20 | 5.1 | 103 | 71 |
| Zurich01 | Phillips | Achieva TX | 3.0 | 8.3 | 3.8 | 8.0° | 1.00x1.00x1.00 | 6.0.0 | 5 | 26 |
|  | Phillips | Achieva TX | 3.0 | 8.3 | 3.8 | 8.0° | 1.00x1.00x1.00 | 6.0.0 | 38 | 36 |

Dot (“•”) indicates this information was unavailable.

**eTable 3.**
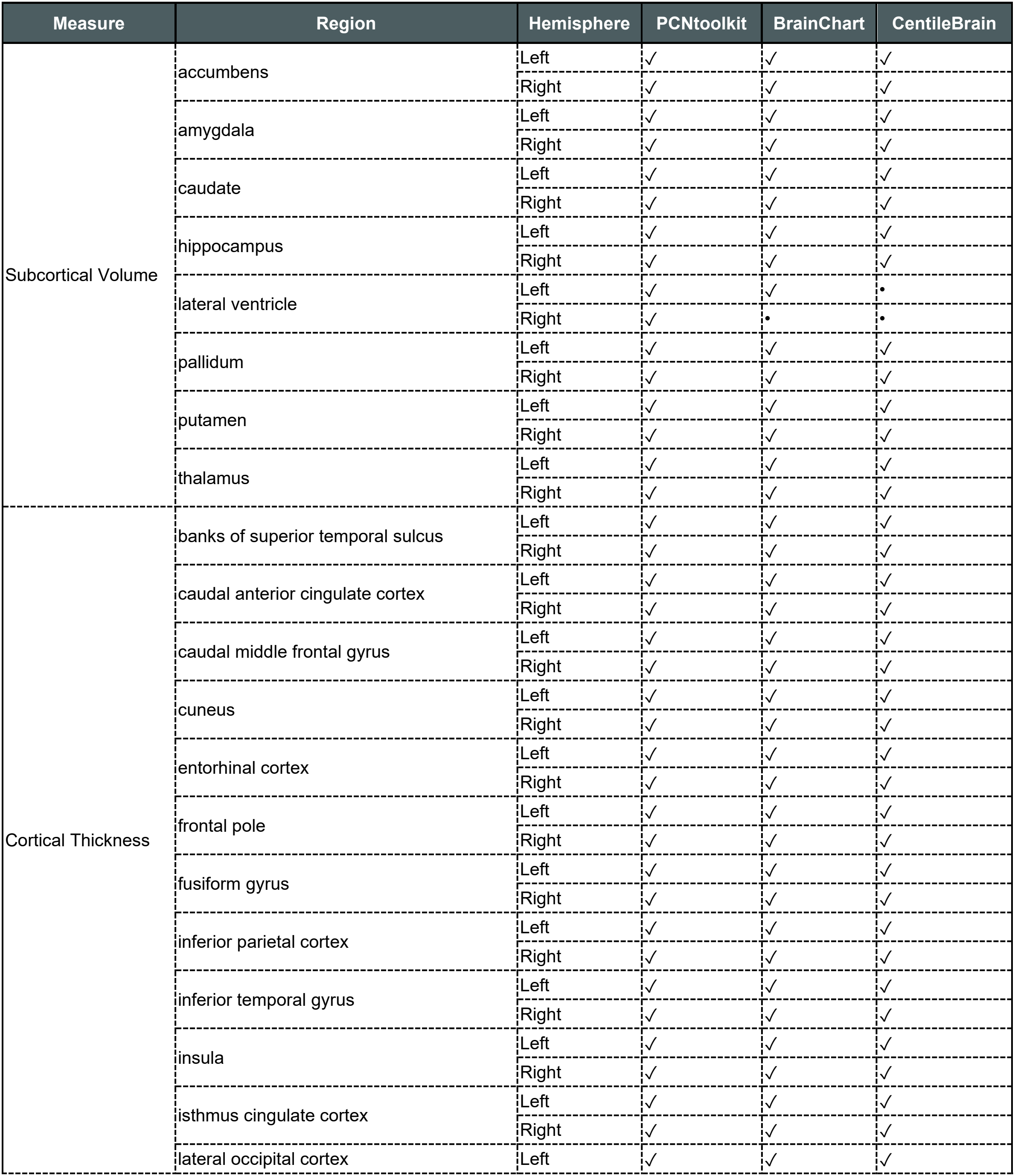
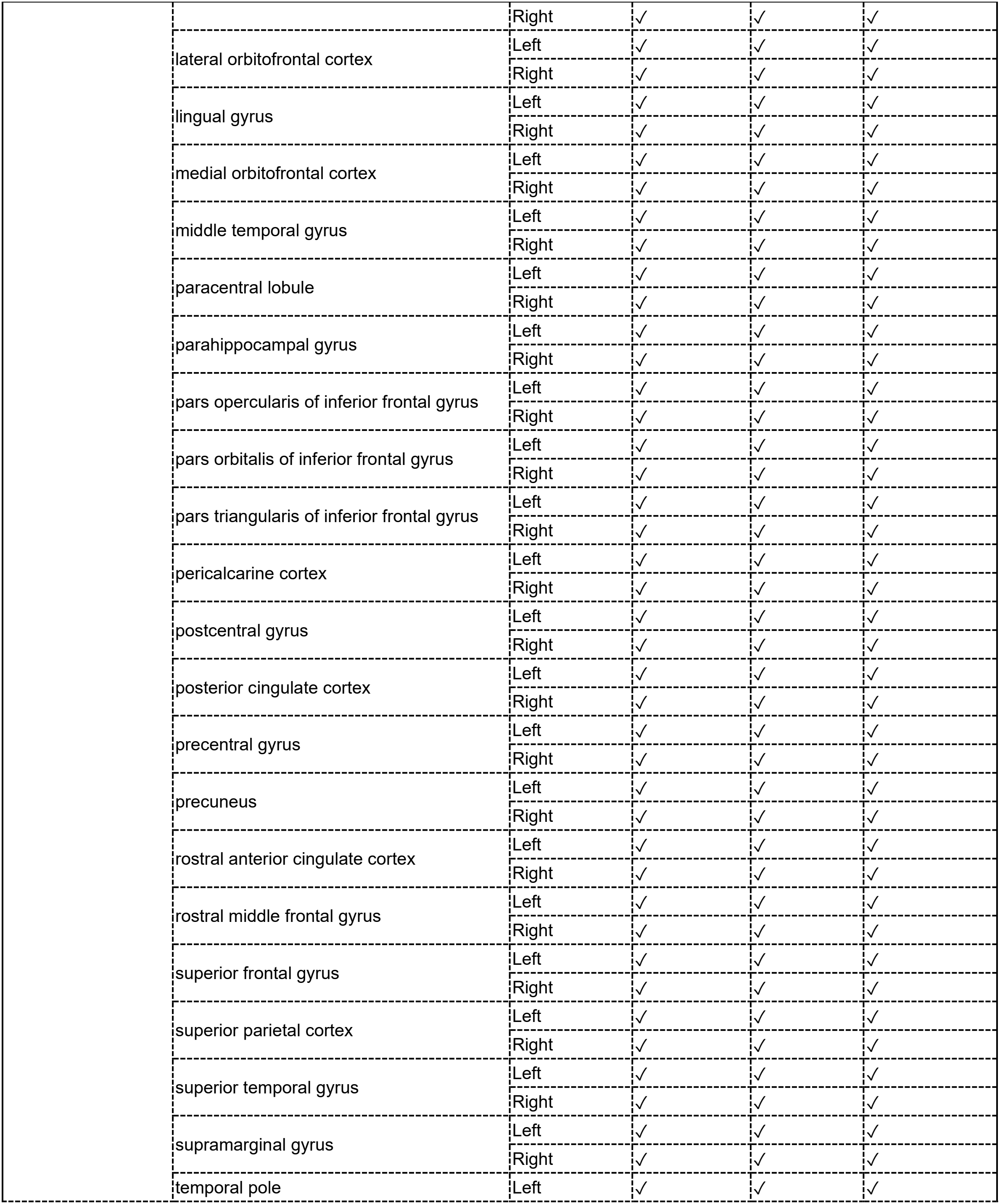
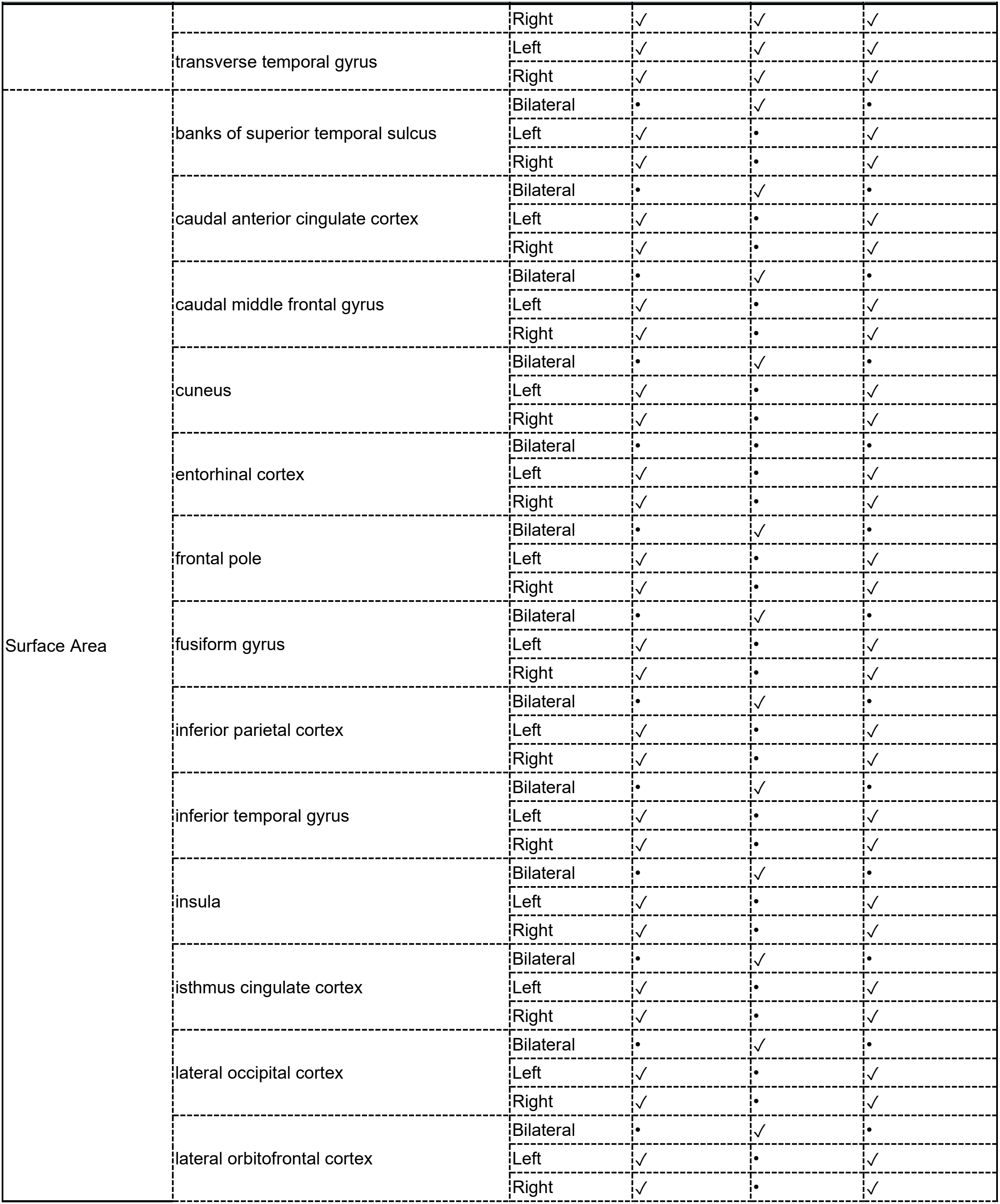
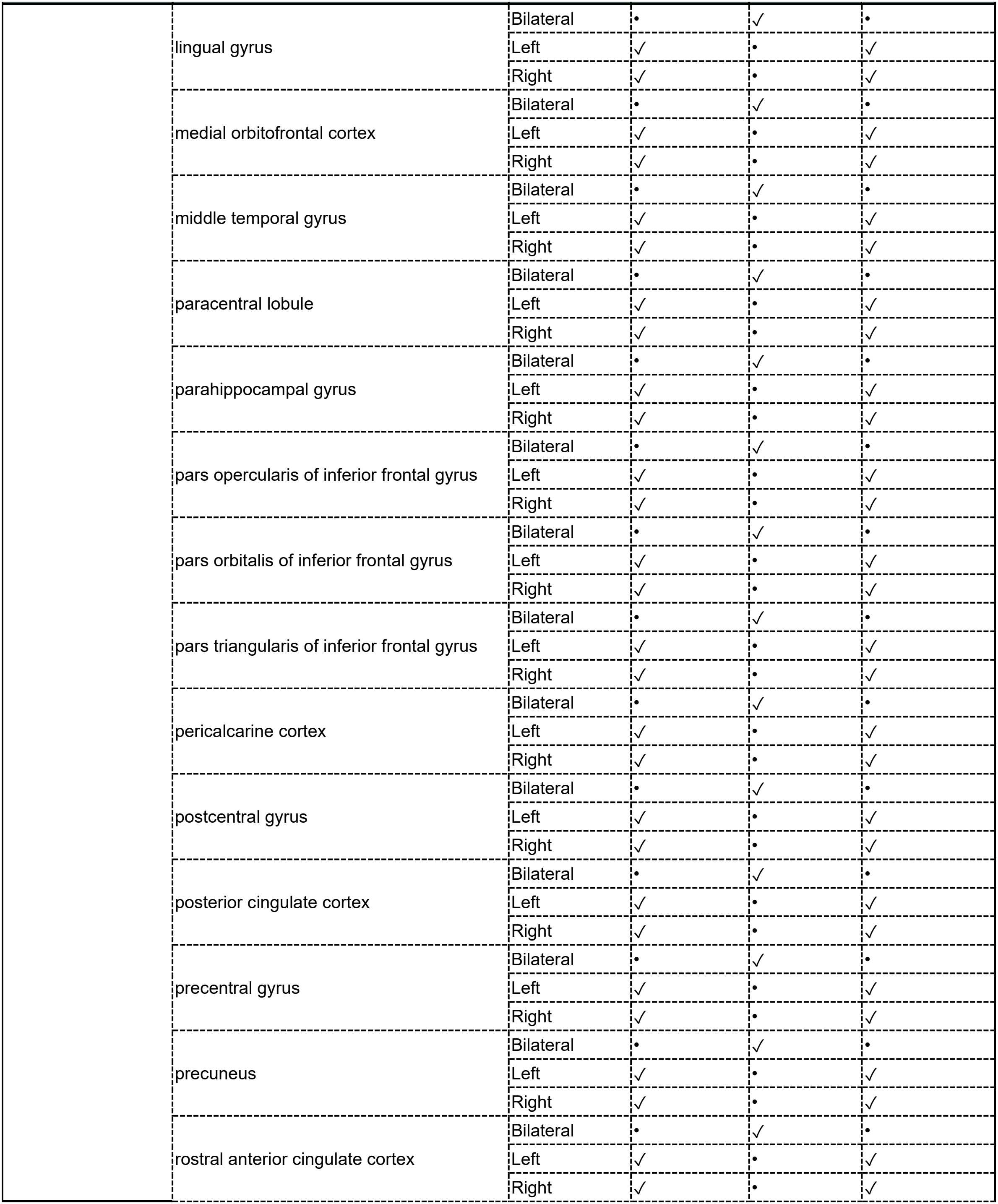
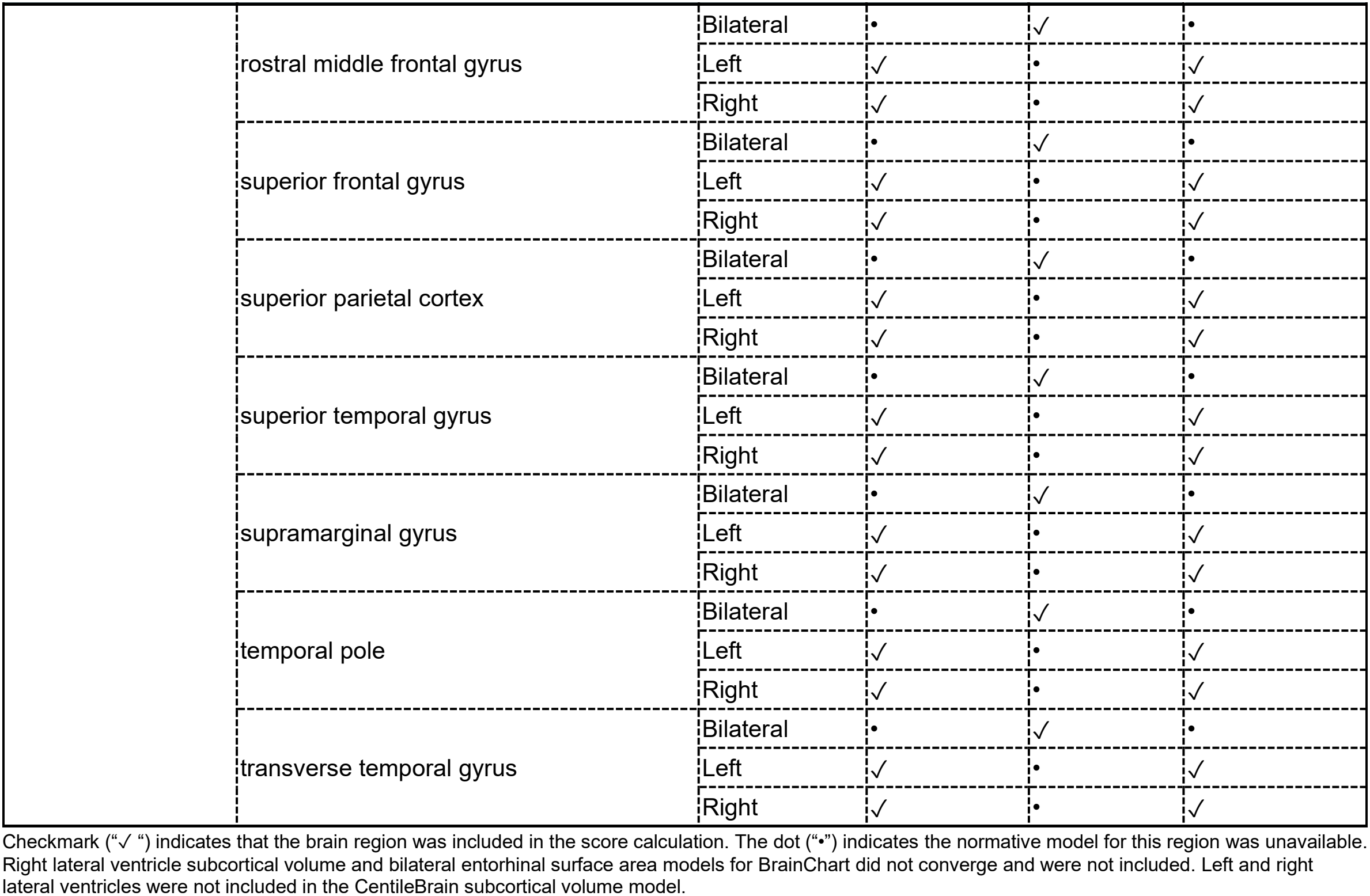
Brain regions used for calculating developmentally sensitive Psychosis Neuroscores (Dev-Neuroscores) from the three different normative modeling platforms (PCNtoolkit, BrainChart, and CentileBrain).

| **Measure** | **Region** | **Hemisphere** | **PCNtoolkit** | **BrainChart** | **CentileBrain** |
|---|---|---|---|---|---|
| Subcortical Volume | accumbens | Left | ✓ | ✓ | ✓ |
|  |  | Right | ✓ | ✓ | ✓ |
|  | amygdala | Left | ✓ | ✓ | ✓ |
|  |  | Right | ✓ | ✓ | ✓ |
|  | caudate | Left | ✓ | ✓ | ✓ |
|  |  | Right | ✓ | ✓ | ✓ |
|  | hippocampus | Left | ✓ | ✓ | ✓ |
|  |  | Right | ✓ | ✓ | ✓ |
|  | lateral ventricle | Left | ✓ | ✓ | • |
|  |  | Right | ✓ | • | • |
|  | pallidum | Left | ✓ | ✓ | ✓ |
|  |  | Right | ✓ | ✓ | ✓ |
|  | putamen | Left | ✓ | ✓ | ✓ |
|  |  | Right | ✓ | ✓ | ✓ |
|  | thalamus | Left | ✓ | ✓ | ✓ |
|  |  | Right | ✓ | ✓ | ✓ |
| Cortical Thickness | banks of superior temporal sulcus | Left | ✓ | ✓ | ✓ |
|  |  | Right | ✓ | ✓ | ✓ |
|  | caudal anterior cingulate cortex | Left | ✓ | ✓ | ✓ |
|  |  | Right | ✓ | ✓ | ✓ |
|  | caudal middle frontal gyrus | Left | ✓ | ✓ | ✓ |
|  |  | Right | ✓ | ✓ | ✓ |
|  | cuneus | Left | ✓ | ✓ | ✓ |
|  |  | Right | ✓ | ✓ | ✓ |
|  | entorhinal cortex | Left | ✓ | ✓ | ✓ |
|  |  | Right | ✓ | ✓ | ✓ |
|  | frontal pole | Left | ✓ | ✓ | ✓ |
|  |  | Right | ✓ | ✓ | ✓ |
|  | fusiform gyrus | Left | ✓ | ✓ | ✓ |
|  |  | Right | ✓ | ✓ | ✓ |
|  | inferior parietal cortex | Left | ✓ | ✓ | ✓ |
|  |  | Right | ✓ | ✓ | ✓ |
|  | inferior temporal gyrus | Left | ✓ | ✓ | ✓ |
|  |  | Right | ✓ | ✓ | ✓ |
|  | insula | Left | ✓ | ✓ | ✓ |
|  |  | Right | ✓ | ✓ | ✓ |
|  | isthmus cingulate cortex | Left | ✓ | ✓ | ✓ |
|  |  | Right | ✓ | ✓ | ✓ |
|  | lateral occipital cortex | Left | ✓ | ✓ | ✓ |
|  |  | Right | ✓ | ✓ | ✓ |
|  | lateral orbitofrontal cortex | Left | ✓ | ✓ | ✓ |
|  |  | Right | ✓ | ✓ | ✓ |
|  | lingual gyrus | Left | ✓ | ✓ | ✓ |
|  |  | Right | ✓ | ✓ | ✓ |
|  | medial orbitofrontal cortex | Left | ✓ | ✓ | ✓ |
|  |  | Right | ✓ | ✓ | ✓ |
|  | middle temporal gyrus | Left | ✓ | ✓ | ✓ |
|  |  | Right | ✓ | ✓ | ✓ |
|  | paracentral lobule | Left | ✓ | ✓ | ✓ |
|  |  | Right | ✓ | ✓ | ✓ |
|  | parahippocampal gyrus | Left | ✓ | ✓ | ✓ |
|  |  | Right | ✓ | ✓ | ✓ |
|  | pars opercularis of inferior frontal gyrus | Left | ✓ | ✓ | ✓ |
|  |  | Right | ✓ | ✓ | ✓ |
|  | pars orbitalis of inferior frontal gyrus | Left | ✓ | ✓ | ✓ |
|  |  | Right | ✓ | ✓ | ✓ |
|  | pars triangularis of inferior frontal gyrus | Left | ✓ | ✓ | ✓ |
|  |  | Right | ✓ | ✓ | ✓ |
|  | pericalcarine cortex | Left | ✓ | ✓ | ✓ |
|  |  | Right | ✓ | ✓ | ✓ |
|  | postcentral gyrus | Left | ✓ | ✓ | ✓ |
|  |  | Right | ✓ | ✓ | ✓ |
|  | posterior cingulate cortex | Left | ✓ | ✓ | ✓ |
|  |  | Right | ✓ | ✓ | ✓ |
|  | precentral gyrus | Left | ✓ | ✓ | ✓ |
|  |  | Right | ✓ | ✓ | ✓ |
|  | precuneus | Left | ✓ | ✓ | ✓ |
|  |  | Right | ✓ | ✓ | ✓ |
|  | rostral anterior cingulate cortex | Left | ✓ | ✓ | ✓ |
|  |  | Right | ✓ | ✓ | ✓ |
|  | rostral middle frontal gyrus | Left | ✓ | ✓ | ✓ |
|  |  | Right | ✓ | ✓ | ✓ |
|  | superior frontal gyrus | Left | ✓ | ✓ | ✓ |
|  |  | Right | ✓ | ✓ | ✓ |
|  | superior parietal cortex | Left | ✓ | ✓ | ✓ |
|  |  | Right | ✓ | ✓ | ✓ |
|  | superior temporal gyrus | Left | ✓ | ✓ | ✓ |
|  |  | Right | ✓ | ✓ | ✓ |
|  | supramarginal gyrus | Left | ✓ | ✓ | ✓ |
|  |  | Right | ✓ | ✓ | ✓ |
|  | temporal pole | Left | ✓ | ✓ | ✓ |
|  |  | Right | ✓ | ✓ | ✓ |
|  | transverse temporal gyrus | Left | ✓ | ✓ | ✓ |
|  |  | Right | ✓ | ✓ | ✓ |
| Surface Area | banks of superior temporal sulcus | Bilateral | • | ✓ | • |
|  |  | Left | ✓ | • | ✓ |
|  |  | Right | ✓ | • | ✓ |
|  | caudal anterior cingulate cortex | Bilateral | • | ✓ | • |
|  |  | Left | ✓ | • | ✓ |
|  |  | Right | ✓ | • | ✓ |
|  | caudal middle frontal gyrus | Bilateral | • | ✓ | • |
|  |  | Left | ✓ | • | ✓ |
|  |  | Right | ✓ | • | ✓ |
|  | cuneus | Bilateral | • | ✓ | • |
|  |  | Left | ✓ | • | ✓ |
|  |  | Right | ✓ | • | ✓ |
|  | entorhinal cortex | Bilateral | • | • | • |
|  |  | Left | ✓ | • | ✓ |
|  |  | Right | ✓ | • | ✓ |
|  | frontal pole | Bilateral | • | ✓ | • |
|  |  | Left | ✓ | • | ✓ |
|  |  | Right | ✓ | • | ✓ |
|  | fusiform gyrus | Bilateral | • | ✓ | • |
|  |  | Left | ✓ | • | ✓ |
|  |  | Right | ✓ | • | ✓ |
|  | inferior parietal cortex | Bilateral | • | ✓ | • |
|  |  | Left | ✓ | • | ✓ |
|  |  | Right | ✓ | • | ✓ |
|  | inferior temporal gyrus | Bilateral | • | ✓ | • |
|  |  | Left | ✓ | • | ✓ |
|  |  | Right | ✓ | • | ✓ |
|  | insula | Bilateral | • | ✓ | • |
|  |  | Left | ✓ | • | ✓ |
|  |  | Right | ✓ | • | ✓ |
|  | isthmus cingulate cortex | Bilateral | • | ✓ | • |
|  |  | Left | ✓ | • | ✓ |
|  |  | Right | ✓ | • | ✓ |
|  | lateral occipital cortex | Bilateral | • | ✓ | • |
|  |  | Left | ✓ | • | ✓ |
|  |  | Right | ✓ | • | ✓ |
|  | lateral orbitofrontal cortex | Bilateral | • | ✓ | • |
|  |  | Left | ✓ | • | ✓ |
|  |  | Right | ✓ | • | ✓ |
|  | lingual gyrus | Bilateral | • | ✓ | • |
|  |  | Left | ✓ | • | ✓ |
|  |  | Right | ✓ | • | ✓ |
|  | medial orbitofrontal cortex | Bilateral | • | ✓ | • |
|  |  | Left | ✓ | • | ✓ |
|  |  | Right | ✓ | • | ✓ |
|  | middle temporal gyrus | Bilateral | • | ✓ | • |
|  |  | Left | ✓ | • | ✓ |
|  |  | Right | ✓ | • | ✓ |
|  | paracentral lobule | Bilateral | • | ✓ | • |
|  |  | Left | ✓ | • | ✓ |
|  |  | Right | ✓ | • | ✓ |
|  | parahippocampal gyrus | Bilateral | • | ✓ | • |
|  |  | Left | ✓ | • | ✓ |
|  |  | Right | ✓ | • | ✓ |
|  | pars opercularis of inferior frontal gyrus | Bilateral | • | ✓ | • |
|  |  | Left | ✓ | • | ✓ |
|  |  | Right | ✓ | • | ✓ |
|  | pars orbitalis of inferior frontal gyrus | Bilateral | • | ✓ | • |
|  |  | Left | ✓ | • | ✓ |
|  |  | Right | ✓ | • | ✓ |
|  | pars triangularis of inferior frontal gyrus | Bilateral | • | ✓ | • |
|  |  | Left | ✓ | • | ✓ |
|  |  | Right | ✓ | • | ✓ |
|  | pericalcarine cortex | Bilateral | • | ✓ | • |
|  |  | Left | ✓ | • | ✓ |
|  |  | Right | ✓ | • | ✓ |
|  | postcentral gyrus | Bilateral | • | ✓ | • |
|  |  | Left | ✓ | • | ✓ |
|  |  | Right | ✓ | • | ✓ |
|  | posterior cingulate cortex | Bilateral | • | ✓ | • |
|  |  | Left | ✓ | • | ✓ |
|  |  | Right | ✓ | • | ✓ |
|  | precentral gyrus | Bilateral | • | ✓ | • |
|  |  | Left | ✓ | • | ✓ |
|  |  | Right | ✓ | • | ✓ |
|  | precuneus | Bilateral | • | ✓ | • |
|  |  | Left | ✓ | • | ✓ |
|  |  | Right | ✓ | • | ✓ |
|  | rostral anterior cingulate cortex | Bilateral | • | ✓ | • |
|  |  | Left | ✓ | • | ✓ |
|  |  | Right | ✓ | • | ✓ |
|  | rostral middle frontal gyrus | Bilateral | • | ✓ | • |
|  |  | Left | ✓ | • | ✓ |
|  |  | Right | ✓ | • | ✓ |
|  | superior frontal gyrus | Bilateral | • | ✓ | • |
|  |  | Left | ✓ | • | ✓ |
|  |  | Right | ✓ | • | ✓ |
|  | superior parietal cortex | Bilateral | • | ✓ | • |
|  |  | Left | ✓ | • | ✓ |
|  |  | Right | ✓ | • | ✓ |
|  | superior temporal gyrus | Bilateral | • | ✓ | • |
|  |  | Left | ✓ | • | ✓ |
|  |  | Right | ✓ | • | ✓ |
|  | supramarginal gyrus | Bilateral | • | ✓ | • |
|  |  | Left | ✓ | • | ✓ |
|  |  | Right | ✓ | • | ✓ |
|  | temporal pole | Bilateral | • | ✓ | • |
|  |  | Left | ✓ | • | ✓ |
|  |  | Right | ✓ | • | ✓ |
|  | transverse temporal gyrus | Bilateral | • | ✓ | • |
|  |  | Left | ✓ | • | ✓ |
|  |  | Right | ✓ | • | ✓ |

Checkmark (“✓ “) indicates that the brain region was included in the score calculation. The dot (“•”) indicates the normative model for this region was unavailable. Right lateral ventricle subcortical volume and bilateral entorhinal surface area models for BrainChart did not converge and were not included. Left and right lateral ventricles were not included in the CentileBrain subcortical volume model.

**eTable 4.** Regional case-control effect sizes published by ENIGMA Schizophrenia, Bipolar Disorder, and Major Depressive Disorder Working Groups.

| **Measure** | **Region** | **Hemisphere** | **Schizophrenia**<br>***d*** | **Major Depressive Disorder**<br>***d*** | **Bipolar Disorder**<br>***d*** |
|---|---|---|---|---|---|
| Subcortical Volume | accumbens | Bilateral | • | -0.019 | -0.064 |
|  |  | Left | -0.19 | • | • |
|  |  | Right | -0.25 | • | • |
|  | amygdala | Bilateral | • | -0.06 | -0.108 |
|  |  | Left | -0.3 | • | • |
|  |  | Right | -0.27 | • | • |
|  | caudate | Bilateral | • | -0.023 | -0.09 |
|  |  | Left | 0.01 | • | • |
|  |  | Right | 0.03 | • | • |
|  | hippocampus | Bilateral | • | -0.144 | -0.232 |
|  |  | Left | -0.43 | • | • |
|  |  | Right | -0.43 | • | • |
|  | lateral ventricle | Bilateral | • | 0.056 | 0.26 |
|  |  | Left | 0.35 | • | • |
|  |  | Right | 0.34 | • | • |
|  | pallidum | Bilateral | • | -0.001 | -0.028 |
|  |  | Left | 0.19 | • | • |
|  |  | Right | 0.21 | • | • |
|  | putamen | Bilateral | • | 0.012 | -0.001 |
|  |  | Left | 0.05 | • | • |
|  |  | Right | 0.1 | • | • |
|  | thalamus | Bilateral | • | -0.044 | -0.148 |
|  |  | Left | -0.3 | • | • |
|  |  | Right | -0.27 | • | • |
| Cortical Thickness | banks of superior temporal sulcus | Left | -0.352 | -0.058 | -0.207 |
|  |  | Right | -0.355 | -0.074 | -0.125 |
|  | caudal anterior cingulate cortex | Left | -0.119 | -0.042 | -0.095 |
|  |  | Right | -0.152 | -0.08 | -0.063 |
|  | caudal middle frontal gyrus | Left | -0.363 | -0.014 | -0.266 |
|  |  | Right | -0.317 | 0.006 | -0.208 |
|  | cuneus | Left | -0.203 | 0.047 | -0.056 |
|  |  | Right | -0.226 | 0.049 | -0.029 |
|  | entorhinal cortex | Left | -0.203 | -0.041 | -0.036 |
|  |  | Right | -0.15 | -0.055 | -0.084 |
|  | frontal pole | Left | -0.214 | -0.011 | -0.118 |
|  |  | Right | -0.207 | -0.062 | -0.102 |
|  | fusiform gyrus | Left | -0.491 | -0.117 | -0.288 |
|  |  | Right | -0.536 | -0.116 | -0.267 |
|  | inferior parietal cortex | Left | -0.362 | -0.063 | -0.265 |
|  |  | Right | -0.348 | -0.041 | -0.258 |
|  | inferior temporal gyrus | Left | -0.449 | -0.049 | -0.25 |
|  |  | Right | -0.439 | -0.117 | -0.189 |
|  | insula | Left | -0.408 | -0.111 | -0.198 |
|  |  | Right | -0.406 | -0.115 | -0.168 |
|  | isthmus cingulate cortex | Left | -0.309 | -0.104 | -0.132 |
|  |  | Right | -0.308 | -0.071 | -0.183 |
|  | lateral occipital cortex | Left | -0.331 | -0.023 | -0.156 |
|  |  | Right | -0.342 | 0.005 | -0.219 |
|  | lateral orbitofrontal cortex | Left | -0.398 | -0.046 | -0.216 |
|  |  | Right | -0.358 | -0.12 | -0.207 |
|  | lingual gyrus | Left | -0.349 | 0.006 | -0.208 |
|  |  | Right | -0.386 | -0.012 | -0.197 |
|  | medial orbitofrontal cortex | Left | -0.231 | -0.134 | -0.199 |
|  |  | Right | -0.244 | -0.131 | -0.23 |
|  | middle temporal gyrus | Left | -0.444 | -0.09 | -0.252 |
|  |  | Right | -0.379 | -0.088 | -0.219 |
|  | paracentral lobule | Left | -0.253 | -0.003 | -0.137 |
|  |  | Right | -0.216 | -0.006 | -0.14 |
|  | parahippocampal gyrus | Left | -0.277 | -0.072 | -0.022 |
|  |  | Right | -0.285 | -0.061 | -0.086 |
|  | pars opercularis of inferior frontal gyrus | Left | -0.375 | -0.063 | -0.293 |
|  |  | Right | -0.424 | -0.017 | -0.248 |
|  | pars orbitalis of inferior frontal gyrus | Left | -0.319 | -0.073 | -0.246 |
|  |  | Right | -0.339 | -0.07 | -0.241 |
|  | pars triangularis of inferior frontal gyrus | Left | -0.341 | -0.054 | -0.27 |
|  |  | Right | -0.373 | -0.031 | -0.231 |
|  | pericalcarine cortex | Left | -0.077 | 0.094 | 0.02 |
|  |  | Right | -0.086 | 0.081 | 0.015 |
|  | postcentral gyrus | Left | -0.261 | 0.036 | -0.096 |
|  |  | Right | -0.281 | 0.028 | -0.075 |
|  | posterior cingulate cortex | Left | -0.298 | -0.099 | -0.112 |
|  |  | Right | -0.31 | -0.093 | -0.166 |
|  | precentral gyrus | Left | -0.343 | -0.02 | -0.211 |
|  |  | Right | -0.317 | -0.022 | -0.179 |
|  | precuneus | Left | -0.301 | -0.024 | -0.209 |
|  |  | Right | -0.304 | 0.005 | -0.188 |
|  | rostral anterior cingulate cortex | Left | -0.182 | -0.13 | -0.153 |
|  |  | Right | -0.12 | -0.098 | -0.087 |
|  | rostral middle frontal gyrus | Left | -0.362 | -0.037 | -0.276 |
|  |  | Right | -0.313 | -0.038 | -0.264 |
|  | superior frontal gyrus | Left | -0.425 | -0.066 | -0.233 |
|  |  | Right | -0.397 | -0.078 | -0.256 |
|  | superior parietal cortex | Left | -0.209 | -0.005 | -0.161 |
|  |  | Right | -0.219 | 0.032 | -0.158 |
|  | superior temporal gyrus | Left | -0.44 | 0.012 | -0.209 |
|  |  | Right | -0.438 | -0.031 | -0.194 |
|  | supramarginal gyrus | Left | -0.395 | -0.045 | -0.253 |
|  |  | Right | -0.386 | -0.053 | -0.184 |
|  | temporal pole | Left | -0.246 | 0.012 | -0.116 |
|  |  | Right | -0.236 | 0.013 | -0.059 |
|  | transverse temporal gyrus | Left | -0.253 | -0.035 | -0.12 |
|  |  | Right | -0.262 | -0.051 | -0.109 |
| Surface Area | banks of superior temporal sulcus | Left | -0.178 | -0.024 | -0.016 |
|  |  | Right | -0.173 | 0.01 | -0.04 |
|  | caudal anterior cingulate cortex | Left | -0.128 | 0.021 | -0.023 |
|  |  | Right | -0.156 | 0.011 | 0.005 |
|  | caudal middle frontal gyrus | Left | -0.159 | 0.045 | 0.031 |
|  |  | Right | -0.163 | 0.009 | -0.018 |
|  | cuneus | Left | -0.17 | -0.007 | -0.035 |
|  |  | Right | -0.155 | 0.058 | -0.035 |
|  | entorhinal cortex | Left | -0.149 | 0.008 | -0.008 |
|  |  | Right | -0.098 | 0.036 | 0.095 |
|  | frontal pole | Left | -0.099 | -0.049 | 0.046 |
|  |  | Right | -0.092 | 0.024 | 0.014 |
|  | fusiform gyrus | Left | -0.216 | 0.012 | -0.079 |
|  |  | Right | -0.22 | -0.034 | -0.018 |
|  | inferior parietal cortex | Left | -0.185 | -0.005 | -0.071 |
|  |  | Right | -0.192 | -0.024 | -0.088 |
|  | inferior temporal gyrus | Left | -0.207 | 0.046 | -0.026 |
|  |  | Right | -0.206 | 0.005 | -0.024 |
|  | insula | Left | -0.122 | 0.014 | -0.024 |
|  |  | Right | -0.113 | -0.004 | -0.055 |
|  | isthmus cingulate cortex | Left | -0.066 | 0.063 | -0.014 |
|  |  | Right | -0.04 | 0.04 | 0.004 |
|  | lateral occipital cortex | Left | -0.17 | 0.016 | -0.008 |
|  |  | Right | -0.158 | 0.067 | -0.01 |
|  | lateral orbitofrontal cortex | Left | -0.179 | 0.041 | -0.067 |
|  |  | Right | -0.15 | 0.026 | -0.073 |
|  | lingual gyrus | Left | -0.148 | 0.028 | -0.063 |
|  |  | Right | -0.168 | 0.016 | -0.052 |
|  | medial orbitofrontal cortex | Left | -0.106 | 0.035 | -0.068 |
|  |  | Right | -0.182 | 0.027 | -0.045 |
|  | middle temporal gyrus | Left | -0.2 | -0.034 | -0.017 |
|  |  | Right | -0.211 | 0.027 | -0.033 |
|  | paracentral lobule | Left | -0.087 | 0.018 | 0.014 |
|  |  | Right | -0.117 | 0.014 | -0.012 |
|  | parahippocampal gyrus | Left | -0.11 | -0.017 | -0.053 |
|  |  | Right | -0.132 | -0.04 | -0.043 |
|  | pars opercularis of inferior frontal gyrus | Left | -0.151 | -0.015 | -0.02 |
|  |  | Right | -0.146 | -0.011 | -0.02 |
|  | pars orbitalis of inferior frontal gyrus | Left | -0.192 | -0.002 | -0.087 |
|  |  | Right | -0.175 | 0.022 | -0.064 |
|  | pars triangularis of inferior frontal gyrus | Left | -0.137 | -0.063 | -0.008 |
|  |  | Right | -0.135 | -0.012 | -0.014 |
|  | pericalcarine cortex | Left | -0.133 | -0.008 | -0.014 |
|  |  | Right | -0.107 | 0.007 | -0.046 |
|  | postcentral gyrus | Left | -0.191 | 0.006 | -0.051 |
|  |  | Right | -0.178 | 0.022 | 0.004 |
|  | posterior cingulate cortex | Left | -0.117 | 0.006 | -0.057 |
|  |  | Right | -0.125 | 0.016 | 0.02 |
|  | precentral gyrus | Left | -0.175 | 0.034 | -0.022 |
|  |  | Right | -0.206 | 0.009 | -0.028 |
|  | precuneus | Left | -0.139 | 0.011 | -0.044 |
|  |  | Right | -0.154 | 0.006 | -0.013 |
|  | rostral anterior cingulate cortex | Left | -0.159 | 0.04 | 0.011 |
|  |  | Right | -0.156 | 0.029 | -0.04 |
|  | rostral middle frontal gyrus | Left | -0.196 | 0.025 | 0.01 |
|  |  | Right | -0.191 | 0.054 | -0.015 |
|  | superior frontal gyrus | Left | -0.222 | 0.052 | -0.046 |
|  |  | Right | -0.222 | 0.028 | -0.031 |
|  | superior parietal cortex | Left | -0.19 | 0.017 | 0.003 |
|  |  | Right | -0.17 | -0.008 | -0.026 |
|  | superior temporal gyrus | Left | -0.196 | 0.011 | -0.022 |
|  |  | Right | -0.195 | 0.029 | -0.017 |
|  | supramarginal gyrus | Left | -0.12 | 0.04 | -0.062 |
|  |  | Right | -0.142 | 0.004 | 0.021 |
|  | temporal pole | Left | -0.096 | 0.066 | 0.009 |
|  |  | Right | -0.103 | 0.051 | 0.034 |
|  | transverse temporal gyrus | Left | -0.151 | 0.013 | -0.022 |
|  |  | Right | -0.168 | -0.021 | -0.021 |

Negative effect sizes indicate that the clinical cohort exhibits smaller regional measures in comparison compared to the control cohort. The dot (“•”) indicates this effect size was not included in the summary score calculation.

**eTable 5.** Steiger Z-tests comparing strength of case-control effect sizes between Psychosis Neuroscore and Psychosis Dev-Neuroscores in HC vs CHR.

|  | **HC vs. CHR** |  |  |  |  |
| **Score Comparisons** | ***d1*** | ***d2*** | ***z*** | ***p*** | ***p<sub>FDR</sub>*** |
|---|---|---|---|---|---|
| Psychosis Neuroscore vs. Psychosis Dev-Neuroscore<sub>*PCNtoolkit*</sub> | **0.30** | **0.16** | **2.74** | **<2.2e-16** | **7.1e-03** |
| Psychosis Neuroscore vs. Psychosis Dev-Neuroscore<sub>*BrainChart*</sub> | 0.15 | 0.16 | -0.22 | 0.41 | 0.48 |
| Psychosis Neuroscore vs. Psychosis Dev-Neuroscore<sub>*CentileBrain*</sub> | **0.06** | **0.16** | **-2.19** | **0.01** | **0.03** |

Values in bold indicate statistical significance at *p<sub>FDR</sub>* ≤ 0.05. The corresponding test statistics, 95% confidence intervals (CI), and *p* values are bolded. d1 = Psychosis Dev-Neuroscores; d2 = Psychosis Neuroscore.

**eTable 6.** Psychosis Neuroscore group comparisons of HC vs. CHR. Neuroscores are calculated using cortical thickness, surface area, or subcortical volumes separately.

| **Measure** | **Overall F-statistics** |  |  | **HC vs. CHR** |  |  |  |
|  | **F** | ***p*** | ***p<sub>FDR</sub>*** | **Cohen's *d*** | **95% CI** | ***p*** | ***p<sub>FDR</sub>*** |
|---|---|---|---|---|---|---|---|
| Cortical Thickness | **7.2** | **7.2e-03** | **0.02** | **0.09** | **0.03, 0.16** | **7.2e-03** | **0.02** |
| Surface Area | **12.8** | **3.5e-04** | **1.1e-03** | **0.12** | **0.06, 0.19** | **3.5e-04** | **1.1e-03** |
| Subcortical Volume | **24.7** | **6.9e-07** | **4.3e-06** | **0.17** | **0.1, 0.24** | **6.9e-07** | **4.3e-06** |

Values in bold indicate statistical significance at *p<sub>FDR</sub>* ≤ 0.05. The corresponding test statistics, 95% confidence intervals (CI), and *p* values are bolded.

**eTable 7.** Psychosis Dev-Neuroscore comparisons of HC vs. CHR from the three different normative modeling platforms. Dev-Neuroscores are calculated using cortical thickness, surface area, or subcortical volume deviations separately.

| **Score** | **Measure** | **Overall F-statistics** |  |  | **HC vs. CHR** |  |  |  |
|  |  | **F** | ***p*** | ***p<sub>FDR</sub>*** | **Cohen's *d*** | **95% CI** | ***p*** | ***p<sub>FDR</sub>*** |
|---|---|---|---|---|---|---|---|---|
| Psychosis Dev-Neuroscore<sub>*PCNtoolkit*</sub> | Cortical Thickness | **28.7** | **9.2e-08** | **6.5e-07** | **0.19** | **0.12, 0.25** | **9.2e-08** | **6.5e-07** |
| Psychosis Dev-Neuroscore<sub>*PCNtoolkit*</sub> | Surface Area | **42.1** | **1.0e-10** | **1.3e-09** | **0.23** | **0.16, 0.29** | **1.0e-10** | **1.3e-09** |
| Psychosis Dev-Neuroscore<sub>*PCNtoolkit*</sub> | Subcortical Volume | **61.2** | **6.9e-15** | **1.7e-13** | **0.27** | **0.2, 0.34** | **6.9e-15** | **1.7e-13** |
| Psychosis Dev-Neuroscore<sub>*BrainChart*</sub> | Cortical Thickness | **7.9** | **5.1e-03** | **0.01** | **0.10** | **0.03, 0.17** | **5.1e-03** | **0.01** |
| Psychosis Dev-Neuroscore<sub>*BrainChart*</sub> | Surface Area | **21.0** | **4.8e-06** | **2.5e-05** | **0.16** | **0.09, 0.23** | **4.8e-06** | **2.5e-05** |
| Psychosis Dev-Neuroscore<sub>*BrainChart*</sub> | Subcortical Volume | **16.1** | **6.3e-05** | **2.3e-04** | **0.14** | **0.07, 0.21** | **6.3e-05** | **2.3e-04** |
| Psychosis Dev-Neuroscore<sub>*CentileBrain*</sub> | Cortical Thickness | 0.0 | 0.90 | 0.91 | 0.00 | -0.06, 0.07 | 0.90 | 0.91 |
| Psychosis Dev-Neuroscore<sub>*CentileBrain*</sub> | Surface Area | 0.8 | 0.37 | 0.44 | 0.03 | -0.04, 0.1 | 0.37 | 0.44 |
| Psychosis Dev-Neuroscore<sub>*CentileBrain*</sub> | Subcortical Volume | **12.9** | **3.3e-04** | **1.0e-03** | **0.12** | **0.06, 0.19** | **3.3e-04** | **1.0e-03** |

Values in bold indicate statistical significance at *p<sub>FDR</sub>* ≤ 0.05. The corresponding test statistics, 95% confidence intervals (CI), and *p* values are bolded.

**eTable 8.**
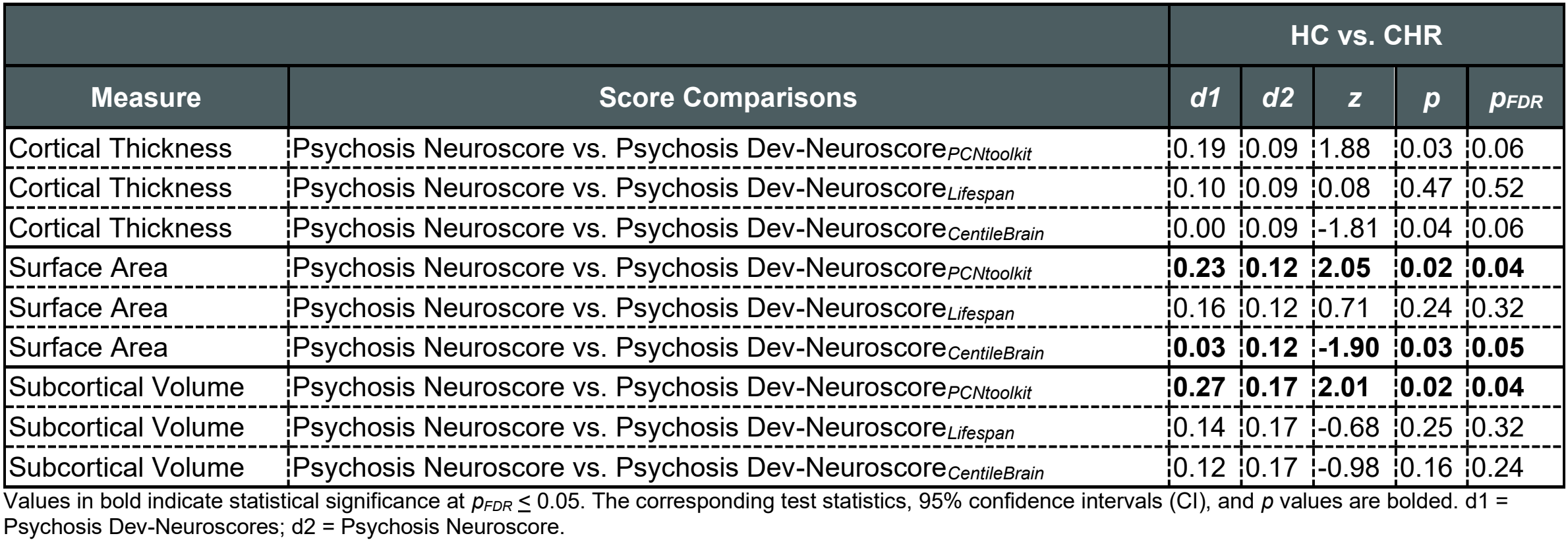
Steiger Z-tests comparing strength of case-control effect sizes between Psychosis Neuroscore and Psychosis Dev-Neuroscores in HC vs CHR. Neuroscores are calculated using cortical thickness, surface area, or subcortical volumes separately.

|  |  | **HC vs. CHR** |  |  |  |  |
| **Measure** | **Score Comparisons** | ***d1*** | ***d2*** | ***z*** | ***p*** | ***p<sub>FDR</sub>*** |
|---|---|---|---|---|---|---|
| Cortical Thickness | Psychosis Neuroscore vs. Psychosis Dev-Neuroscore<sub>*PCNtoolkit*</sub> | 0.19 | 0.09 | 1.88 | 0.03 | 0.06 |
| Cortical Thickness | Psychosis Neuroscore vs. Psychosis Dev-Neuroscore<sub>*Lifespan*</sub> | 0.10 | 0.09 | 0.08 | 0.47 | 0.52 |
| Cortical Thickness | Psychosis Neuroscore vs. Psychosis Dev-Neuroscore<sub>*CentileBrain*</sub> | 0.00 | 0.09 | -1.81 | 0.04 | 0.06 |
| Surface Area | Psychosis Neuroscore vs. Psychosis Dev-Neuroscore<sub>*PCNtoolkit*</sub> | **0.23** | **0.12** | **2.05** | **0.02** | **0.04** |
| Surface Area | Psychosis Neuroscore vs. Psychosis Dev-Neuroscore<sub>*Lifespan*</sub> | 0.16 | 0.12 | 0.71 | 0.24 | 0.32 |
| Surface Area | Psychosis Neuroscore vs. Psychosis Dev-Neuroscore<sub>*CentileBrain*</sub> | **0.03** | **0.12** | **-1.90** | **0.03** | **0.05** |
| Subcortical Volume | Psychosis Neuroscore vs. Psychosis Dev-Neuroscore<sub>*PCNtoolkit*</sub> | **0.27** | **0.17** | **2.01** | **0.02** | **0.04** |
| Subcortical Volume | Psychosis Neuroscore vs. Psychosis Dev-Neuroscore<sub>*Lifespan*</sub> | 0.14 | 0.17 | -0.68 | 0.25 | 0.32 |
| Subcortical Volume | Psychosis Neuroscore vs. Psychosis Dev-Neuroscore<sub>*CentileBrain*</sub> | 0.12 | 0.17 | -0.98 | 0.16 | 0.24 |

Values in bold indicate statistical significance at *p<sub>FDR</sub>* ≤ 0.05. The corresponding test statistics, 95% confidence intervals (CI), and *p* values are bolded. d1 = Psychosis Dev-Neuroscores; d2 = Psychosis Neuroscore.

**eTable 9.** Mean score difference, pooled standard deviation, and HC vs. CHR comparison of Psychosis Neuroscore and Dev-Neuroscores.

| **Score** | **HC** |  | **CHR** |  | **Mean difference** | **Pooled SD** | **Cohen's *d*** | **95% CI** |
|  | **N** | **Mean** | **N** | **Mean** |  |  |  |  |
|---|---|---|---|---|---|---|---|---|
| Psychosis Neurosocre | 1,337 | -1.34 | 2,188 | 0.82 | 2.16 | 13.23 | 0.16 | 0.1, 0.23 |
| Psychosis Dev-Neuroscore<sub>*PCNtoolkit*</sub> | 1,337 | -2.49 | 2,188 | 1.42 | 3.91 | 13.09 | 0.30 | 0.23, 0.37 |
| Psychosis Dev-Neuroscore<sub>*BrainChart*</sub> | 1,337 | 0.08 | 2,188 | 2.04 | 1.96 | 12.84 | 0.15 | 0.08, 0.22 |
| Psychosis Dev-Neuroscore<sub>*CentileBrain*</sub> | 1,337 | -0.73 | 2,188 | -0.48 | 0.25 | 4.45 | 0.06 | -0.01, 0.12 |

SD, standard deviation.

**eTable 10.** Psychosis Neuroscore comparisons of HC vs. CHR-PS- vs. CHR-PS+. Neuroscores are calculated using cortical thickness, surface area, or subcortical volumes separately.

| **Measure** | **Overall F-statistics** |  |  | **HC vs. CHR-PS+** |  |  |  | **HC vs. CHR-PS-** |  |  |  | **CHR-PS- vs. CHR-PS+** |  |  |  |
|  | **F** | ***p*** | ***p<sub>FDR</sub>*** | **Cohen's *d*** | **95% CI** | ***p*** | ***p<sub>FDR</sub>*** | **Cohen's *d*** | **95% CI** | ***p*** | ***p<sub>FDR</sub>*** | **Cohen's *d*** | **95% CI** | ***p*** | ***p<sub>FDR</sub>*** |
|---|---|---|---|---|---|---|---|---|---|---|---|---|---|---|---|
| Cortical Thickness | **5.4** | **4.4e-03** | **9.9e-03** | **0.19** | **0.07, 0.32** | **2.5e-03** | **5.9e-03** | **0.08** | **0.01, 0.16** | **0.03** | **0.05** | 0.11 | -0.01, 0.23 | 0.08 | 0.13 |
| Surface Area | **5.3** | **5.0e-03** | **0.01** | 0.07 | -0.05, 0.2 | 0.24 | 0.32 | **0.12** | **0.05, 0.19** | **1.1e-03** | **2.9e-03** | -0.05 | -0.17, 0.08 | 0.46 | 0.52 |
| Subcortical Volume | **11.8** | **7.6e-06** | **3.5e-05** | 0.13 | 0.01, 0.26 | 0.04 | 0.07 | **0.18** | **0.11, 0.25** | **1.4e-06** | **8.3e-06** | -0.05 | -0.17, 0.08 | 0.45 | 0.51 |

Values in bold indicate statistical significance at *p<sub>FDR</sub>* ≤ 0.05. The corresponding test statistics, 95% confidence intervals (CI), and *p* values are bolded.

**eTable 11.** Psychosis Dev-Neuroscore comparisons of HC vs. CHR-PS- vs. CHR-PS+ from the three different normative modeling platforms. Dev-Neuroscores are calculated using cortical thickness, surface area, or subcortical volume deviations separately.

| **Score** | **Measure** | **Overall F-statistics** |  |  | **HC vs. CHR-PS+** |  |  |  | **HC vs. CHR-PS-** |  |  |  | **CHR-PS- vs. CHR-PS+** |  |  |  |
|  |  | **F** | ***p*** | ***p<sub>FDR</sub>*** | **Cohen's *d*** | **95% CI** | ***p*** | ***p<sub>FDR</sub>*** | **Cohen's *d*** | **95% CI** | ***p*** | ***p<sub>FDR</sub>*** | **Cohen's *d*** | **95% CI** | ***p*** | ***p<sub>FDR</sub>*** |
|---|---|---|---|---|---|---|---|---|---|---|---|---|---|---|---|---|
| Psychosis Dev-Neuroscore<sub>*PCNtoolkit*</sub> | Cortical Thickness | **16.9** | **5.2e-08** | **4.0e-07** | **0.31** | **0.19, 0.44** | **1.2e-06** | **7.0e-06** | **0.17** | **0.1, 0.24** | **6.1e-06** | **3.0e-05** | **0.14** | **0.02, 0.27** | **0.02** | **0.05** |
| Psychosis Dev-Neuroscore<sub>*PCNtoolkit*</sub> | Surface Area | **19.9** | **2.6e-09** | **2.4e-08** | **0.14** | **0.01, 0.26** | **0.03** | **0.05** | **0.24** | **0.16, 0.31** | **3.3e-10** | **3.9e-09** | -0.10 | -0.22, 0.03 | 0.13 | 0.20 |
| Psychosis Dev-Neuroscore<sub>*PCNtoolkit*</sub> | Subcortical Volume | **30.0** | **1.3e-13** | **2.2e-12** | **0.24** | **0.12, 0.37** | **1.7e-04** | **5.5e-04** | **0.28** | **0.21, 0.36** | **3.7e-14** | **7.8e-13** | -0.04 | -0.17, 0.08 | 0.49 | 0.53 |
| Psychosis Dev-Neuroscore<sub>*BrainChart*</sub> | Cortical Thickness | **5.8** | **3.0e-03** | **6.9e-03** | **0.19** | **0.07, 0.32** | **2.3e-03** | **5.5e-03** | **0.09** | **0.02, 0.16** | **0.02** | **0.03** | 0.10 | -0.02, 0.23 | 0.10 | 0.16 |
| Psychosis Dev-Neuroscore<sub>*BrainChart*</sub> | Surface Area | **9.3** | **9.1e-05** | **3.2e-04** | 0.12 | -0.01, 0.24 | 0.07 | 0.12 | **0.16** | **0.09, 0.23** | **1.8e-05** | **7.3e-05** | -0.04 | -0.17, 0.08 | 0.48 | 0.53 |
| Psychosis Dev-Neuroscore<sub>*BrainChart*</sub> | Subcortical Volume | **7.6** | **4.9e-04** | **1.4e-03** | 0.10 | -0.02, 0.23 | 0.12 | 0.18 | **0.15** | **0.07, 0.22** | **1.0e-04** | **3.5e-04** | -0.04 | -0.17, 0.08 | 0.48 | 0.53 |
| Psychosis Dev-Neuroscore<sub>*CentileBrain*</sub> | Cortical Thickness | 0.5 | 0.63 | 0.66 | 0.06 | -0.07, 0.18 | 0.36 | 0.44 | 0.00 | -0.07, 0.07 | NA | NA | 0.06 | -0.07, 0.18 | 0.36 | 0.43 |
| Psychosis Dev-Neuroscore<sub>*CentileBrain*</sub> | Surface Area | 1.2 | 0.32 | 0.39 | 0.10 | -0.03, 0.22 | 0.13 | 0.20 | 0.02 | -0.06, 0.09 | 0.68 | 0.70 | 0.08 | -0.04, 0.21 | 0.20 | 0.28 |
| Psychosis Dev-Neuroscore<sub>*CentileBrain*</sub> | Subcortical Volume | **6.4** | **1.7e-03** | **4.1e-03** | 0.10 | -0.03, 0.22 | 0.13 | 0.20 | **0.13** | **0.06, 0.21** | **3.9e-04** | **1.1e-03** | -0.04 | -0.16, 0.09 | 0.56 | 0.59 |

Values in bold indicate statistical significance at *p<sub>FDR</sub>* ≤ 0.05. The corresponding test statistics, 95% confidence intervals (CI), and *p* values are bolded.

**eTable 12.**
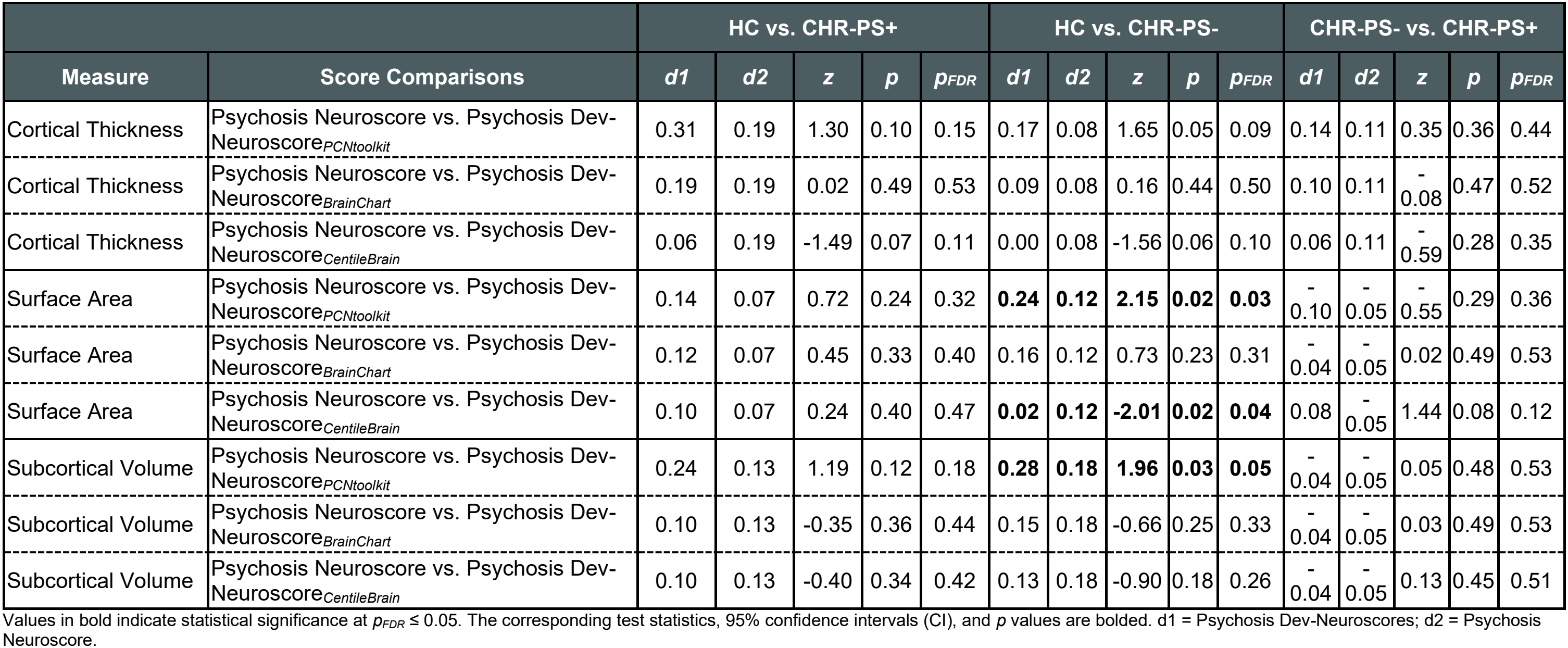
Steiger Z-tests comparing strength of case-control effect sizes between Psychosis Neuroscore and Psychosis Dev-Neuroscores in HC vs. CHR-PS+ vs. CHR-PS-. Dev-Neuroscores are calculated using cortical thickness, surface area, or subcortical volume deviations separately.

**eTable 13.** Steiger Z-tests comparing strength of case-control effect sizes between Psychosis Neuroscore and Psychosis Dev-Neuroscores in HC vs. CHR-PS+ vs. CHR-PS-.

|  | **HC vs. CHR-PS+** |  |  |  |  | **HC vs. CHR-PS-** |  |  |  |  | **CHR-PS- vs. CHR-PS+** |  |  |  |  |
| **Score Comparisons** | ***d1*** | ***d2*** | ***z*** | ***p*** | ***p<sub>FDR</sub>*** | ***d1*** | ***d2*** | ***z*** | ***p*** | ***p<sub>FDR</sub>*** | ***d1*** | ***d2*** | ***z*** | ***p*** | ***p<sub>FDR</sub>*** |
|---|---|---|---|---|---|---|---|---|---|---|---|---|---|---|---|
| Psychosis Neuroscore vs. Psychosis Dev-Neuroscore<sub>*PCNtoolkit*</sub> | 0.37 | 0.22 | 1.59 | 0.06 | 0.10 | **0.29** | **0.15** | **2.58** | **<2.2e-16** | **0.01** | 0.08 | 0.07 | 0.09 | 0.47 | 0.52 |
| Psychosis Neuroscore vs. Psychosis Dev-Neuroscore<sub>*BrainChart*</sub> | 0.23 | 0.22 | 0.04 | 0.48 | 0.53 | 0.15 | 0.15 | -0.12 | 0.45 | 0.52 | 0.08 | 0.07 | 0.11 | 0.46 | 0.52 |
| Psychosis Neuroscore vs. Psychosis Dev-Neuroscore<sub>*CentileBrain*</sub> | 0.12 | 0.22 | -1.13 | 0.13 | 0.20 | **0.05** | **0.15** | **-2.00** | **0.02** | **0.04** | 0.07 | 0.07 | 0.04 | 0.48 | 0.53 |

Values in bold indicate statistical significance at e *p<sub>FDR</sub>* ≤ 0.05. The corresponding test statistics, 95% confidence intervals (CI), and *p* values are bolded. d1 = Psychosis Dev-Neuroscores; d2 = Psychosis Neuroscore.

**eTable 14.** Correlations between Psychosis Neuroscore, Psychosis Dev-Neuroscores, and negative and positive symptoms.

| **Score** | **Symptoms** | ***r*** | ***t*** | ***p*** | ***p<sub>FDR</sub>*** |
|---|---|---|---|---|---|
| Psychosis Neuroscore | negative symptoms | 0.05 | 1.93 | 0.05 | 0.09 |
| Psychosis Neuroscore | positive symptoms | 0.02 | 0.70 | 0.49 | 0.53 |
| Psychosis Dev-Neuroscore<sub>*PCNtoolkit*</sub> | negative symptoms | 0.06 | 2.15 | 0.03 | 0.06 |
| Psychosis Dev-Neuroscore<sub>*PCNtoolkit*</sub> | positive symptoms | 0.03 | 1.14 | 0.26 | 0.33 |
| Psychosis Dev-Neuroscore<sub>*BrainChart*</sub> | negative symptoms | 0.02 | 0.58 | 0.56 | 0.59 |
| Psychosis Dev-Neuroscore<sub>*BrainChart*</sub> | positive symptoms | 0.00 | -0.04 | 0.97 | 0.97 |
| Psychosis Dev-Neuroscore<sub>*CentileBrain*</sub> | negative symptoms | 0.00 | -0.14 | 0.89 | 0.91 |
| Psychosis Dev-Neuroscore<sub>*CentileBrain*</sub> | positive symptoms | 0.02 | 0.79 | 0.43 | 0.50 |

**eTable 15.** Steiger Z-tests comparing strength of case-control effect sizes between Neuroscores and Dev-Neuroscores of psychosis and other psychiatric disorders in HC vs. CHR.

|  | **HC vs. CHR** |  |  |  |  |
| **Score Comparisons** | ***d1*** | ***d2*** | ***z*** | ***p*** | ***p<sub>FDR</sub>*** |
|---|---|---|---|---|---|
| Psychosis Neuroscore vs. Major Depressive Disorder Neuroscore | 0.16 | 0.07 | 1.82 | 0.03 | 0.06 |
| Psychosis Dev-Neuroscore<sub>*PCNtoolkit*</sub> vs. Major Depressive Disorder Dev-Neuroscore<sub>*PCNtoolkit*</sub> | **0.30** | **0.10** | **4.05** | **2.6e-05** | **1.0e-04** |
| Psychosis Dev-Neuroscore<sub>*CentileBrain*</sub> vs. Major Depressive Disorder Dev-Neuroscore<sub>*CentileBrain*</sub> | 0.06 | 0.04 | 0.34 | 0.37 | 0.44 |
| Psychosis Dev-Neuroscore<sub>*BrainChart*</sub> vs. Major Depressive Dev-Neuroscore<sub>*BrainChart*</sub> | 0.15 | 0.08 | 1.48 | 0.07 | 0.12 |
| Psychosis Neuroscore vs. Bipolar Disorder Neuroscore | 0.16 | 0.12 | 0.90 | 0.18 | 0.26 |
| Psychosis Dev-Neuroscore<sub>*PCNtoolkit*</sub> vs. Bipolar Disorder Dev-Neuroscore<sub>*PCNtoolkit*</sub> | 0.30 | 0.23 | 1.47 | 0.07 | 0.12 |
| Psychosis Dev-Neuroscore<sub>*CentileBrain*</sub> vs. Bipolar Disorder Dev-Neuroscore<sub>*CentileBrain*</sub> | 0.06 | 0.01 | 0.96 | 0.17 | 0.25 |
| Psychosis Dev-Neuroscore<sub>*BrainChart*</sub> vs. Bipolar Disorder Dev-Neuroscore<sub>*BrainChart*</sub> | 0.15 | 0.11 | 0.78 | 0.22 | 0.30 |

Values in bold indicate statistical significance at *p<sub>FDR</sub>* ≤ 0.05. The corresponding test statistics, 95% confidence intervals (CI), and *p* values are bolded. d1 = Psychosis Neuroscore or Psychosis Dev-Neuroscores; d2 = Neuroscores or Dev-Neuroscores of other psychiatric disorders.

**eTable 16.** Major Depressive Disorder and Bipolar Disorder Neuroscores and Dev-Neuroscores group comparisons of HC vs. CHR.

| **Score** | **Overall F-statistics** |  |  | **HC vs. CHR** |  |  |  |
|  | **F** | ***p*** | ***p<sub>FDR</sub>*** | **Cohen's *d*** | **95% CI** | ***p*** | ***p<sub>FDR</sub>*** |
|---|---|---|---|---|---|---|---|
| Major Depressive Disorder Neuroscore | 4.5 | 0.03 | 0.06 | 0.07 | 0.01, 0.14 | 0.03 | 0.06 |
| Major Depressive Disorder Dev-Neuroscore<sub>*PCNtoolkit*</sub> | **8.1** | **4.4e-03** | **9.9e-03** | **0.10** | **0.03, 0.17** | **4.4e-03** | **9.9e-03** |
| Major Depressive Disorder Dev-Neuroscore<sub>*BrainChart*</sub> | **5.3** | **0.02** | **0.04** | **0.08** | **0.01, 0.15** | **0.02** | **0.04** |
| Major Depressive Disorder Dev-Neuroscore<sub>*CentileBrain*</sub> | 1.3 | 0.26 | 0.33 | 0.04 | -0.03, 0.11 | 0.26 | 0.33 |
| Bipolar Disorder Neuroscore | **11.8** | **6.0e-04** | **1.7e-03** | **0.12** | **0.05, 0.19** | **6.0e-04** | **1.7e-03** |
| Bipolar Disorder Dev-Neuroscore<sub>*PCNtoolkit*</sub> | **42.4** | **8.5e-11** | **1.1e-09** | **0.23** | **0.16, 0.29** | **8.5e-11** | **1.1e-09** |
| Bipolar Disorder Dev-Neuroscore<sub>*BrainChart*</sub> | **10.8** | **1.0e-03** | **2.7e-03** | **0.11** | **0.05, 0.18** | **1.0e-03** | **2.7e-03** |
| Bipolar Disorder Dev-Neuroscore<sub>*CentileBrain*</sub> | 0.1 | 0.80 | 0.82 | 0.01 | -0.06, 0.08 | 0.80 | 0.82 |

Values in bold indicate statistical significance at *p<sub>FDR</sub>* ≤ 0.05. The corresponding test statistics, 95% confidence intervals (CI), and *p* values are bolded.

**eTable 17.** Major Depressive Disorder and Bipolar Disorder Neuroscores and Dev-Neuroscores group comparisons of HC vs. CHR-PS- vs. CHR-PS+.

| **Score** | **Overall F-statistics** |  |  | **HC vs. CHR-PS+** |  |  |  | **HC vs. CHR-PS-** |  |  |  | **CHR-PS- vs. CHR-PS+** |  |  |  |
|  | **F** | ***p*** | ***p<sub>FDR</sub>*** | **Cohen's *d*** | **95% CI** | ***p*** | ***p<sub>FDR</sub>*** | **Cohen's *d*** | **95% CI** | ***p*** | ***p<sub>FDR</sub>*** | **Cohen's *d*** | **95% CI** | ***p*** | ***p<sub>FDR</sub>*** |
|---|---|---|---|---|---|---|---|---|---|---|---|---|---|---|---|
| Major Depressive Disorder Neuroscore | **3.8** | **0.02** | **0.05** | **0.16** | **0.04, 0.29** | **0.01** | **0.02** | 0.07 | -0.01, 0.14 | 0.07 | 0.12 | 0.09 | -0.03, 0.22 | 0.13 | 0.20 |
| Major Depressive Disorder Dev-Neuroscore<sub>*PCNtoolkit*</sub> | **7.3** | **6.8e-04** | **1.9e-03** | **0.23** | **0.11, 0.36** | **2.9e-04** | **8.8e-04** | **0.09** | **0.01, 0.16** | **0.02** | **0.04** | **0.15** | **0.02, 0.27** | **0.02** | **0.04** |
| Major Depressive Disorder Dev-Neuroscore<sub>*BrainChart*</sub> | **4.1** | **0.02** | **0.03** | **0.17** | **0.04, 0.29** | **9.4e-03** | **0.02** | 0.07 | 0, 0.15 | 0.05 | 0.08 | 0.09 | -0.03, 0.22 | 0.14 | 0.21 |
| Major Depressive Disorder Dev-Neuroscore<sub>*CentileBrain*</sub> | 0.7 | 0.50 | 0.53 | 0.04 | -0.08, 0.17 | 0.50 | 0.53 | 0.04 | -0.03, 0.12 | 0.26 | 0.33 | 0.00 | -0.12, 0.12 | 0.99 | 0.99 |
| Bipolar Disorder Neuroscore | **7.3** | **6.7e-04** | **1.8e-03** | **0.21** | **0.08, 0.33** | **1.1e-03** | **2.8e-03** | **0.11** | **0.04, 0.18** | **3.6e-03** | **8.3e-03** | 0.10 | -0.02, 0.22 | 0.11 | 0.17 |
| Bipolar Disorder Dev-Neuroscore<sub>*PCNtoolkit*</sub> | **23.0** | **1.2e-10** | **1.5e-09** | **0.34** | **0.21, 0.46** | **1.2e-07** | **8.2e-07** | **0.21** | **0.14, 0.29** | **1.5e-08** | **1.3e-07** | 0.13 | 0, 0.25 | 0.04 | 0.08 |
| Bipolar Disorder Dev-Neuroscore<sub>*BrainChart*</sub> | **7.1** | **8.3e-04** | **2.2e-03** | **0.21** | **0.08, 0.33** | **1.3e-03** | **3.2e-03** | **0.11** | **0.03, 0.18** | **4.0e-03** | **9.0e-03** | 0.10 | -0.03, 0.22 | 0.12 | 0.19 |
| Bipolar Disorder Dev-Neuroscore<sub>*CentileBrain*</sub> | 0.6 | 0.55 | 0.59 | 0.07 | -0.06, 0.19 | 0.28 | 0.36 | 0.01 | -0.07, 0.08 | 0.87 | 0.88 | 0.06 | -0.06, 0.19 | 0.32 | 0.40 |

Values in bold indicate statistical significance at *p<sub>FDR</sub>* ≤ 0.05. The corresponding test statistics, 95% confidence intervals (CI), and *p* values are bolded.

**eTable 18.**
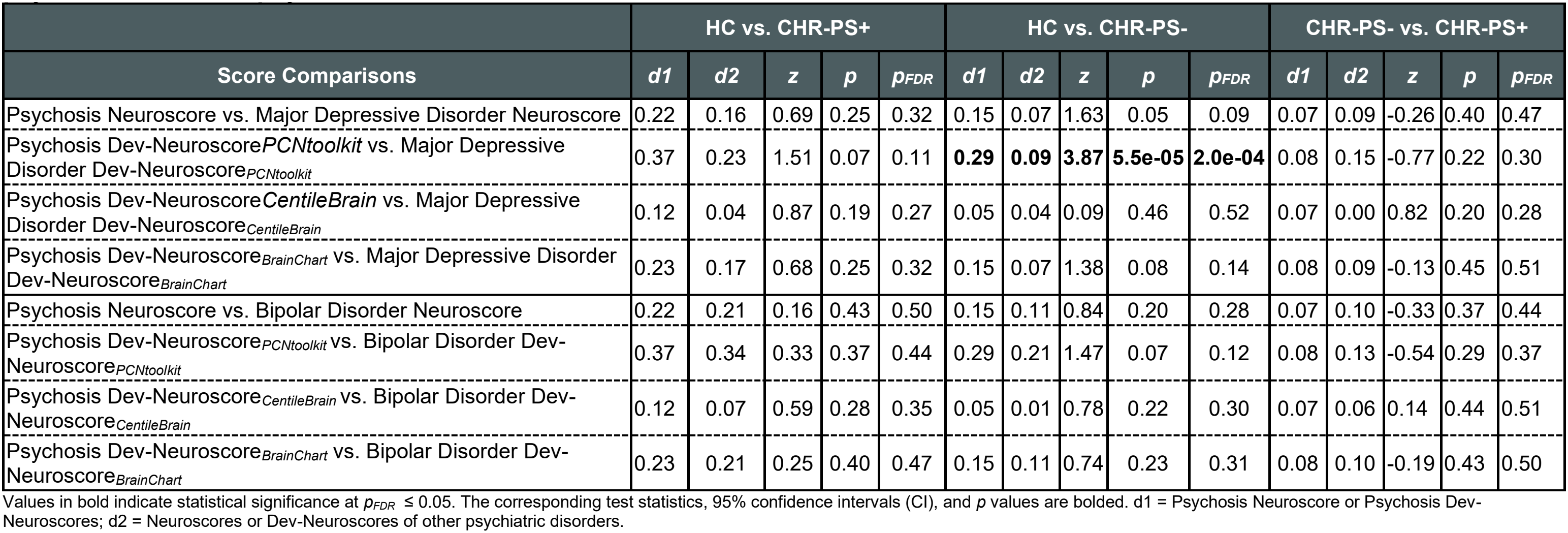
Steiger Z-tests comparing strength of case-control effect sizes between Neuroscores and Dev-Neuroscores of psychosis and other psychiatric disorders in HC vs. CHR-PS+ vs. CHR-PS-.

|  | **HC vs. CHR-PS+** |  |  |  |  | **HC vs. CHR-PS-** |  |  |  |  | **CHR-PS- vs. CHR-PS+** |  |  |  |  |
| **Score Comparisons** | ***d1*** | ***d2*** | ***z*** | ***p*** | ***p<sub>FDR</sub>*** | ***d1*** | ***d2*** | ***z*** | ***p*** | ***p<sub>FDR</sub>*** | ***d1*** | ***d2*** | ***z*** | ***p*** | ***p<sub>FDR</sub>*** |
|---|---|---|---|---|---|---|---|---|---|---|---|---|---|---|---|
| Psychosis Neuroscore vs. Major Depressive Disorder Neuroscore | 0.22 | 0.16 | 0.69 | 0.25 | 0.32 | 0.15 | 0.07 | 1.63 | 0.05 | 0.09 | 0.07 | 0.09 | -0.26 | 0.40 | 0.47 |
| Psychosis Dev-Neuroscore*PCNtoolkit* vs. Major Depressive Disorder Dev-Neuroscore<sub>*PCNtoolkit*</sub> | 0.37 | 0.23 | 1.51 | 0.07 | 0.11 | **0.29** | **0.09** | **3.87** | **5.5e-05** | **2.0e-04** | 0.08 | 0.15 | -0.77 | 0.22 | 0.30 |
| Psychosis Dev-Neuroscore*CentileBrain* vs. Major Depressive Disorder Dev-Neuroscore<sub>*CentileBrain*</sub> | 0.12 | 0.04 | 0.87 | 0.19 | 0.27 | 0.05 | 0.04 | 0.09 | 0.46 | 0.52 | 0.07 | 0.00 | 0.82 | 0.20 | 0.28 |
| Psychosis Dev-Neuroscore<sub>*BrainChart*</sub> vs. Major Depressive Disorder Dev-Neuroscore<sub>*BrainChart*</sub> | 0.23 | 0.17 | 0.68 | 0.25 | 0.32 | 0.15 | 0.07 | 1.38 | 0.08 | 0.14 | 0.08 | 0.09 | -0.13 | 0.45 | 0.51 |
| Psychosis Neuroscore vs. Bipolar Disorder Neuroscore | 0.22 | 0.21 | 0.16 | 0.43 | 0.50 | 0.15 | 0.11 | 0.84 | 0.20 | 0.28 | 0.07 | 0.10 | -0.33 | 0.37 | 0.44 |
| Psychosis Dev-Neuroscore<sub>*PCNtoolkit*</sub> vs. Bipolar Disorder Dev-Neuroscore<sub>*PCNtoolkit*</sub> | 0.37 | 0.34 | 0.33 | 0.37 | 0.44 | 0.29 | 0.21 | 1.47 | 0.07 | 0.12 | 0.08 | 0.13 | -0.54 | 0.29 | 0.37 |
| Psychosis Dev-Neuroscore<sub>*CentileBrain*</sub> vs. Bipolar Disorder Dev-Neuroscore<sub>*CentileBrain*</sub> | 0.12 | 0.07 | 0.59 | 0.28 | 0.35 | 0.05 | 0.01 | 0.78 | 0.22 | 0.30 | 0.07 | 0.06 | 0.14 | 0.44 | 0.51 |
| Psychosis Dev-Neuroscore<sub>*BrainChart*</sub> vs. Bipolar Disorder Dev-Neuroscore<sub>*BrainChart*</sub> | 0.23 | 0.21 | 0.25 | 0.40 | 0.47 | 0.15 | 0.11 | 0.74 | 0.23 | 0.31 | 0.08 | 0.10 | -0.19 | 0.43 | 0.50 |

Values in bold indicate statistical significance at *p<sub>FDR</sub>* ≤ 0.05. The corresponding test statistics, 95% confidence intervals (CI), and *p* values are bolded. d1 = Psychosis Neuroscore or Psychosis Dev-Neuroscores; d2 = Neuroscores or Dev-Neuroscores of other psychiatric disorders.

**eTable 19.** Case-control comparison for Major Depressive Disorder Dev-Neuroscore*_PCNtoolkit_* for A) HC vs CHR and B) HC vs. CHR-PS- vs. CHR-PS+. Dev-Neuroscores are calculated using cortical thickness, surface area, or subcortical volume deviations separately.

| **A. HC vs. CHR** |  |  |  |  |  |  |  |  |  |  |  |  |  |  |  |
| **Measure** | **Overall F-statistics** |  |  | **HC vs. CHR** |  |  |  |  |  |  |  |  |  |  |  |
|  | **F** | ***p*** | ***p<sub>FDR</sub>*** | **Cohen's *d*** | **95% CI** | ***p*** | ***p<sub>FDR</sub>*** |  |  |  |  |  |  |  |  |
|---|---|---|---|---|---|---|---|---|---|---|---|---|---|---|---|
| Cortical Thickness | **20.2** | **7.4e-06** | **3.4e-05** | **0.16** | **0.09, 0.22** | **7.4e-06** | **3.4e-05** |  |  |  |  |  |  |  |  |
| Surface Area | **37.0** | **1.3e-09** | **1.3e-08** | **-0.21** | **-0.28, -0.14** | **1.3e-09** | **1.3e-08** |  |  |  |  |  |  |  |  |
| Subcortical Volume | **55.4** | **1.2e-13** | **2.2e-12** | **0.26** | **0.19, 0.33** | **1.2e-13** | **2.2e-12** |  |  |  |  |  |  |  |  |
| **B. HC vs. CHR-PS- vs. CHR-PS+** |  |  |  |  |  |  |  |  |  |  |  |  |  |  |  |
| **Measure** | **Overall F-statistics** |  |  | **HC vs. CHR-PS+** |  |  |  | **HC vs. CHR-PS-** |  |  |  | **CHR-PS- vs. CHR-PS+** |  |  |  |
|  | **F** | ***p*** | ***p<sub>FDR</sub>*** | **Cohen's *d*** | **95% CI** | ***p*** | ***p<sub>FDR</sub>*** | **Cohen's *d*** | **95% CI** | ***p*** | ***p<sub>FDR</sub>*** | **Cohen's *d*** | **95% CI** | ***p*** | ***p<sub>FDR</sub>*** |
| Cortical Thickness | **12.9** | **2.6e-06** | **1.4e-05** | **0.28** | **0.16, 0.41** | **1.1e-05** | **4.6e-05** | **0.14** | **0.07, 0.21** | **1.6e-04** | **5.3e-04** | **0.14** | **0.02, 0.26** | **0.03** | **0.05** |
| Surface Area | **16.7** | **5.9e-08** | **4.4e-07** | -0.14 | -0.26, -0.01 | 0.03 | 0.06 | **-0.22** | **-0.29, -0.14** | **8.4e-09** | **7.7e-08** | 0.08 | -0.04, 0.2 | 0.20 | 0.28 |
| Subcortical Volume | **26.9** | **2.5e-12** | **3.7e-11** | **0.25** | **0.13, 0.38** | **8.8e-05** | **3.1e-04** | **0.27** | **0.19, 0.34** | **1.3e-12** | **2.2e-11** | -0.01 | -0.14, 0.11 | 0.81 | 0.83 |

Values in bold indicate statistical significance at *p<sub>FDR</sub>* ≤ 0.05. The corresponding test statistics, 95% confidence intervals (CI), and *p* values are bolded.

**eTable 20.**
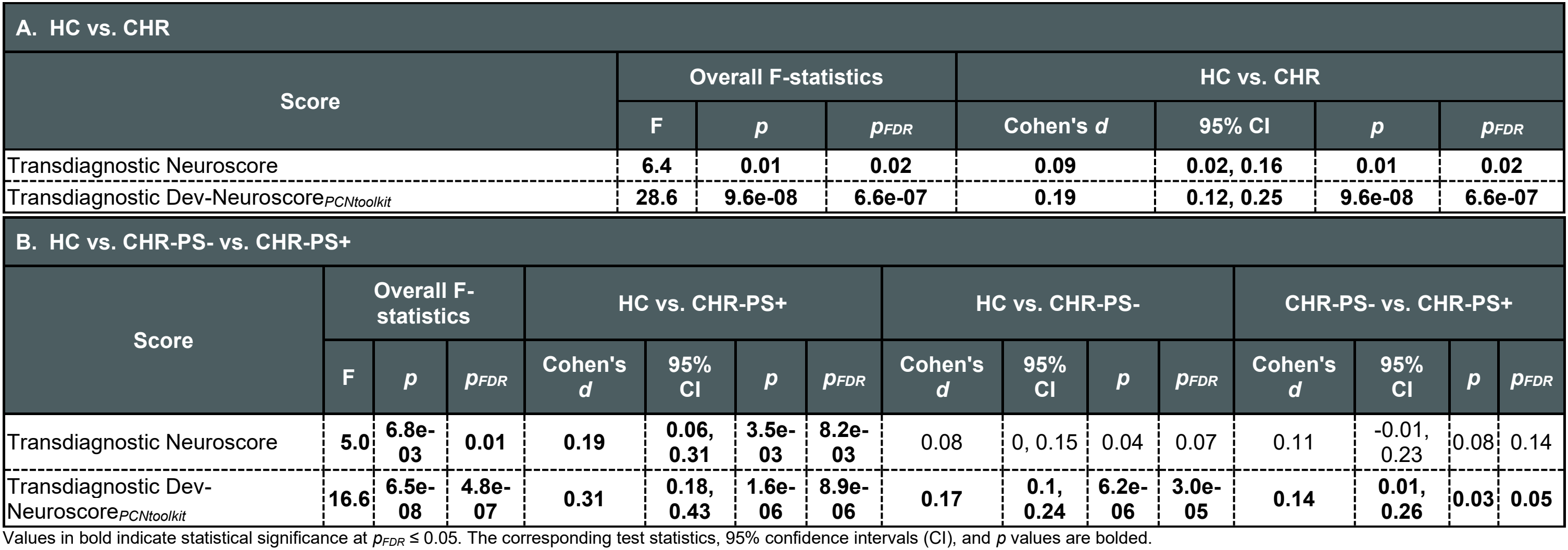
Case-control comparison for Transdiagnostic Neuroscore and Dev-Neuroscore*_PCNtoolkit_* for A) HC vs CHR and B) HC vs. CHR-PS- vs. CHR-PS+.

**eTable 21.** Case-control comparison for Psychosis Neuroscore and Psychosis Dev-Neuroscores for A) HC vs CHR and B) HC vs. CHR-PS- vs. CHR-PS, after controlling for antipsychotic medications.

| **A. HC vs. CHR** |  |  |  |  |  |  |  |  |  |  |  |  |  |  |  |
| **Score** | **Overall F-statistics** |  |  | **HC vs. CHR** |  |  |  |  |  |  |  |  |  |  |  |
|  | **F** | ***p*** | ***p<sub>FDR</sub>*** | **Cohen's *d*** | **95% CI** | ***p*** | ***p<sub>FDR</sub>*** |  |  |  |  |  |  |  |  |
|---|---|---|---|---|---|---|---|---|---|---|---|---|---|---|---|
| Psychosis Neuroscore | **20.6** | **6.0e-06** | **3.0e-05** | **0.16** | **0.09, 0.24** | **8.3e-06** | **3.0e-05** |  |  |  |  |  |  |  |  |
| Psychosis Dev-Neuroscore<sub>*PCNtoolkit*</sub> | **78.8** | **1.2e-18** | **2.6e-16** | **0.31** | **0.24, 0.38** | **2.6e-17** | **2.6e-16** |  |  |  |  |  |  |  |  |
| Psychosis Dev-Neuroscore<sub>*BrainChart*</sub> | **20.2** | **7.2e-06** | **3.4e-05** | **0.17** | **0.09, 0.24** | **6.2e-06** | **3.4e-05** |  |  |  |  |  |  |  |  |
| Psychosis Dev-Neuroscore<sub>*CentileBrain*</sub> | 1.9 | 0.17 | 0.24 | 0.04 | -0.03, 0.11 | 0.30 | 0.24 |  |  |  |  |  |  |  |  |
| **B. HC vs. CHR-PS- vs. CHR-PS+** |  |  |  |  |  |  |  |  |  |  |  |  |  |  |  |
| **Score** | **Overall F-statistics** |  |  | **HC vs. CHR-PS+** |  |  |  | **HC vs. CHR-PS-** |  |  |  | **CHR-PS- vs. CHR-PS+** |  |  |  |
|  | **F** | ***p*** | ***p<sub>FDR</sub>*** | **Cohen's *d*** | **95% CI** | ***p*** | ***p<sub>FDR</sub>*** | **Cohen's *d*** | **95% CI** | ***p*** | ***p<sub>FDR</sub>*** | **Cohen's *d*** | **95% CI** | ***p*** | ***p<sub>FDR</sub>*** |
| Psychosis Neuroscore | **9.6** | **6.9e-05** | **2.5e-04** | **0.20** | **0.05, 0.34** | **7.8e-03** | **0.02** | **0.17** | **0.09, 0.24** | **3.0e-05** | **1.2e-04** | 0.03 | -0.12, 0.18 | 0.71 | 0.73 |
| Psychosis Dev-Neuroscore<sub>*PCNtoolkit*</sub> | **37.8** | **6.7e-17** | **3.3e-15** | **0.35** | **0.21, 0.5** | **2.5e-06** | **1.4e-05** | **0.32** | **0.24, 0.4** | **1.9e-15** | **5.7e-14** | 0.03 | -0.12, 0.17 | 0.73 | 0.76 |
| Psychosis Dev-Neuroscore<sub>*BrainChart*</sub> | **10.4** | **3.1e-05** | **1.2e-04** | **0.23** | **0.08, 0.38** | **2.1e-03** | **4.9e-03** | **0.17** | **0.09, 0.25** | **1.4e-05** | **5.9e-05** | 0.05 | -0.09, 0.2 | 0.48 | 0.53 |
| Psychosis Dev-Neuroscore<sub>*CentileBrain*</sub> | 1.3 | 0.26 | 0.33 | 0.10 | -0.05, 0.24 | 0.19 | 0.27 | 0.04 | -0.04, 0.12 | 0.33 | 0.40 | 0.06 | -0.09, 0.21 | 0.43 | 0.50 |

Values in bold indicate statistical significance at *p<sub>FDR</sub>* ≤ 0.05. The corresponding test statistics, 95% confidence intervals (CI), and *p* values are bolded.

**eTable 22.** Jackknife resampling analysis for Psychosis Dev-Neuroscore*_PCNtoolkit_* and Major Depressive Disorder Dev-Neuroscore*_PCNtoolkit_*. A) HC vs CHR and B) HC vs. CHR-PS- vs. CHR-PS+.

| **A. HC vs. CHR** |  |  |  |  |  |
| **Score** | **Measure** | **ANOVA** | **HC vs. CHR** |  |  |
|  |  | **%*q* > 0.05** | **%*q* > 0.05** |  |  |
|---|---|---|---|---|---|
| Psychosis Dev-Neuroscore<sub>*PCNtoolkit*</sub> | Overall | 0.00 | 0.00 |  |  |
| Psychosis Dev-Neuroscore<sub>*PCNtoolkit*</sub> | Cortical Thickness | 0.00 | 0.00 |  |  |
| Major Depressive Disorder Dev-Neuroscore<sub>*PCNtoolkit*</sub> | Overall | 1.92 | 1.92 |  |  |
| Major Depressive Disorder Dev-Neuroscore<sub>*PCNtoolkit*</sub> | Cortical Thickness | 0.00 | 0.00 |  |  |
| **B. HC vs. CHR-PS- vs. CHR-PS+** |  |  |  |  |  |
| **Score** | **Measure** | **ANOVA** | **HC vs. CHR-PS+** | **HC vs. CHR-PS-** | **CHR-PS- vs. CHR-PS+** |
|  |  | **%*q* > 0.05** | **%*q* > 0.05** | **%*q* > 0.05** | **%*q* > 0.05** |
| Psychosis Dev-Neuroscore<sub>*PCNtoolkit*</sub> | Overall | 0.00 | 0.00 | 0.00 | 100.00 |
| Psychosis Dev-Neuroscore<sub>*PCNtoolkit*</sub> | Cortical Thickness | 0.00 | 0.00 | 0.00 | 9.62 |
| Major Depressive Disorder Dev-Neuroscore<sub>*PCNtoolkit*</sub> | Overall | 0.00 | 0.00 | 13.46 | 3.85 |
| Major Depressive Disorder Dev-Neuroscore<sub>*PCNtoolkit*</sub> | Cortical Thickness | 0.00 | 0.00 | 0.00 | 7.69 |

Jacknife analyses involved repeating group comparison tests for Dev-Neuroscores while iteratively removing one site at a time within each repetition. Correction for multiple comparisons was conducted across all repetitions (*q* < 0.05). The proportion of tests where the group difference *q* value > 0.05 are indicated (i.e. 0% indicates all tests showed a significant group difference at *q* ≤ 0.05). ANOVA refers to overall group difference (HC vs. CHR or HC vs. CHR-PS+ vs. CHR-PS-).

**eTable 23.** Case-control comparison for Psychosis Neuroscore and Psychosis Dev-Neuroscores for A) HC vs CHR and B) HC vs. CHR-PS- vs. CHR-PS+. ENIGMA Schizophrenia weights in the score calculations were adjusted for inter-regional covariance based on the healthy controls.

| **A. HC vs. CHR** |  |  |  |  |  |  |  |  |  |  |  |  |  |  |  |
| **Score** | **Overall F-statistics** |  |  | **HC vs. CHR** |  |  |  |  |  |  |  |  |  |  |  |
|  | **F** | ***p*** | ***p<sub>FDR</sub>*** | **Cohen's *d*** | **95% CI** | ***p*** | ***p<sub>FDR</sub>*** |  |  |  |  |  |  |  |  |
|---|---|---|---|---|---|---|---|---|---|---|---|---|---|---|---|
| Psychosis Neuroscore | **20.5** | **6.2e-06** | **3.0e-05** | **0.16** | **0.09, 0.23** | **6.2e-06** | **3.0e-05** |  |  |  |  |  |  |  |  |
| Psychosis Dev-Neuroscore<sub>*PCNtoolkit*</sub> | **70.7** | **6.0e-17** | **3.3e-15** | **0.29** | **0.22, 0.36** | **6.0e-17** | **3.3e-15** |  |  |  |  |  |  |  |  |
| Psychosis Dev-Neuroscore<sub>*BrainChart*</sub> | **14.9** | **1.2e-04** | **4.0e-04** | **0.13** | **0.07, 0.2** | **1.2e-04** | **4.0e-04** |  |  |  |  |  |  |  |  |
| Psychosis Dev-Neuroscore<sub>*CentileBrain*</sub> | **4.8** | **0.03** | **0.05** | **0.08** | **0.01, 0.14** | **0.03** | **0.05** |  |  |  |  |  |  |  |  |
| **B. HC vs. CHR-PS- vs. CHR-PS+** |  |  |  |  |  |  |  |  |  |  |  |  |  |  |  |
| **Score** | **Overall F-statistics** |  |  | **HC vs. CHR-PS+** |  |  |  | **HC vs. CHR-PS-** |  |  |  | **CHR-PS- vs. CHR-PS+** |  |  |  |
|  | **F** | ***p*** | ***p<sub>FDR</sub>*** | **Cohen's *d*** | **95% CI** | ***p*** | ***p<sub>FDR</sub>*** | **Cohen's *d*** | **95% CI** | ***p*** | ***p<sub>FDR</sub>*** | **Cohen's *d*** | **95% CI** | ***p*** | ***p<sub>FDR</sub>*** |
| Psychosis Neuroscore | **10.4** | **3.3e-05** | **1.3e-04** | **0.22** | **0.09, 0.34** | **6.9e-04** | **1.9e-03** | **0.15** | **0.07, 0.22** | **8.3e-05** | **2.9e-04** | 0.07 | -0.05, 0.19 | 0.27 | 0.34 |
| Psychosis Dev-Neuroscore<sub>*PCNtoolkit*</sub> | **34.6** | **1.3e-15** | **4.2e-14** | **0.36** | **0.23, 0.49** | **2.0e-08** | **1.6e-07** | **0.28** | **0.21, 0.36** | **4.3e-14** | **8.7e-13** | 0.08 | -0.05, 0.2 | 0.23 | 0.30 |
| Psychosis Dev-Neuroscore<sub>*BrainChart*</sub> | **8.9** | **1.4e-04** | **4.5e-04** | **0.22** | **0.09, 0.34** | **6.3e-04** | **1.8e-03** | **0.13** | **0.05, 0.2** | **6.1e-04** | **1.7e-03** | 0.09 | -0.03, 0.21 | 0.15 | 0.22 |
| Psychosis Dev-Neuroscore<sub>*CentileBrain*</sub> | 3.5 | 0.03 | 0.06 | **0.15** | **0.03, 0.28** | **0.02** | **0.04** | 0.07 | 0, 0.14 | 0.06 | 0.11 | 0.08 | -0.04, 0.21 | 0.19 | 0.27 |

Values in bold indicate statistical significance at *p<sub>FDR</sub>* ≤ 0.05. The corresponding test statistics, 95% confidence intervals (CI), and *p* values are bolded.

**eTable 24.** Group comparisons of Psychosis Neuroscore and Psychosis Dev-Neuroscores. Regions selected for each iteration based on a p-value threshold of effect sizes.

| **A. HC vs. CHR** |  |  |  |  |  |  |  |  |  |  |  |  |  |  |  |  |  |
| **Score** | ***p*-value threshold** | **N regions retained** | **Overall F-statistics** |  |  | **HC vs. CHR** |  |  |  |  |  |  |  |  |  |  |  |
|  |  |  | **F** | ***p*** | ***p<sub>FDR</sub>*** | **Cohen's *d*** | **95% CI** | ***p*** | ***p<sub>FDR</sub>*** |  |  |  |  |  |  |  |  |
|---|---|---|---|---|---|---|---|---|---|---|---|---|---|---|---|---|---|
| Psychosis Neuroscore | none | 152 | **22.2** | **2.6e-06** | **1.4e-05** | **0.16** | **0.1, 0.23** | **2.6e-06** | **1.4e-05** |  |  |  |  |  |  |  |  |
|  | 75th percentile | 114 | **19.8** | **9.0e-06** | **4.1e-05** | **0.15** | **0.09, 0.22** | **9.0e-06** | **4.1e-05** |  |  |  |  |  |  |  |  |
|  | 50th percentile | 76 | **14.2** | **1.7e-04** | **5.4e-04** | **0.13** | **0.06, 0.2** | **1.7e-04** | **5.4e-04** |  |  |  |  |  |  |  |  |
|  | 25th percentile | 38 | **10.6** | **1.1e-03** | **2.9e-03** | **0.11** | **0.05, 0.18** | **1.1e-03** | **2.9e-03** |  |  |  |  |  |  |  |  |
| Psychosis Dev-Neuroscore<sub>*PCNtoolkit*</sub> | none | 152 | **73.8** | **1.2e-17** | **9.2e-16** | **0.30** | **0.23, 0.37** | **1.2e-17** | **9.2e-16** |  |  |  |  |  |  |  |  |
|  | 75th percentile | 114 | **67.0** | **3.8e-16** | **1.3e-14** | **0.28** | **0.22, 0.35** | **3.8e-16** | **1.3e-14** |  |  |  |  |  |  |  |  |
|  | 50th percentile | 76 | **50.2** | **1.7e-12** | **2.5e-11** | **0.25** | **0.18, 0.31** | **1.7e-12** | **2.5e-11** |  |  |  |  |  |  |  |  |
|  | 25th percentile | 38 | **38.2** | **7.2e-10** | **7.8e-09** | **0.21** | **0.15, 0.28** | **7.2e-10** | **7.8e-09** |  |  |  |  |  |  |  |  |
| **B. HC vs. CHR-PS- vs. CHR-PS+** |  |  |  |  |  |  |  |  |  |  |  |  |  |  |  |  |  |
| **Score** | ***p*-value threshold** | **N regions retained** | **Overall F-statistics** |  |  | **HC vs. CHR-PS+** |  |  |  | **HC vs. CHR-PS-** |  |  |  | **CHR-PS- vs. CHR-PS+** |  |  |  |
|  |  |  | **F** | ***p*** | ***p<sub>FDR</sub>*** | **Cohen's *d*** | **95% CI** | ***p*** | ***p<sub>FDR</sub>*** | **Cohen's *d*** | **95% CI** | ***p*** | ***p<sub>FDR</sub>*** | **Cohen's *d*** | **95% CI** | ***p*** | ***p<sub>FDR</sub>*** |
| Psychosis Neuroscore | none | 152 | **11.1** | **1.5e-05** | **6.3e-05** | **0.22** | **0.1, 0.35** | **4.6e-04** | **1.3e-03** | **0.15** | **0.08, 0.23** | **4.3e-05** | **1.6e-04** | 0.07 | -0.05, 0.19 | 0.26 | 0.33 |
|  | 75th percentile | 114 | **10.2** | **3.7e-05** | **1.4e-04** | **0.22** | **0.1, 0.35** | **5.4e-04** | **1.5e-03** | **0.14** | **0.07, 0.22** | **1.2e-04** | **4.1e-04** | 0.08 | -0.05, 0.2 | 0.22 | 0.30 |
|  | 50th percentile | 76 | **8.2** | **2.9e-04** | **8.9e-04** | **0.21** | **0.09, 0.34** | **9.7e-04** | **2.6e-03** | **0.12** | **0.05, 0.19** | **1.2e-03** | **3.0e-03** | 0.09 | -0.03, 0.21 | 0.15 | 0.23 |
|  | 25th percentile | 38 | **6.7** | **1.2e-03** | **3.1e-03** | **0.20** | **0.07, 0.32** | **2.0e-03** | **4.7e-03** | **0.11** | **0.03, 0.18** | **4.7e-03** | **0.01** | 0.09 | -0.03, 0.22 | 0.14 | 0.21 |
| Psychosis Dev-Neuroscore<sub>*PCNtoolkit*</sub> | none | 152 | **36.3** | **2.7e-16** | **1.1e-14** | **0.37** | **0.24, 0.49** | **8.9e-09** | **7.9e-08** | **0.29** | **0.22, 0.36** | **1.1e-14** | **2.5e-13** | 0.08 | -0.05, 0.2 | 0.21 | 0.29 |
|  | 75th percentile | 114 | **33.4** | **4.5e-15** | **1.2e-13** | **0.36** | **0.24, 0.49** | **1.3e-08** | **1.1e-07** | **0.27** | **0.2, 0.35** | **2.6e-13** | **4.4e-12** | 0.09 | -0.03, 0.21 | 0.15 | 0.23 |
|  | 50th percentile | 76 | **26.4** | **4.1e-12** | **5.9e-11** | **0.35** | **0.22, 0.48** | **5.0e-08** | **3.9e-07** | **0.23** | **0.16, 0.31** | **4.2e-10** | **4.9e-09** | 0.12 | -0.01, 0.24 | 0.07 | 0.11 |
|  | 25th percentile | 38 | **21.3** | **6.6e-10** | **7.5e-09** | **0.33** | **0.2, 0.45** | **3.7e-07** | **2.4e-06** | **0.20** | **0.13, 0.28** | **4.9e-08** | **3.9e-07** | 0.12 | 0, 0.25 | 0.05 | 0.09 |

Regions selected for each iteration based on a p-value threshold of effect sizes. N regions retained indicates the number of regional values used to calculate the Neuroscore. Values in bold indicate statistical significance at *p*_FDR_ ≤ 0.05. The corresponding test statistics, 95% confidence intervals (CI), and *p* values are bolded.

**eTable 25.** Case-control comparison for Psychosis Dev-Neuroscore BrainChart for A) HC vs CHR and B) HC vs. CHR-PS- vs. CHR-PS+, where site was specified as a random effect.

| **A. HC vs. CHR** |  |  |  |  |  |  |  |  |  |  |  |  |  |  |  |  |
| **Score** | **Measure** | **Overall F-statistics** |  |  | **HC vs. CHR** |  |  |  |  |  |  |  |  |  |  |  |
|  |  | **F** | ***p*** | ***p<sub>FDR</sub>*** | **Cohen's *d*** | **95% CI** | ***p*** | ***p<sub>FDR</sub>*** |  |  |  |  |  |  |  |  |
|---|---|---|---|---|---|---|---|---|---|---|---|---|---|---|---|---|
| Psychosis Dev-Neuroscore<sub>*BrainChart*</sub> | All | **31.2** | **2.45e-08** | **2.0e-07** | **0.19** | **0.13, 0.26** | **2.45e-08** | **2.0e-07** |  |  |  |  |  |  |  |  |
| Psychosis Dev-Neuroscore<sub>*BrainChart*</sub> | Cortical Thickness | **14.1** | **1.80e-04** | **5.7e-04** | **0.13** | **0.06, 0.2** | **1.80e-04** | **5.7e-04** |  |  |  |  |  |  |  |  |
| Psychosis Dev-Neuroscore<sub>*BrainChart*</sub> | Surface Area | **23.7** | **1.15e-06** | **7.0e-06** | **0.17** | **0.1, 0.24** | **1.15e-06** | **7.0e-06** |  |  |  |  |  |  |  |  |
| Psychosis Dev-Neuroscore<sub>*BrainChart*</sub> | Subcortical Volume | **19.6** | **9.60e-06** | **4.2e-05** | **0.15** | **0.09, 0.22** | **9.60e-06** | **4.2e-05** |  |  |  |  |  |  |  |  |
| **B. HC vs. CHR-PS- vs. CHR-PS+** |  |  |  |  |  |  |  |  |  |  |  |  |  |  |  |  |
| **Score** | **Measure** | **Overall F-statistics** |  |  | **HC vs. CHR-PS+** |  |  |  | **HC vs. CHR-PS-** |  |  |  | **CHR-PS- vs. CHR-PS+** |  |  |  |
|  |  | **F** | ***p*** | ***p<sub>FDR</sub>*** | **Cohen's *d*** | **95% CI** | ***p*** | ***p<sub>FDR</sub>*** | **Cohen's *d*** | **95% CI** | ***p*** | ***p<sub>FDR</sub>*** | **Cohen's *d*** | **95% CI** | ***p*** | ***p<sub>FDR</sub>*** |
| Psychosis Dev-Neuroscore<sub>*BrainChart*</sub> | All | **15.8** | **1.6e-07** | **1.0e-06** | **0.28** | **0.16, 0.41** | **1.0e-05** | **4.5e-05** | **0.18** | **0.11, 0.25** | **1.4e-06** | **8.3e-06** | 0.09 | -0.03, 0.22 | 0.14 | 0.21 |
| Psychosis Dev-Neuroscore<sub>*BrainChart*</sub> | Cortical Thickness | **9.0** | **1.3e-04** | **4.2e-04** | **0.24** | **0.12, 0.37** | **1.5e-04** | **4.9e-04** | **0.12** | **0.04, 0.19** | **1.7e-03** | **4.0e-03** | 0.12 | 0, 0.25 | 0.06 | 0.10 |
| Psychosis Dev-Neuroscore<sub>*BrainChart*</sub> | Surface Area | **9.9** | **5.1e-05** | **1.9e-04** | 0.12 | 0, 0.25 | 0.06 | 0.10 | **0.17** | **0.09, 0.24** | **9.3e-06** | **4.1e-05** | -0.05 | -0.18, 0.07 | 0.39 | 0.46 |
| Psychosis Dev-Neuroscore<sub>*BrainChart*</sub> | Subcortical Volume | **8.3** | **2.5e-04** | **7.8e-04** | 0.12 | 0, 0.25 | 0.05 | 0.09 | **0.15** | **0.08, 0.22** | **5.4e-05** | **2.0e-04** | -0.04 | -0.16, 0.09 | 0.56 | 0.59 |

Values in bold indicate statistical significance at *p<sub>FDR</sub>* ≤ 0.05. The corresponding test statistics, 95% confidence intervals (CI), and *p* values are bolded.

**eTable 26.**
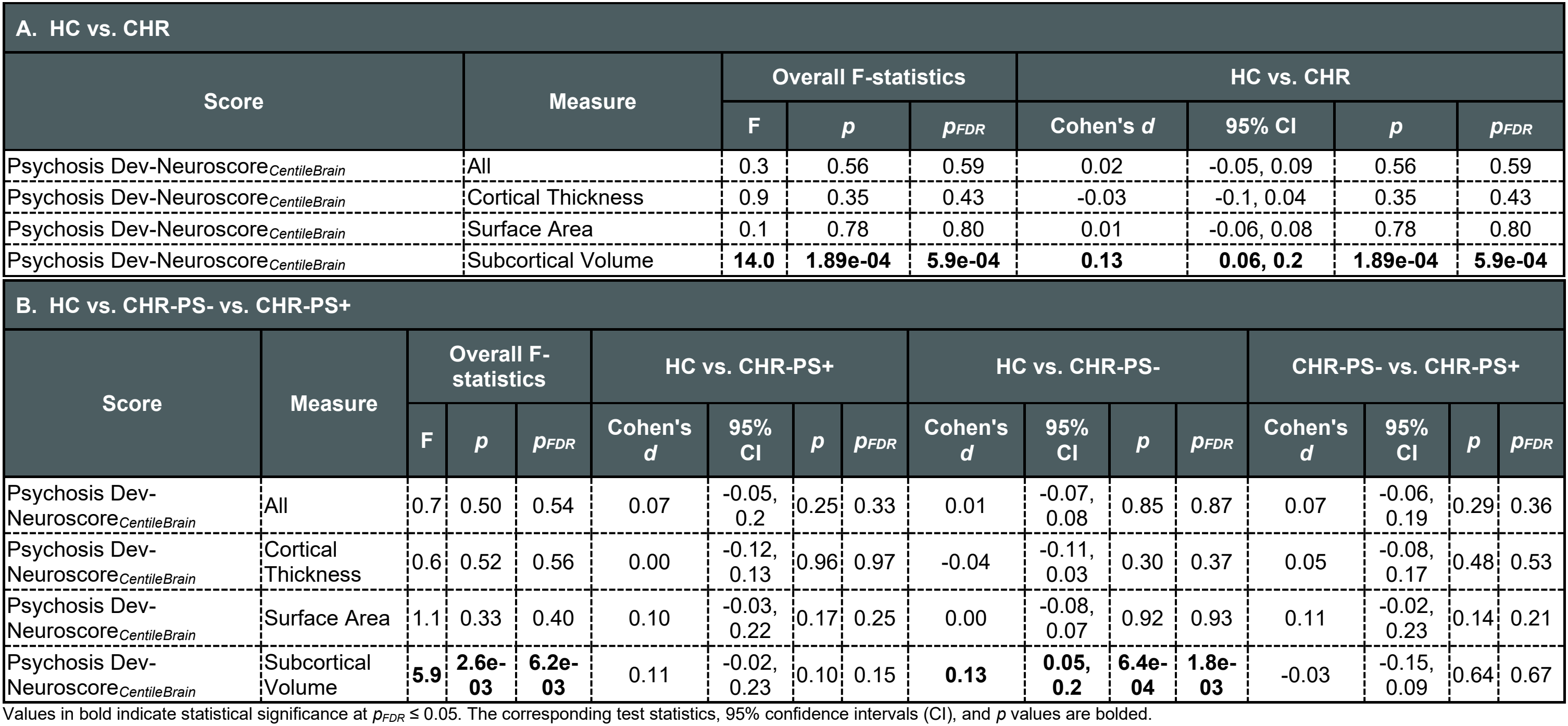
Case-control comparison for Psychosis Dev-Neuroscore CentileBrain for A) HC vs CHR and B) HC vs. CHR-PS- vs. CHR-PS+, where site was specified as a random effect.

**eFigure 1.**
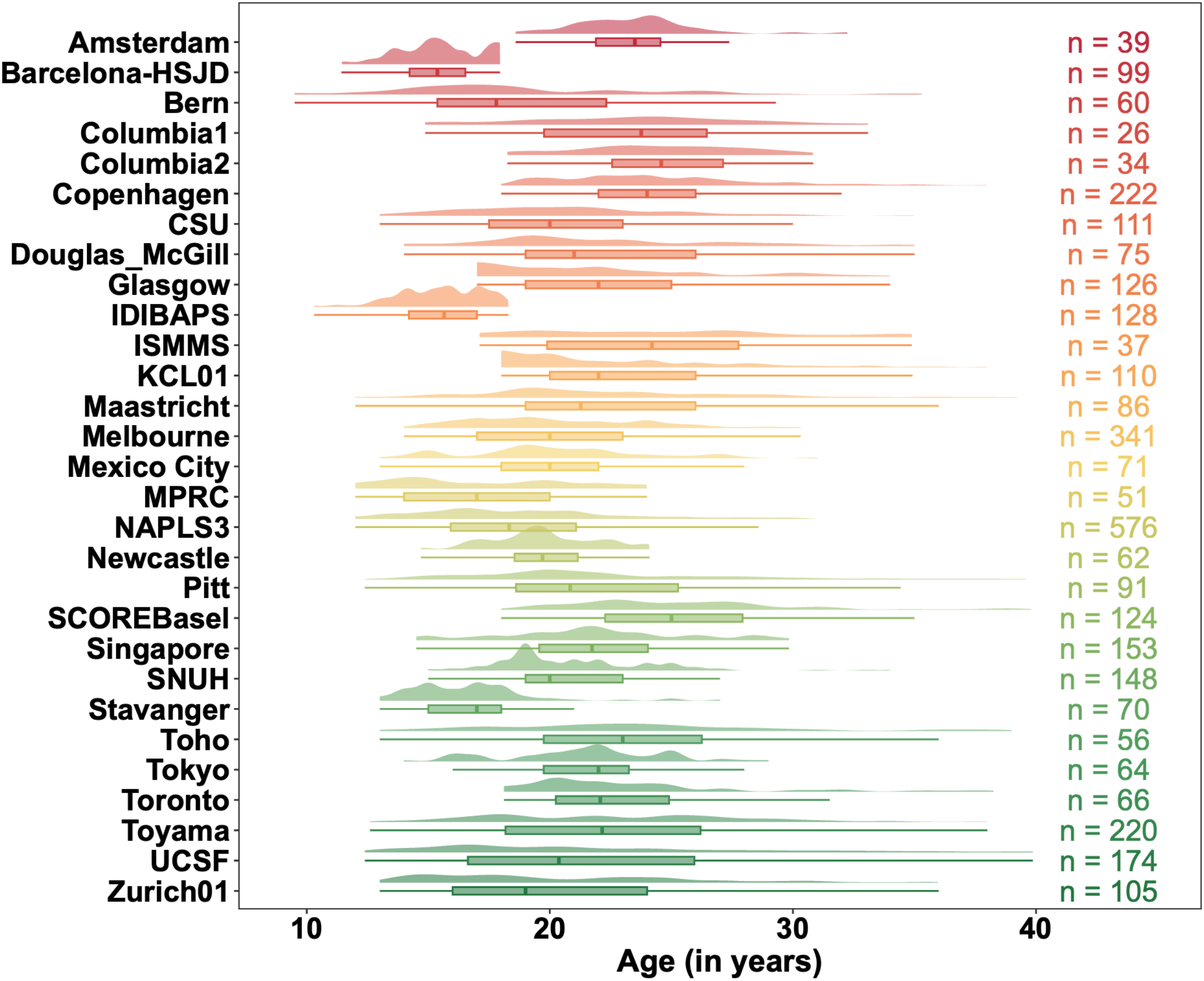
Age distribution for 29 sites included in the final analyses.

**eFigure 2.**
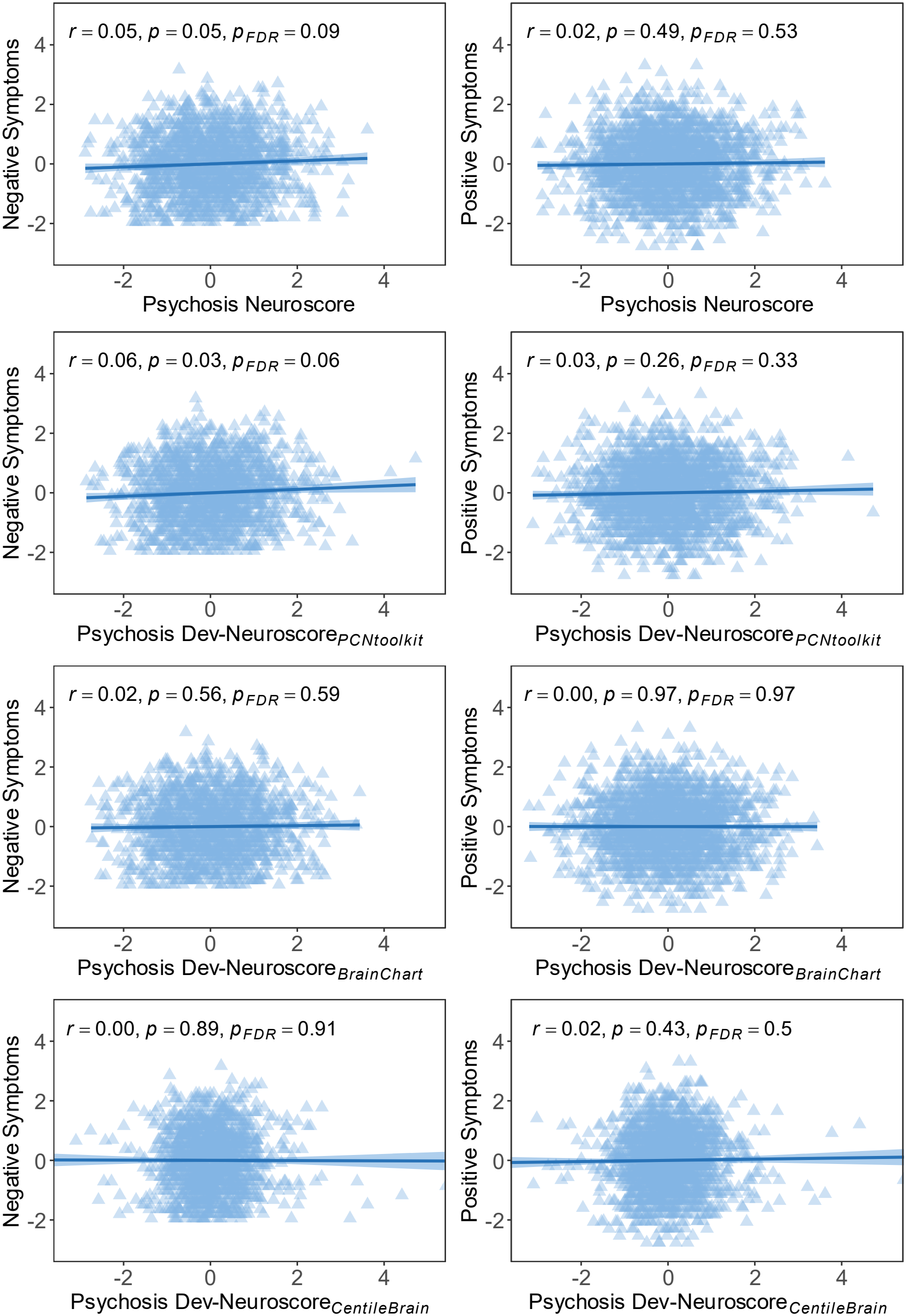
Scatter plots for correlations between Psychosis Neuroscore, Psychosis Dev-Neuroscores, and negative and positive symptoms.

**eFigure 3.**
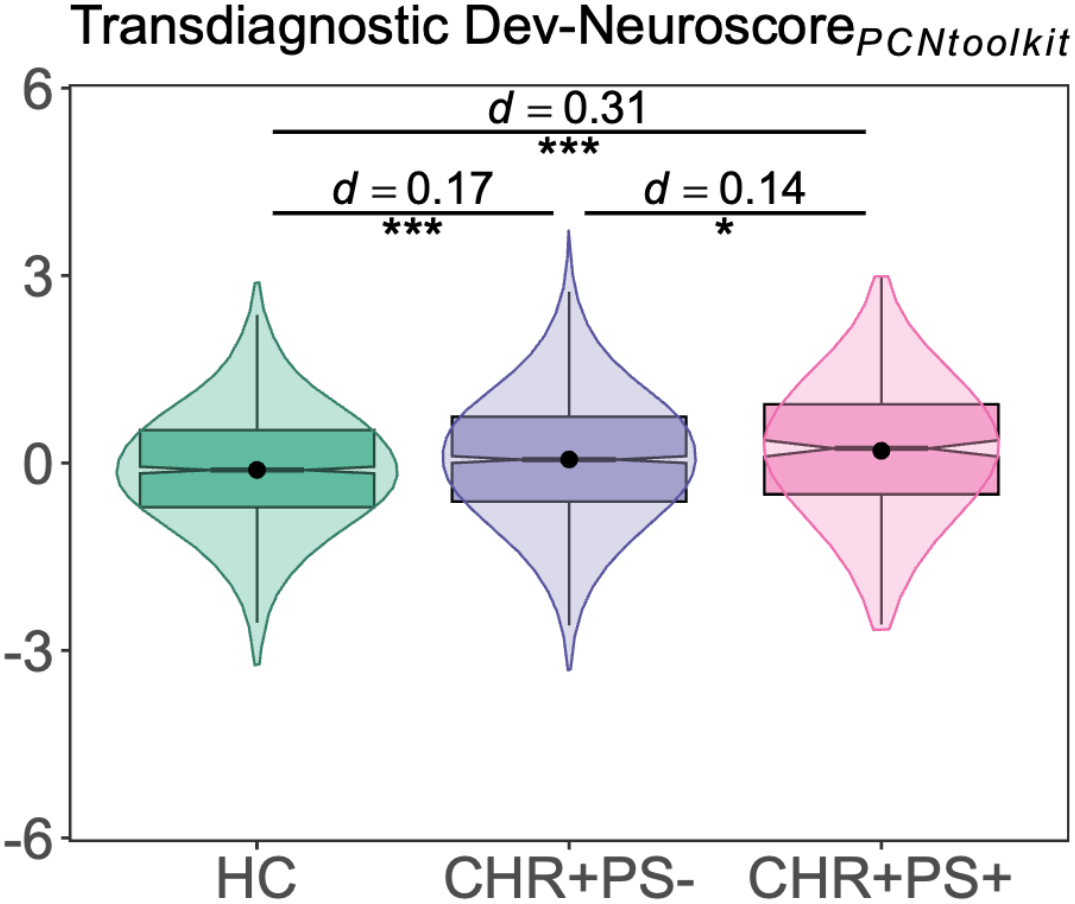
Group differences in Transdiagnostic Dev-Neuroscore_*PCNtoolkit*_ between individuals at Clinical High Risk who transition to a psychotic disorder (CHR-PS+), Clinical High Risk individuals who do not transition to a psychotic disorder (CHR-PS-) and healthy controls (HC). Transdiagnostic Dev-Neuroscores were built using the PCNtoolkit normative modeling platform. Asterisks indicate significant differences between groups. *=*p_FDR_*≤0.05; **=*p_FDR_*<0.01, ***=*p_FDR_*<0.001.

**eFigure 4.**
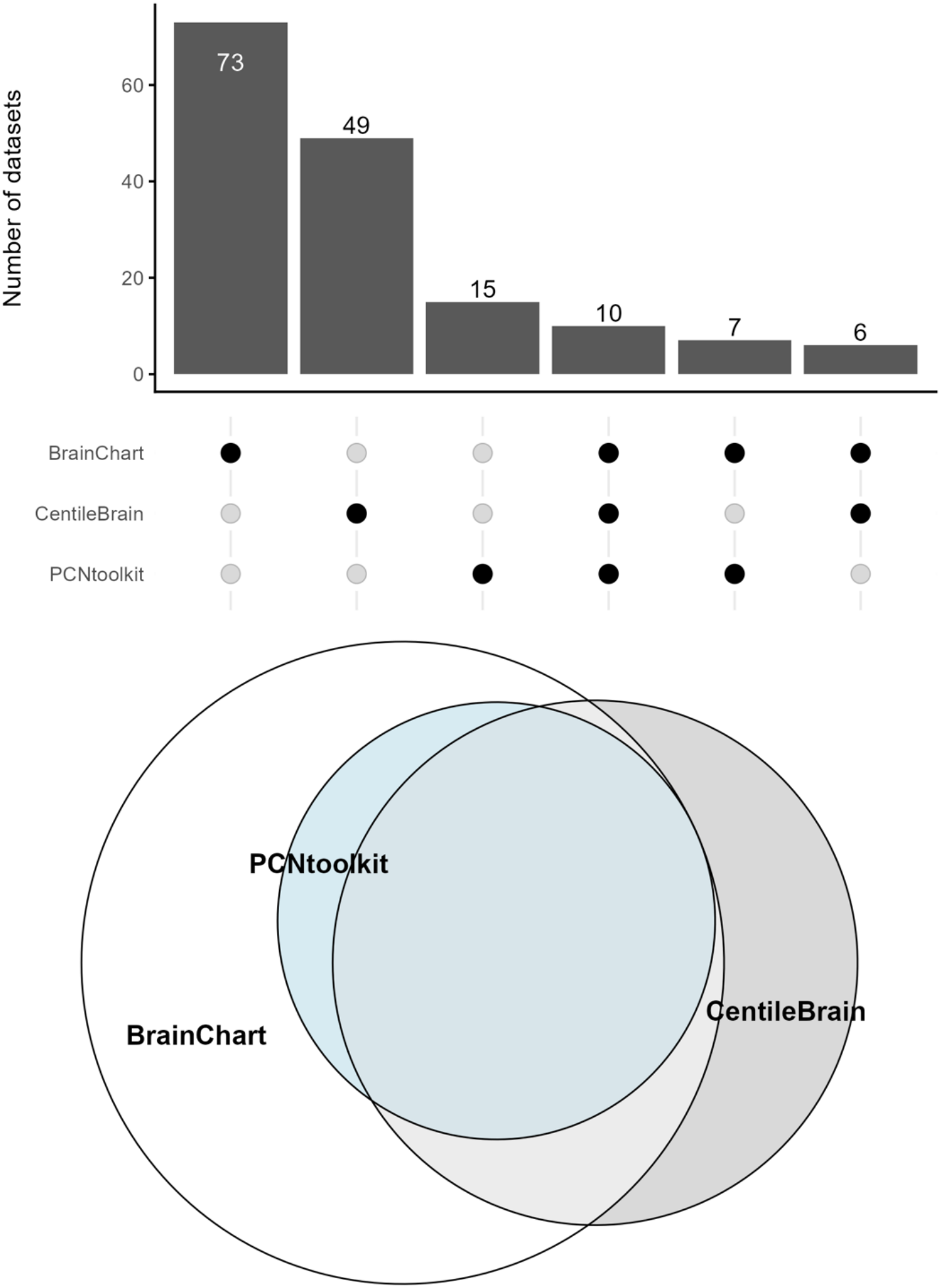
A) Number of datasets that are shared between the three normative modeling platforms. B) Venn diagram of estimated sample overlap between the PCNtoolkit, BrainChart, and CentileBrain normative modeling platforms. A. UpSet plot showing the estimated number of datasets shared across the three normative modeling platforms. Each intersection is indicated by the bottom plot (black circles), and the number of datasets shared in each intersection is indicated in the top bar plot. B. Venn Diagram of estimated sample overlap across the three normative modeling platforms. Size of overlap region reflects the estimated size of overlap (number of individuals) shared between platforms.

## Notes

### Competing Interest Statement

The authors have declared no competing interest.

